# Spatial Proteomics Data Analysis in Python: A Practical Guide to the SPACEc Pipeline

**DOI:** 10.64898/2026.12.05.771612

**Authors:** Tim N. Kempchen, Gemma van der Voort, Michael Hölzel, Garry P. Nolan, Yuqi Tan

**Author notes:** Corresponding Authors: Yuqi Tan; Tim Kempchen. These authors contributed equally (Tim N. Kempchen, Gemma van der Voort).

## Abstract

Spatial proteomics techniques characterize the protein expression of individual cells in detail while preserving the context of their tissue environment. Analyzing spatial proteomics data requires specialized computational tools and considerable technical expertise. Here, we present a comprehensive protocol for using SPACEc, a user-friendly Python package for the end-to-end analysis of spatial proteomics data. Using two publicly available datasets, we guide the user through data preparation, quality control, cell type annotation and spatial analysis. This chapter demonstrates updated features for cell type annotation introduced in SPACEc version 2.0.0 and contains executable code snippets to process raw images into figures and data suitable for publication.

## 1. Introduction

Spatial proteomics characterizes the tissue environment while preserving its spatial context through the lens of protein expression. Methods for spatial proteomics measure protein expression using different approaches, ranging from imaging-based methods, such as co-detection by indexing (CODEX) and cyclic immunofluorescence (CyCIF), to mass-spectrometry-based methods [1–6].

From the development of the technology in 2014 [1, 2], the spatial proteomics field has continued to improve in both spatial and cell-level resolution [7]. Since their inception, spatial proteomics technologies have enabled the discovery of biological insights in various applications. Research leveraging spatial proteomics techniques has uncovered potential biomarkers in the tumor-microenvironment across multiple cancer types, including breast cancer [8] and melanoma [9], as well as in metabolic, autoimmune, and cardiovascular disease [10–12]. Beyond biomarker discovery, spatial omics data has inspired the development of novel computational methods. These include the inference of temporal dynamics from spatial snapshots [13] and the development of machine learning models to predict multiplexed immunohistochemistry (mIHC) signal from hematoxylin and eosin (H&E) images [14–16].

As the data generated from spatial proteomics platforms becomes more complex, substantial computational processing is needed to translate the many layers of a spatial proteomics image into meaningful biological insights.

While there existed some computational tools for omics analysis in general [17, 18] and others that addressed specific parts of the spatial proteomics workflow [19–21], the integration of specific preprocessing and analytical functions needed for image-based spatial proteomics in a single Python package remained limited. Therefore, we previously developed SPACEc, an open-source Python package that provides end-to-end analysis for spatial proteomics data [22]. SPACEc is designed to be accessible to users with limited programming experience and provides well-documented, standardized methods that make analysis easy to follow and reproducible. The package includes analytical steps for spatial proteomics, such as preprocessing, normalization, and cell-type annotation with options for interactive quality control and manual corrections. In addition, SPACEc implements several downstream spatial analysis modules, such as Cellular Neighborhood (CN) and Patch Proximity analysis (PPA). Applications of these methods have revealed biologically and clinically relevant features of tissue organization across multiplexed imaging studies [23–25].

This chapter elaborates on the SPACEc workflow by way of comprehensive tutorials for two CODEX datasets. The first example uses a tonsil tissue microarray (TMA) dataset, published with the original SPACEc release [22], and the second example a healthy human intestine dataset consisting of 64 tissue sections from eight donors [26].

In addition, we introduce new features of SPACEc, which further extend image format compatibility to different spatial proteomics technologies and cell type annotation functionality. The new cell type annotation function includes morphological information, a per-cluster walk-through with suggested cluster identities and single-cell snapshot quality control. It additionally includes an updated, light-weight version of SpaTial cELl LeARning (STELLAR)-based cell type annotation [27].

After hardware, software and data requirements are detailed in Section 2, Section 3 guides the user on how the SPACEc package can be used from data preprocessing, through quality control and cell phenotyping to spatial analysis. Section 4 further describes the steps in Section 3 in the form of notes, and can be referenced in case the user desires additional information.

More specifically, Section 3.1 details package installation and related set-up, after which Sections 3.2 to 3.5 of the chapter explore data preparation and annotation steps using the smaller tonsil TMA dataset. Sections 3.2 to 3.4 guide the user through tissue-level segmentation, cell segmentation, artifact removal, data normalization and marker quality inspection. Section 3.5 showcases a step-by-step example of cell type annotation using the data preprocessed in the previous steps. The second part of the chapter, Sections 3.6–3.8, uses the healthy human intestine dataset to illustrate cell type annotation transfer and spatial analysis. The user is guided through exploring a pre-annotated dataset in Section 3.6, optionally transferring annotations using STELLAR in Section 3.7, and finally conducting spatial analysis in Section 3.8. This final Section includes CN analysis, tissue hierarchy analysis, cell-cell proximity calculations and niche analysis. Sections in this second phase can be conducted independently from the previous phase, but do require package installation as outlined in Sections 3.1.1 to 3.1.3. Each section contains both an explanation of and a rationale for the steps, as well as executable code snippets that can be run directly in a Python script or Jupyter notebook.

In short, this chapter illustrates the major functionalities of the SPACEc package using two example datasets. Beyond the data shown here, the package can be applied to other types of tissues, organisms and imaging modalities. Downstream functionalities such as spatial analysis can be used in a modular fashion for the analysis of any spatial omics technology, including spatial transcriptomics.

## 2. Materials

### 2.1 Hardware

SPACEc is supported on macOS and Linux. However, to make use of all features, including Graphics Processing Unit (GPU) accelerated clustering via rapids-singlecell and cell type label transfer via STELLAR, a Linux-based system is required. The computational resources required scale with the data a user intends to analyze. For GPU heavy operations, we recommend at least 20–40 GB of Video Random Access Memory (VRAM) and an NVIDIA GPU. However, most datasets will also run on standard consumer grade hardware (e.g. an Apple silicon MacBook).

The presented analysis was tested on an Apple MacBook Pro (Apple M3 Pro 12-core ARM chip, 36 GB unified memory, macOS 27) and a Lenovo ThinkPad P14s Gen5 running Linux (Ubuntu 24.04.4 LTS) with the following specifications: NVIDIA RTX 500 Ada Generation Laptop GPU (4 GB VRAM), 64 GB Random Access Memory (RAM) and an Intel Core Ultra 7 165H Central Processing Unit (CPU).

Windows users are recommended to run the workflow via Windows Subsystem for Linux (WSL).

### 2.2 Software

The shown analysis was executed with SPACEc version 2.0.0. Additional dependencies are listed in the Table 1. For optimal reproducibility, confirm the correct dependency versions are installed. Using a different version might change numeric results slightly.

**Table 1.** Software versions in the conda environment.

| **Software** | **Version** | **Role** |
|---|---|---|
| **Analysis framework** |  |  |
| SPACEc | 2.0.0 | Spatial analysis workflow |
| **Runtime and platform** |  |  |
| Python | 3.12.13 (conda-forge) | Runtime |
| Operating system | macOS 27.0 (build 26A428), arm64 | Host system |
| Hardware | Apple M3 Pro | PyTorch MPS available; CUDA not available |
| **Data handling** |  |  |
| NumPy | 1.26.4 | Numerical arrays |
| pandas | 2.3.3 | Tabular data |
| SciPy | 1.17.1 | Scientific computing |
| anndata | 0.12.6 | Annotated single-cell data structure |
| h5py | 3.16.0 | HDF5 storage (.h5ad) |
| **Segmentation and imaging** |  |  |
| Cellpose | 4.2.1.1 | Cell segmentation |
| Segment Anything | 1.0 | Cellpose-SAM dependency |
| PyTorch | 2.5.1 | Deep learning backend |
| torchvision | 0.20.1 | Deep learning backend |
| scikit-image | 0.26.0 | Image processing, region properties |
| OpenCV (headless) | 4.11.0.86 | Image processing |
| tifffile | 2026.3.3 | TIFF input and output |
| imagecodecs | 2026.1.14 | Image compression codecs |
| **Clustering and statistics** |  |  |
| Scanpy | 1.11.5 | Neighbor graphs, clustering, UMAP |
| leidenalg | 0.12.0 | Leiden clustering |
| igraph | 1.0.0 | Graph backend for clustering |
| pyFlowSOM | 0.1.16 | FlowSOM clustering |
| UMAP | 0.5.12 | UMAP embedding |
| PyNNDescent | 0.6.0 | Approximate nearest neighbors |
| Numba | 0.66.0 | Compiled numerical routines |
| scikit-learn | 1.9.0 | k-means neighborhoods, classifiers |
| statsmodels | 0.14.6 | Tukey HSD post hoc tests |
| TensorLy | 0.9.0 | Non-negative Tucker decomposition |
| NetworkX | 3.3 | Neighborhood graph analysis |
| **Graph-based cell annotation** |  |  |
| STELLAR (stellar-gnn) | 0.2.0 (commit ad66f87) | Cell type annotation |
| PyTorch Geometric | 2.8.0.post1 | Graph neural network framework |
| PyTorch Cluster | 1.6.3 | PyTorch Geometric extension |
| PyTorch Scatter | 2.1.2 | PyTorch Geometric extension |
| PyTorch Sparse | 0.6.18 | PyTorch Geometric extension |
| PyTorch Spline Conv | 1.2.2 | PyTorch Geometric extension |
| **Spatial analysis and visualization** |  |  |
| GeoPandas | 1.1.4 | Spatial geometry tables |
| Shapely | 2.1.2 | Geometric operations |
| concave-hull | 0.1.2 | Concave hulls for patch analysis |
| TissUUmaps | 3.2.1.14 | Interactive tissue viewing |
| pyvips | 3.1.1 (libvips 8.18.4) | Image backend for TissUUmaps |
| **Software** | **Version** | **Role** |
| OpenSlide Python | 1.4.6 (OpenSlide 4.0.1) | Image backend for TissUUmaps |
| PyGraphviz | 2.0.1 | Graph layouts |
| Matplotlib | 3.9.0 | Plotting |
| seaborn | 0.13.2 | Statistical plotting |
| **Interactive environment** |  |  |
| JupyterLab | 4.6.3 | Notebook environment |
| IPython | 8.24.0 | Interactive kernel |
| ipykernel | 7.3.0 | Interactive kernel |
| ipywidgets | 8.1.8 | Notebook widgets |
| anywidget | 0.11.0 | Interactive clustering GUI |

### 2.3 Data

To demonstrate the SPACEc workflow, this chapter uses two different datasets. The first part of the tutorial uses two tonsil TMA cores (two sections, about 51,000 cells, 58-antibody panel) to demonstrate the steps necessary to prepare a dataset for spatial analysis. In the second part, a preprocessed healthy intestine dataset (eight donors, 64 sections, 2.6 million cells stained with a 57-antibody panel) published by Hickey et al. [26] is used to demonstrate SPACEc’s spatial analysis capabilities.

This dataset split allows users to execute and reproduce the chapter’s workflow on consumer hardware. Both datasets are available on Dryad [28, 29].

## 3. Methods

### 3.1 Package installation

An executable version of the following methods section can be found in the as Electronic Supplementary Material ESM_1. Installation and setup can be done fully in the terminal, as described below, or in an integrated development environment (IDE).

#### 3.1.1 Create and activate a virtual environment

1. Install SPACEc in a dedicated virtual environment, to isolate its dependencies from other Python projects. Create a virtual environment with either venv or conda. Choose based on your personal choice or institutional guidelines (see Note 1).

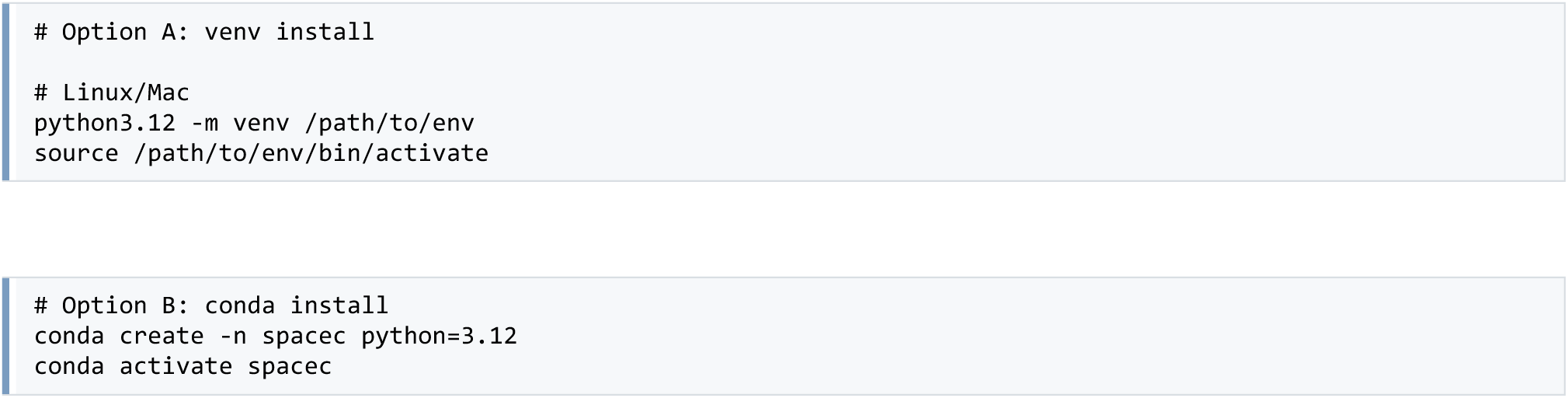

#### 3.1.2 Install SPACEc

2. Install SPACEc via pip. This installs the most basic configuration of SPACEc. For advanced features, such as GPU acceleration, it might be necessary to install further dependencies that are not be included in the default version. See the SPACEc documentation for detailed instructions via [22] (see Note 2).

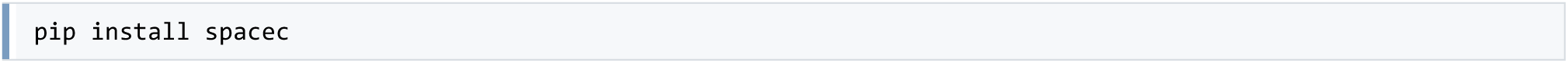

#### 3.1.3 Optional features

3. Check the installed NVIDIA Driver/GPU setup, if an NVIDIA GPU is present.

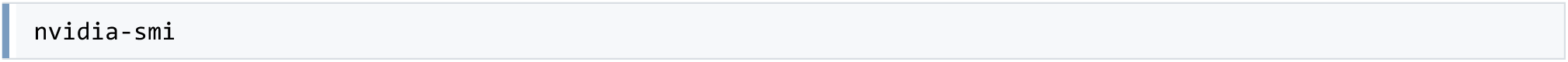

4. Install rapids-singlecell on a supported Linux machine. Especially for larger datasets, GPU acceleration can boost clustering speeds and user experience (see Note 3).

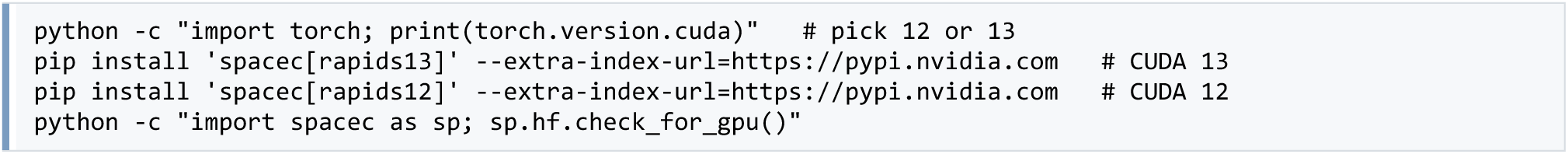

5. Install STELLAR for automated cell annotation. STELLAR runs on CPUs (Mac included) or an NVIDIA GPU.

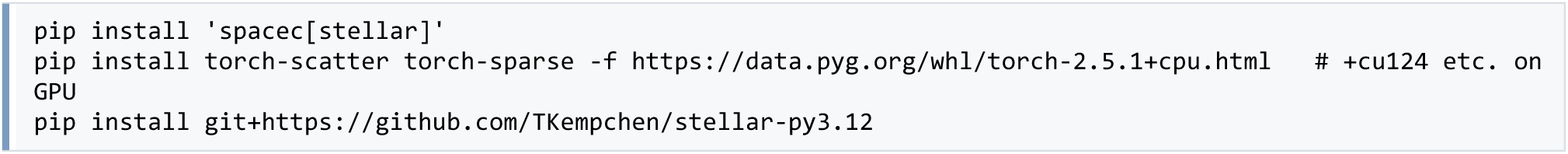

#### 3.1.4 Prepare to run SPACEc in a Jupyter notebook

6. Ensure that the virtual environment created above is available as a Jupyter kernel. Activate your venv or conda environment in the terminal and run:

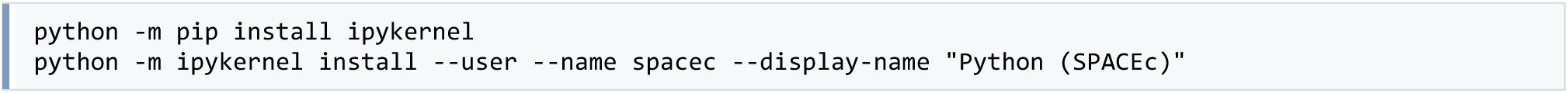

7. Launch a .ipynb in Jupyter notebook or in the IDE of your choice and copy the code below into it. Alternatively, follow the .ipynb version of this tutorial provided as Electronic Supplementary Material ESM_1. In the notebook, select the “Python (SPACEc)” kernel using the kernel selector in the upper-right corner (see Note 4).

8. Load SPACEc alongside standard scientific Python libraries for data handling, visualization, and downstream analysis (see Note 5).

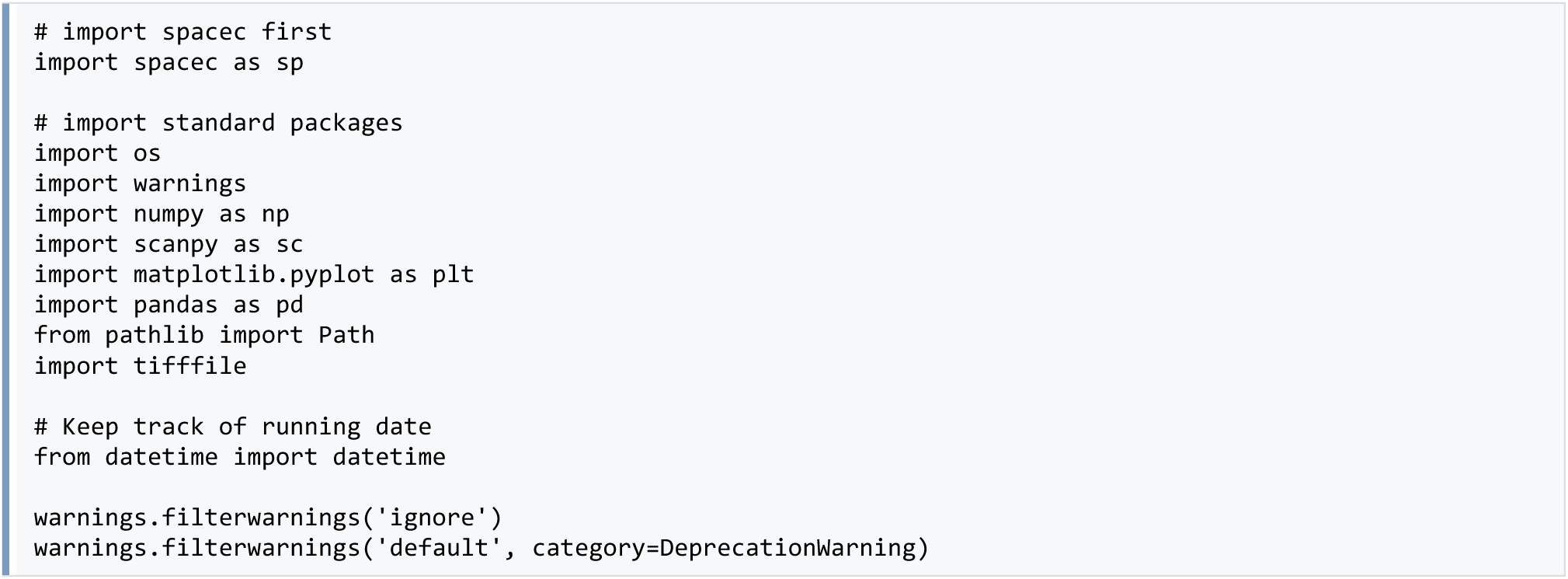

9. Print the version of SPACEc to track your session for reproducibility.

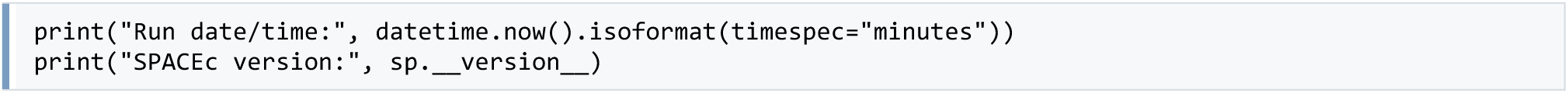

10. Set a global style. The 2.0.0 version of SPACEc supports a global style feature that applies shared settings such as linewidth, font size, etc. to all plots. sp.pl.SPACEcStyle provides four presets (see Note 6). For this chapter, set the style to presentation.

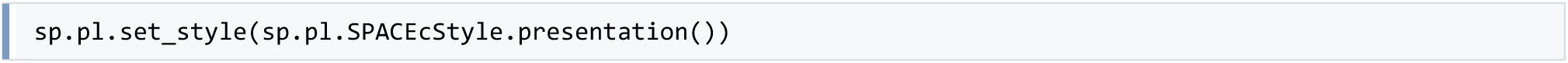

11. Define file paths. Establish a consistent directory structure to keep raw data, intermediate outputs, and scripts organized.

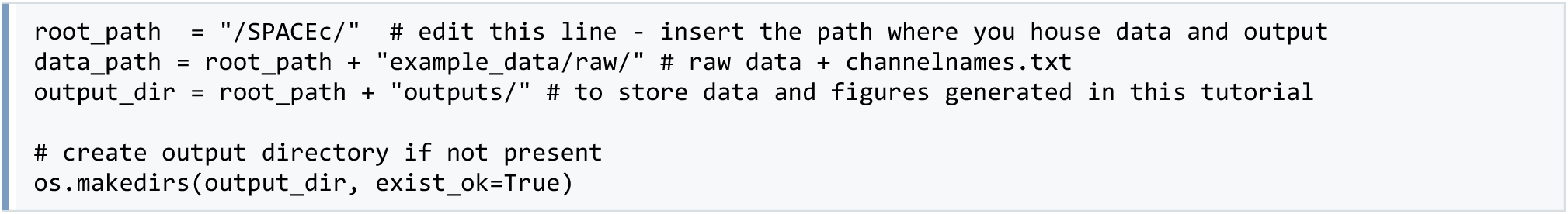

12. Set the number of cores, a seed for reproducibility and the pixel length in µm. Defining these variables once at the beginning of the analysis ensures later reproducibility and consistency as well as easy adjustment if necessary.

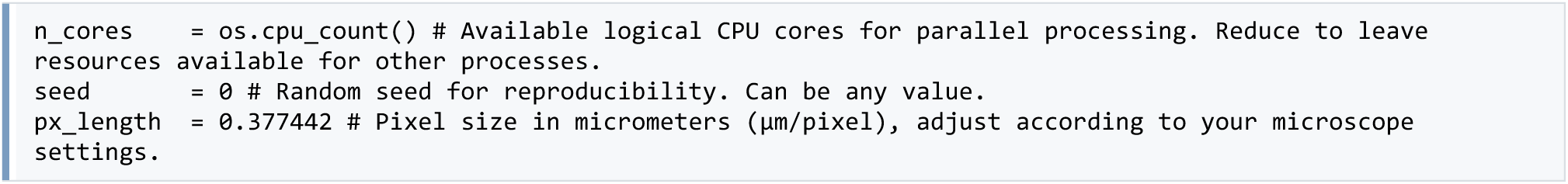

13. If a GPU is available, check if it is seen and usable by SPACEc (see Note 7).

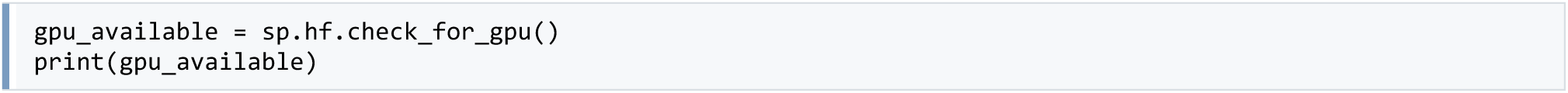

### 3.2 Optional: Data preparation and tissue image extraction for TMAs or images with separate tissue fragments

This step only applies to images that contain multiple tissue segments that should be analyzed separately. Examples include TMA slides that need to be split into individual tissue cores before analysis, or images consisting of several tissue fragments (see Notes 8 and 9). The resulting cropped images serve as entry point to the analysis pipeline outlined in Figure 1A.

**Figure 1.**
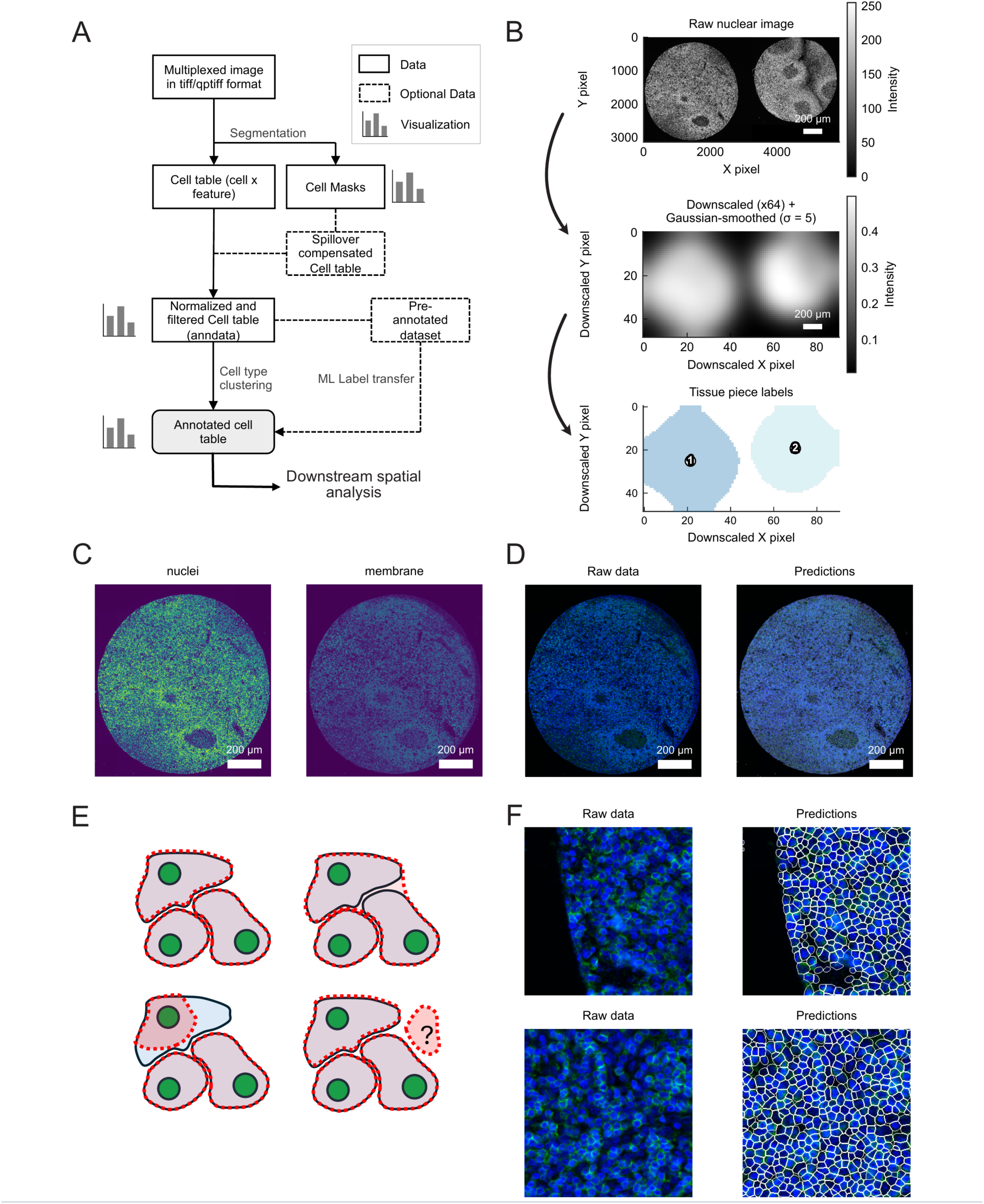
Tissue detection and segmentation. **A)** Overview of SPACEc workflow for image preprocessing and cell type assignment. The workflow starts by segmenting a multiplexed image (TIFF/QPTIFF) into cell masks and a cell table. After optional spillover compensation, the table is filtered, normalized, and stored as an AnnData object. Cell types are assigned by clustering and manual annotation or by machine-learning label transfer from a pre-annotated dataset. The annotated object is used for downstream analysis. Solid boxes indicate data, dashed boxes indicate optional data, and bar-chart icons mark steps with built-in SPACEc visualizations. **B)** Tissue detection for dearraying TMAs. Top: raw DAPI image of the TMA (3,139 × 5,865 px), which contains two cores. Middle: the same image downscaled 64-fold and Gaussian-smoothed (σ = 5). Bottom: the two tissue pieces detected by watershed segmentation (lower/upper cutoff 0.20/0.21). Following segmentation, each piece was cropped from the full-resolution image with 50 px padding, yielding reg001 (3,122 × 2,866 px) and reg002 (2,546 × 2,660 px). **C)** Segmentation input channels for reg001. Left, nuclear channel (DAPI). Right, membrane channel (pixel-wise maximum projection of CD45 and β-catenin). Scale bars, 200 µm. **D)** Segmentation of tonsil with Cellpose 4 (cpsam model). Left, raw data with DAPI in blue and the combined membrane channel in green. Right, the same image with the predicted cell masks overlaid. Scale bars, 200 µm. **E)** Schematic of the visual segmentation check. Top left, correct masks: each follows the cell membrane and contains a single complete nucleus. Top right, two adjacent cells merged into one mask (undersegmentation). Bottom left, a mask covering only part of a cell. Bottom right, a mask without a nucleus (false-positive object, e.g., debris or background signal). **F)** Two randomly sampled 300 × 300 px tiles from D, shown as raw data and predictions. Left, raw data with DAPI in blue and the membrane channel in green. Right, the same image with the predicted cell masks overlaid.

1. Downscale the tissue image. Downscaling of the image is recommended to speed up tissue detection. Downscaling is acceptable at this point as it is sufficient if the pipeline can recognize the border of the tissue (Figure 1B).

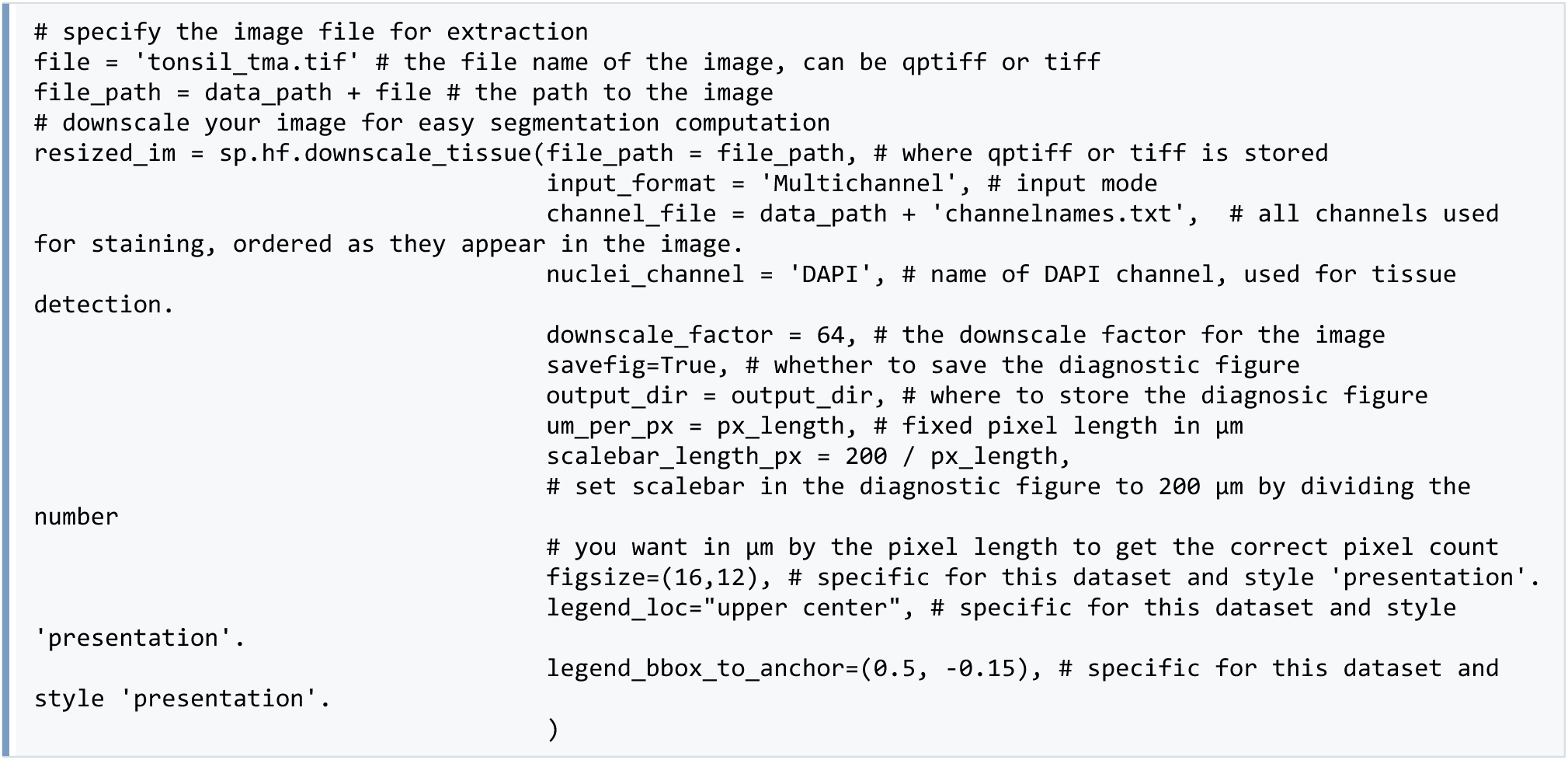

2. Set the threshold for tissue segmentation. For outlining coarse masks, the upper and lower threshold should be close: we recommend 0.01 units apart. Experiment with thresholds until the function shows a satisfactory mask (Figure 1B, middle; see Note 10).

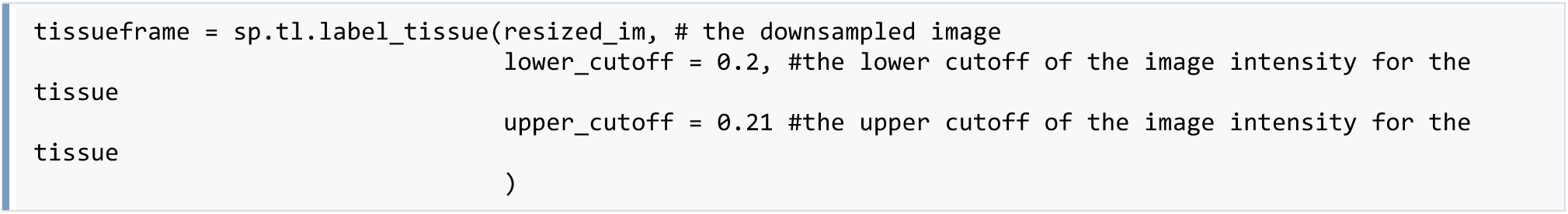

3. Visualize the label assigned to each tissue patch using the sp.pl.tissue_lables() function (Figure 1B, bottom). The tissue segments are defined in a dataframe (tissueframe) in column “tissue”.

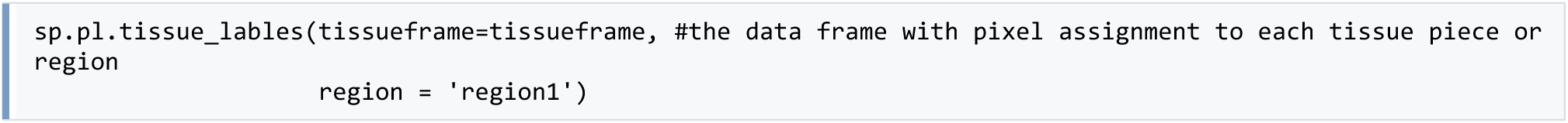

If tissue segments need to be combined or removed, the dataframe can be manually edited (see Note 11).

4. Check the remaining tissue categories with the following command.

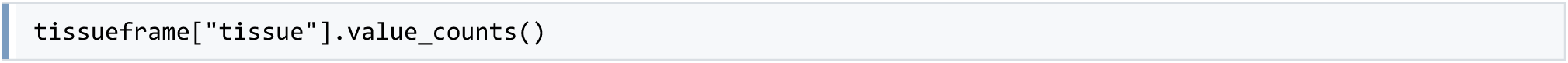

Value counts are in downscaled pixels per tissue.

5. Extract individual labeled tissues into separate Tagged Image File Format (TIFF) stacks. The annotated tissue fragments are cropped from the original input image and stored as individual TIFF stacks in the specified output directory. Because the bounding box is derived from the downscaled mask, padding adds a margin (in full-resolution pixels) around each tissue piece before cropping, to avoid clipping real tissue at the edges. The output file will follow the naming convention reg001_X01_Y01_Z01.tiff, reg002_X01_Y01_Z01.tiff, etc. (see Note 12).

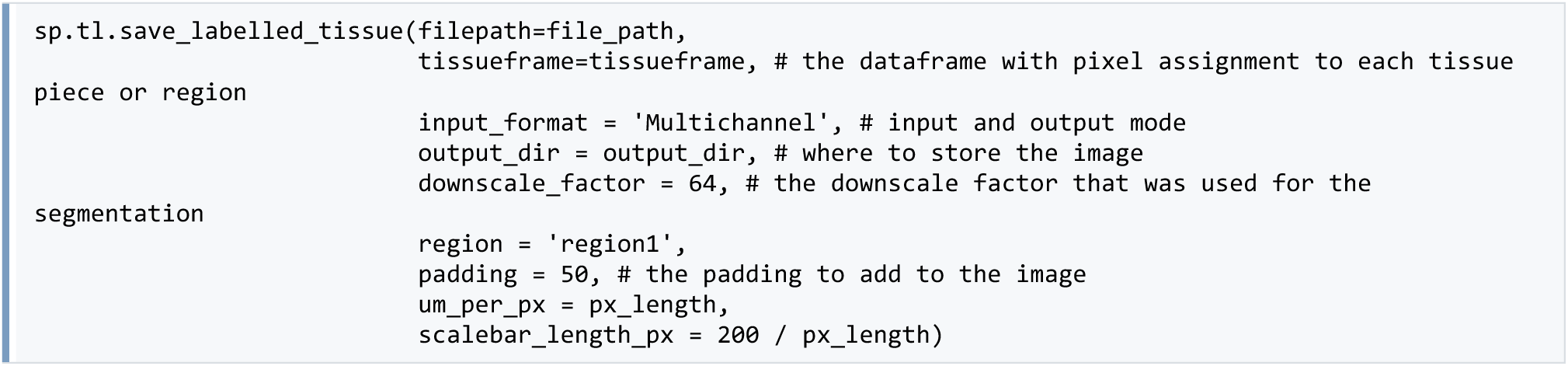

### 3.3 Cell Segmentation

1. Set the SPACEc Cellpose version to 3 or 4 [30, 31] (see Note 13). Custom models trained with Cellpose 3 will not work with Cellpose 4. If unsure, check the version with sp.hf.set_cellpose_version() before changing the installation. Pass either a built-in Cellpose model by name, or a custom model by path using the model parameter in SPACEc’s sp.tl.cell_segmentation() function. The function defaults to cyto3 for Cellpose 3 and cpsam for Cellpose 4 (see Note 14).

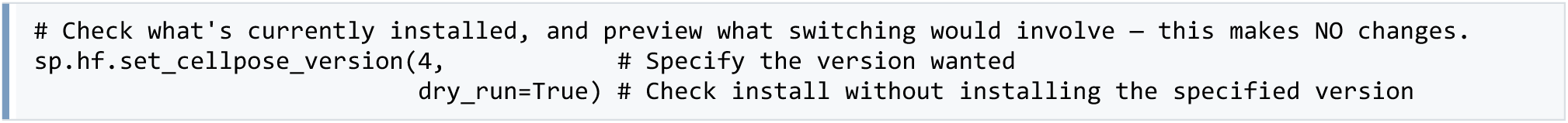

2. Visualize segmentation channels (see Note 15). Users may wish to combine multiple channels for membrane or cytoplasm-based segmentation. For instance, in the example data, CD45 and β-Catenin are combined to detect cell membranes of both immune and epithelial cells (Figure 1C). Use the visualization function sp.pl.segmentation_ch() to evaluate channel selection before initiating the segmentation process (see Note 16).

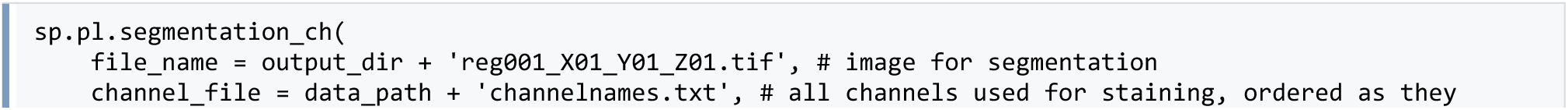
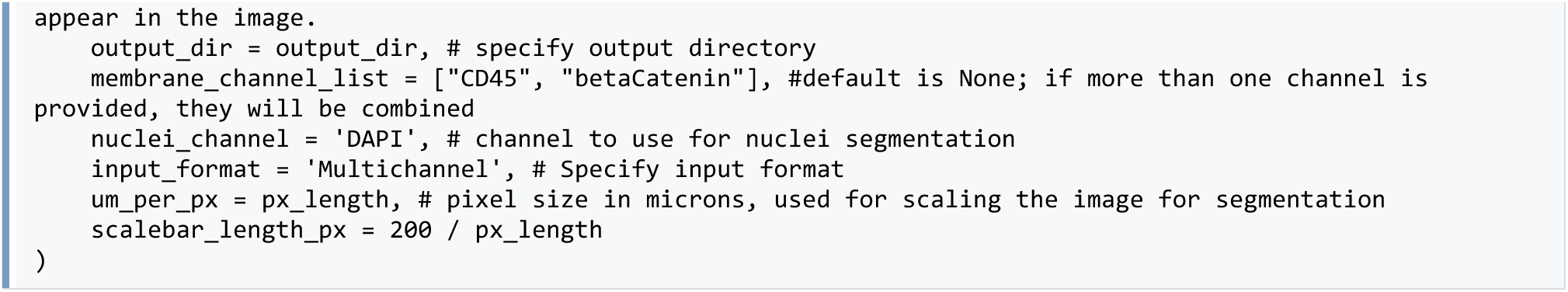

3. Perform cell segmentation. The function returns the segmentation results in the form of a dictionary that includes both the processed images and the segmentation masks. The segmentation output is saved as a CSV file, with each row representing a single segmented cell and columns containing the spatial coordinates, marker expression and morphological features per cell. If save_mask=True, the mask is additionally saved as a TIFF file (Figure 1D).

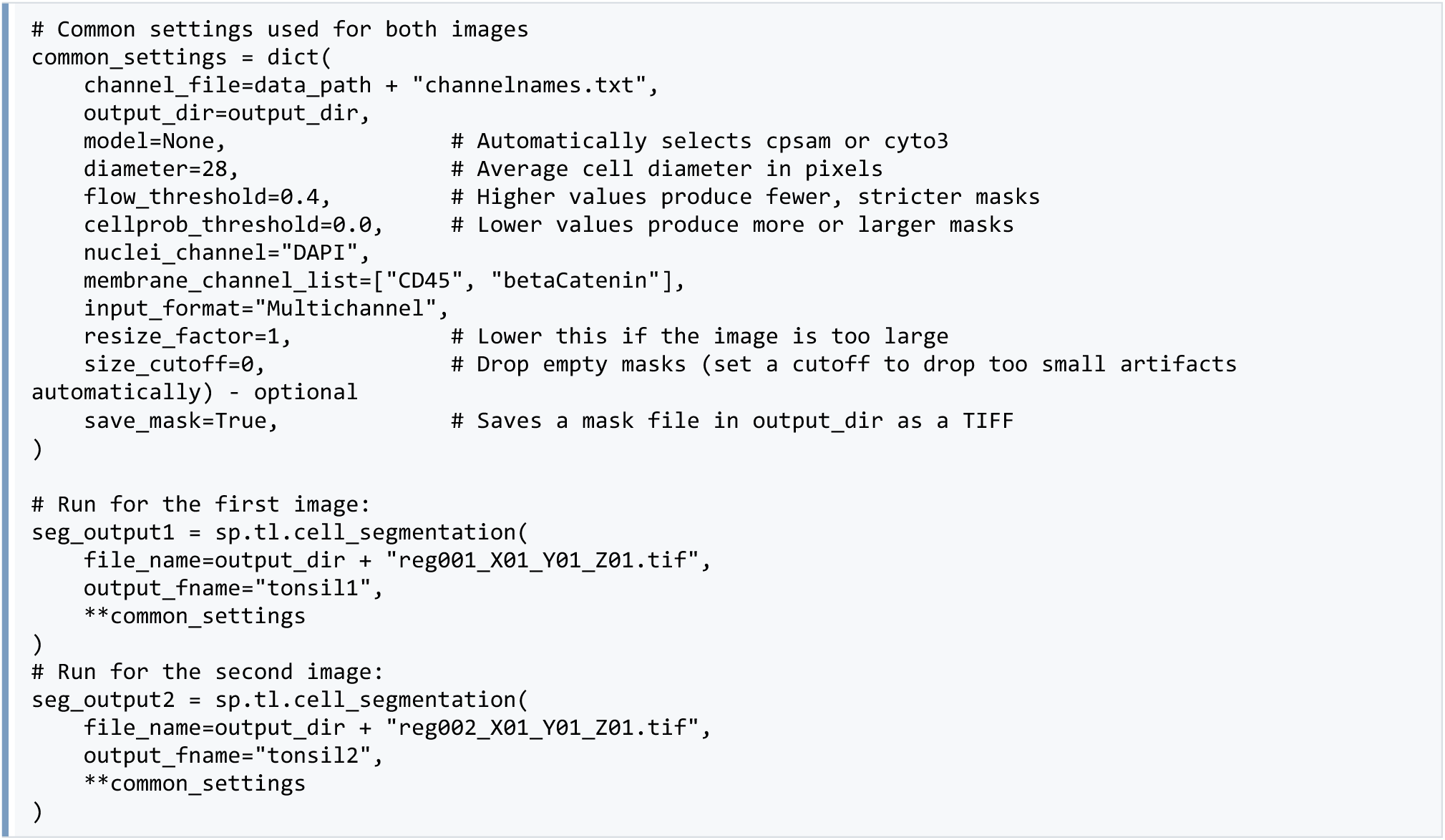

4. Visually inspect segmentation results (Figure 1E and F; see Note 17). When comparing different segmentation approaches or resuming from an earlier run, use sp.hf.hf_load_image_dict() to load your saved masks and metadata.

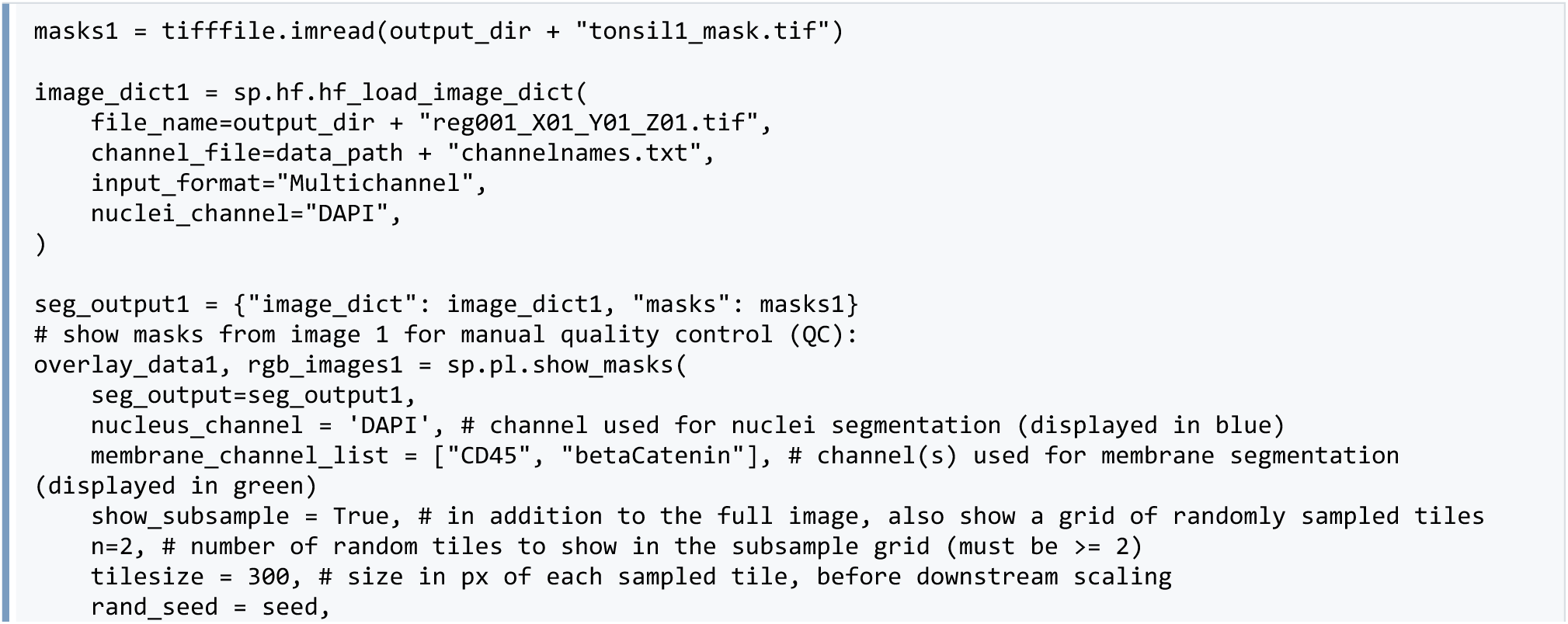
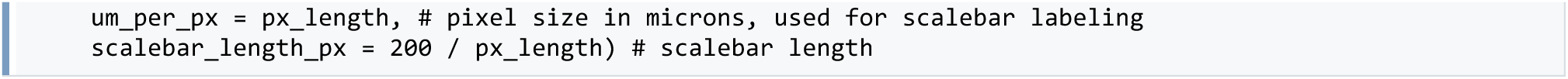

### 3.4 Data preprocessing and normalization

To enable accurate cell phenotyping on the per-cell marker expression table obtained above, filter out artifacts and normalize marker expression across images (see Note 18).

#### 3.4.1 Combine cell tables after segmentation

1. Use sp.pp.read_segdf() to create a single dataframe for all images that make up the dataset. The function concatenates all images and adds relevant metadata.

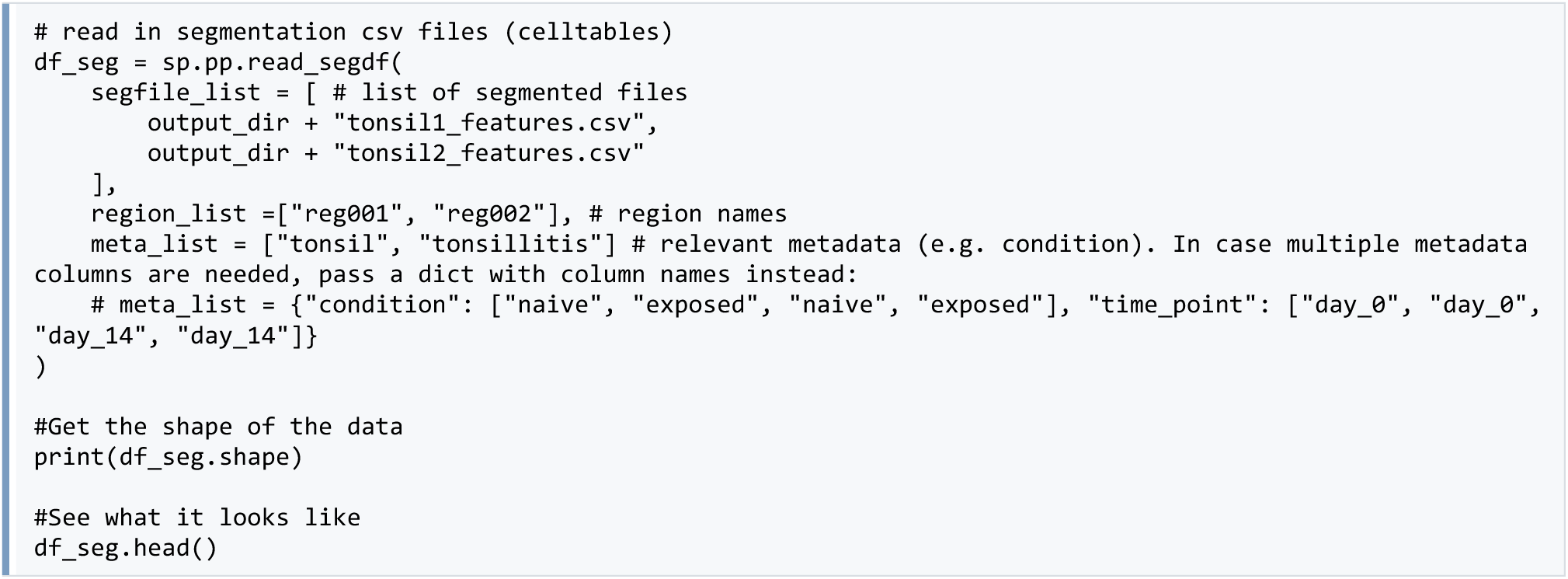

#### 3.4.2 Remove or flag artifacts by size or nuclear stain

2. Remove or flag artifacts which can reflect cell debris or dust particles based on two criteria: 1) Low intensity nuclear stain (usually 4′,6-diamidino-2-phenylindole [DAPI] or Hoechst). 2) Extremely small or big cells. Follow one of two strategies:

a. Remove segmented objects that are certainly artifacts based on a strict threshold. In our experience with CODEX analysis, usually about 1% of cells should be removed based on low size and low nuclear intensity.
b. Flag segmented objects that are likely artifacts based on a more permissive threshold. Start at 5%. These cells are not immediately removed from the dataset, but get one of the following flags: low DAPI, small area, or large area. Visualize the percentage of these flags in a cluster during cell annotation using sp.pl.extended_dotplot() and sp.pl.patch_QC() and decide at that point whether they are artifact or signal.

3. Start at 1% for removal and 5% for flagging, and run the visualization repeatedly to find the optimal cutoffs. This filtering step should remove small necrotic tissue areas (see Note 19).

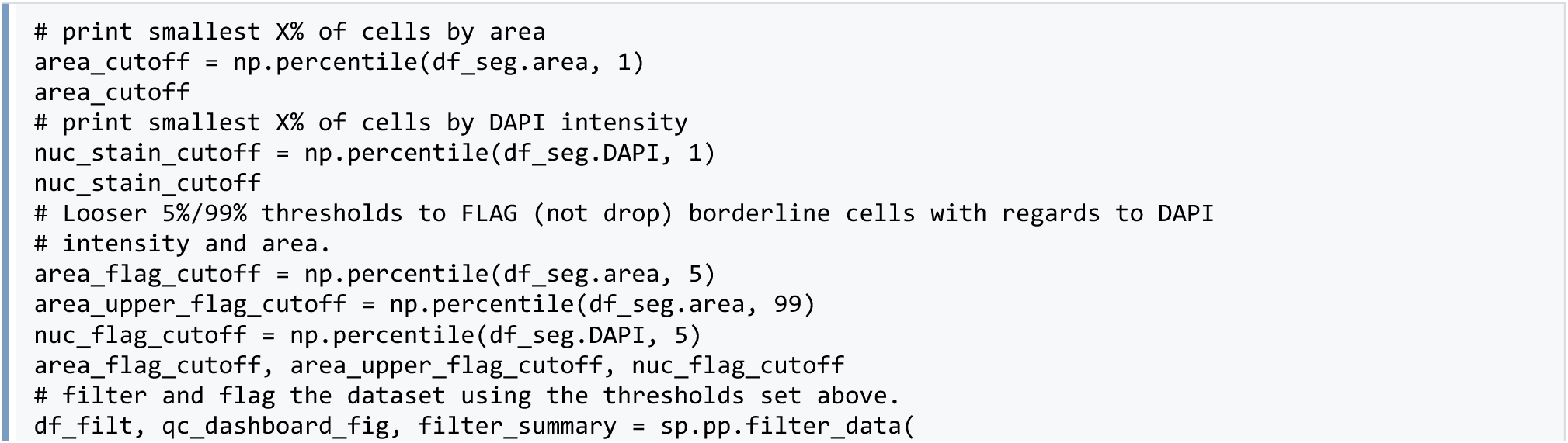
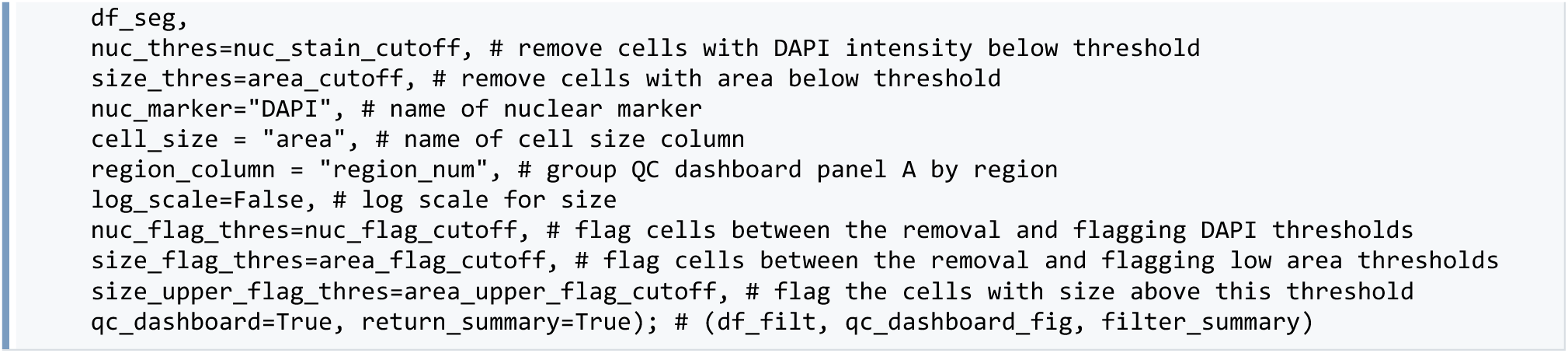

#### 3.4.3 Marker expression normalization

4. Perform expression normalization per region. Technical variation can cause intensity differences between images. Normalizing marker intensity reduces the intensity ranges between channels and facilitates more accurate cell-type annotation (see Note 20). SPACEc provides zscore, double_zscore, MinMax, and ArcSin normalization.

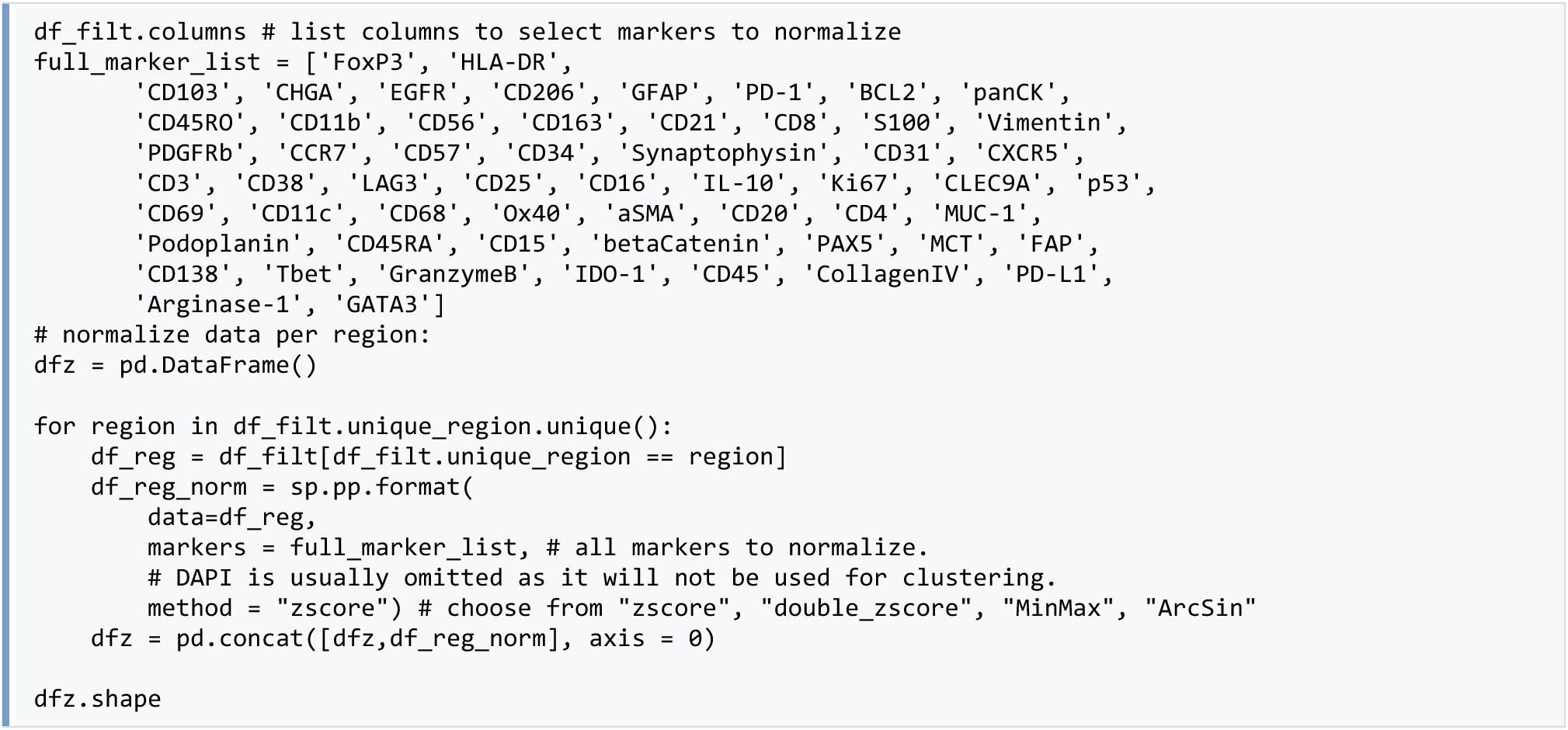

#### 3.4.4 Remove or flag artifacts by abnormal marker expression

5. Identify and filter potentially autofluorescent cells by estimating which cells are outliers for the amount of positive markers (Count) and for the total marker expression of a cell (Score_sum). sp.pp.marker_score_thres() plots a histogram of both quantities per region (Figure 2A). Tune the cut_off, and, optionally, a more permissive flag_cut_off parameters to detect outlier cells with autofluorescent profiles and save the thresholds returned (see Note 21).

**Figure 2.**
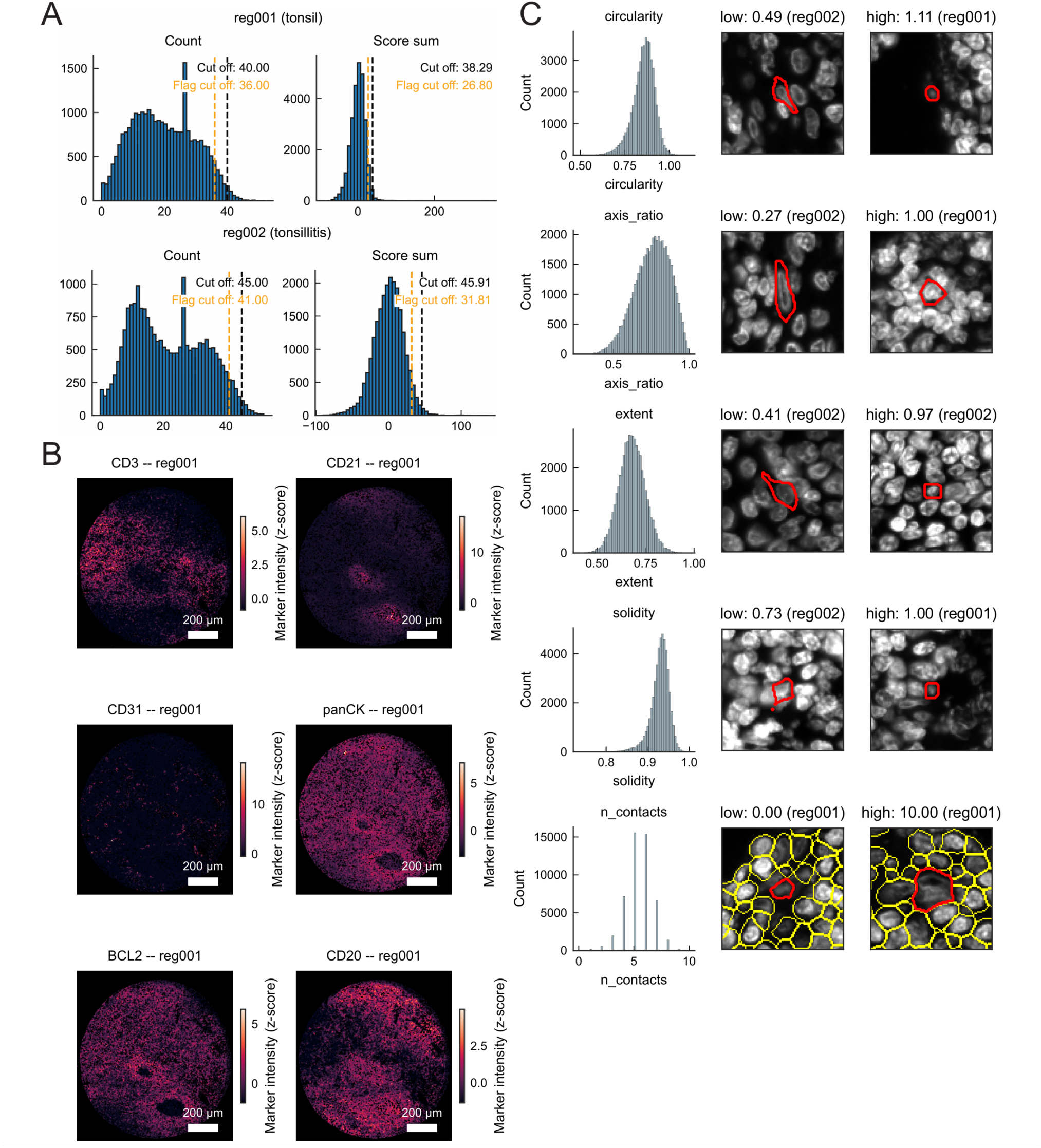
Quality control of segmentation results. **A)** Detection of cells positive for an implausible number of markers (e.g., autofluorescent debris) in reg001 (tonsil) and reg002 (tonsillitis). Shown are cells after DAPI and size filtering and before noise removal (reg001, n = 27,500; reg002, n = 22,530). Per-cell intensities of all 58 markers are z-score-normalized within each region. Left, Count: number of markers with a z-score ≥ 0 per cell. Right, Score sum: sum of the z-scores of all 58 markers per cell. Histograms show the number of cells. Black dashed lines mark the removal cutoffs (99th percentile, cut_off = 0.01); cells above either cutoff are removed. Orange dashed lines mark the more permissive flagging cutoffs (95th percentile, flag_cut_off = 0.05); remaining cells above either cutoff are flagged as noisy and evaluated downstream (Figure 3C). Cutoff values are given in each panel. **B)** Spatial expression of selected markers in tonsil: CD3, CD21, CD31, PanCK, BCL2 and CD20. Per cell intensities are z-score-normalized within each region and mapped onto the segmentation masks. Color bars show marker intensity (z-score) and are scaled separately for each marker. Cells are shown after artifact removal. Scale bars, 200 µm. **C)** Morphology and contact features computed from the segmentation masks for all cells. Features are circularity (4π·area/perimeter²), axis_ratio (minor/major axis of the best-fit ellipse), extent (area/bounding-box area), solidity (area/convex-hull area) and number of directly touching neighbor cells (n_contacts). Left, distribution of each feature. Right, DAPI crops of the lowest- (low) and highest-scoring (high) cell for each feature, with the cell outline in red and the feature value and region in each title. For n_contacts, outlines of neighboring cells are shown in yellow.

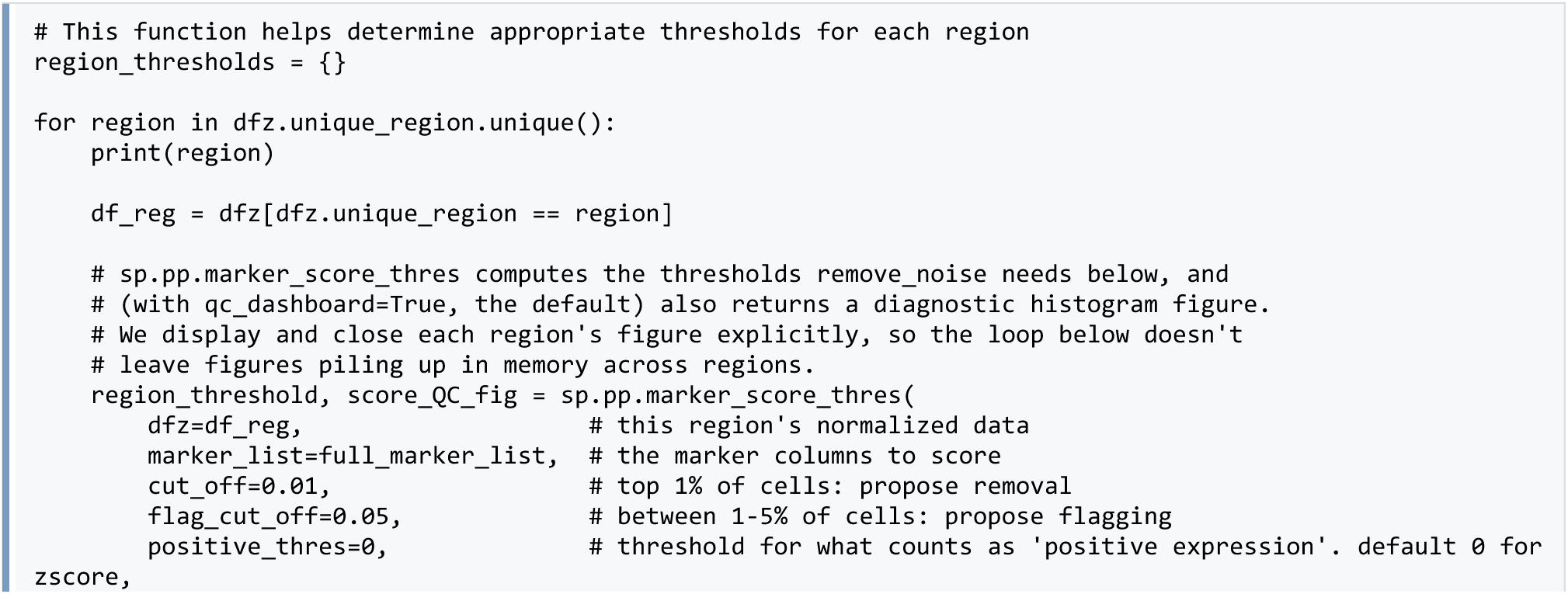
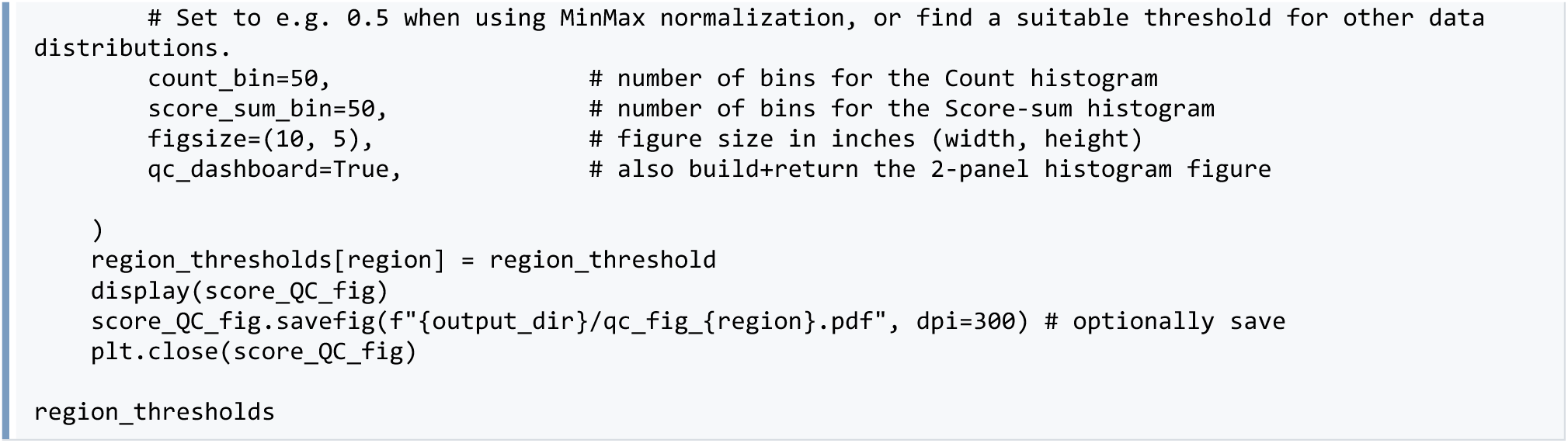

6. Remove the top cut_off% of all cells that are highly expressive for all antibodies, and flag the next band out to flag_cut_off%, using the thresholds computed above.

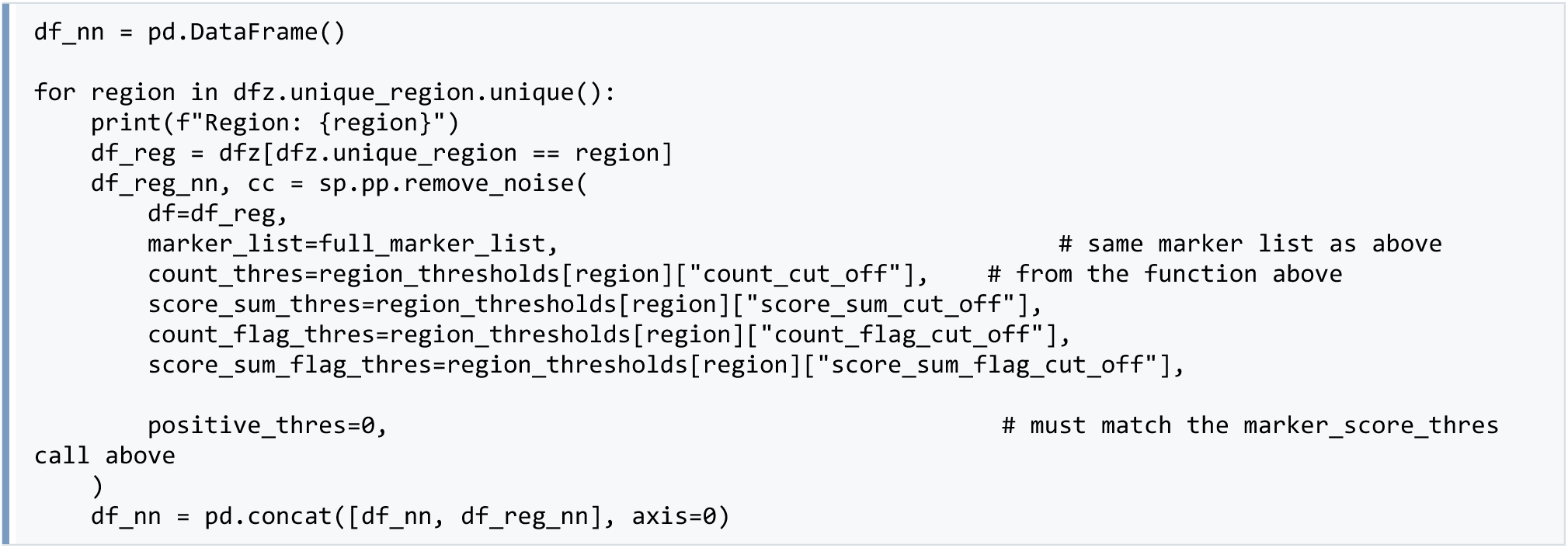

#### 3.4.5 Final preprocessing Quality Control: visualize marker expression

7. Before moving on to phenotyping, check if each marker stained reliably (Figure 2B). Use sp.pl.expression_on_masks() to plot the spatial marker distribution onto the segmentation masks. If a marker seems to not have stained properly, add it to a list (e.g. nonFuncAb_list) and remove it from the dataset.

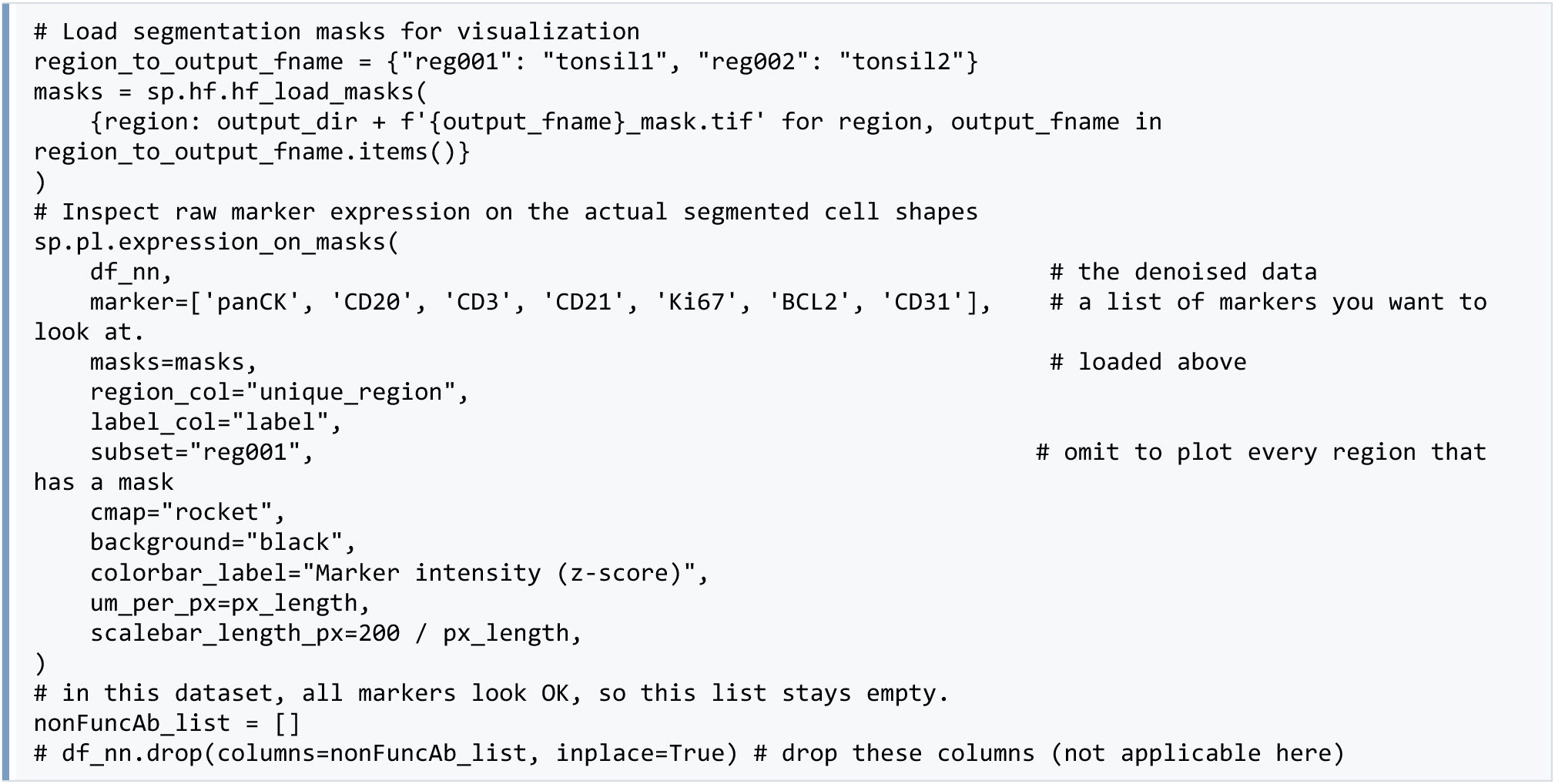

#### 3.4.6 Create and save AnnData object

8. Convert the cell matrix to an AnnData object (see Note 22).

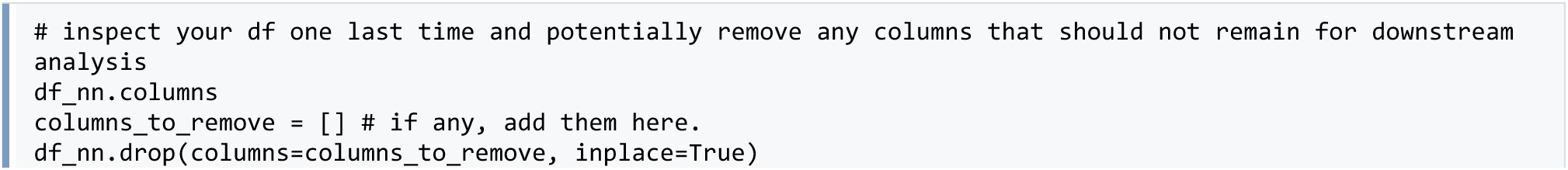
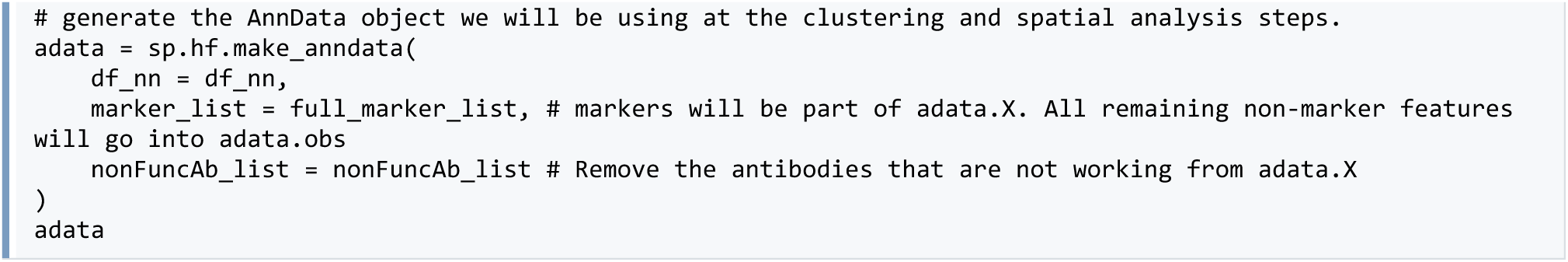

9. Optional: Save masks to the AnnData object to easily plot these masks later. Saving masks inside the AnnData object increases its size.

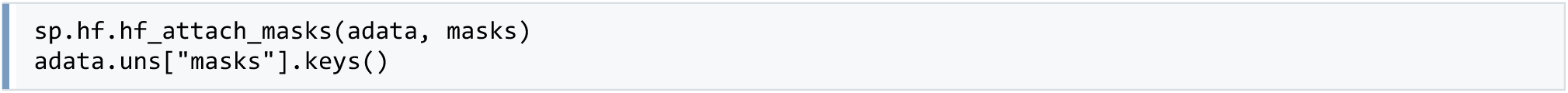

10. Save the AnnData object as a .h5ad file that can be loaded from disk for later analysis.

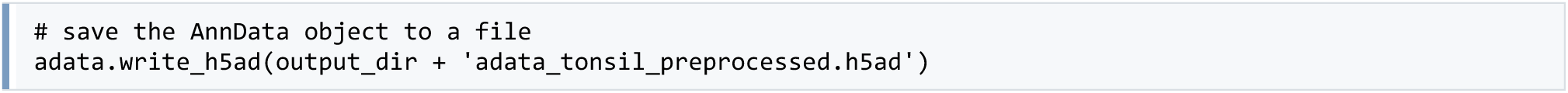

11. Test if the AnnData object can be read from file.

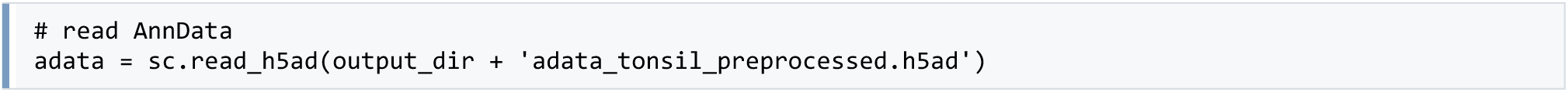

### 3.5 Cell Type Annotation

After preprocessing the single-cell data, the next step is to assign cell types. One of the most common approaches to identifying cell types is through clustering. For complex datasets, multiple rounds of iterative clustering are often necessary. There are two typical approaches to clustering of multiplexed imaging data. The first approach starts by clustering at the broad cell-type level (e.g., B cells, T cells), followed by subclustering. The second uses the inverse approach: first overcluster into many more clusters than biologically plausible, followed by merging similar clusters. In this chapter, we describe the first approach.

#### 3.5.1 Optional: add morphology and contact features

1. Compute a set of shape and contact descriptors per cell from the segmentation mask and add them to adata.obs. Use this as additional signal to consult during phenotyping (see Note 23). Taking morphological features into account can be helpful for cell type annotation, for example when morphology or cell density is informative of the cell type, especially when certain cells are stained nonspecifically. Cell-cell contact calculation requires that masks have been added to adata.uns (see Section 3.4.6).

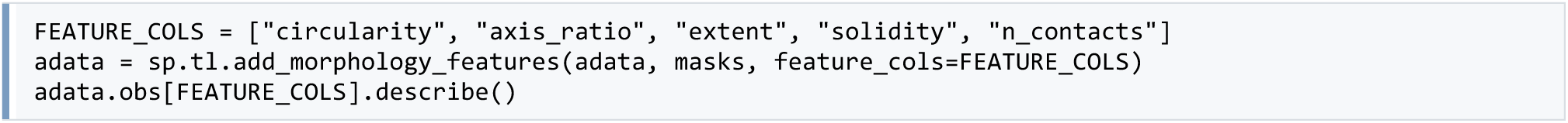

2. Check each feature’s distribution against a real example from each end: the histogram on the left, and an image patch of the lowest- and highest-scoring cells on the right (Figure 2C).

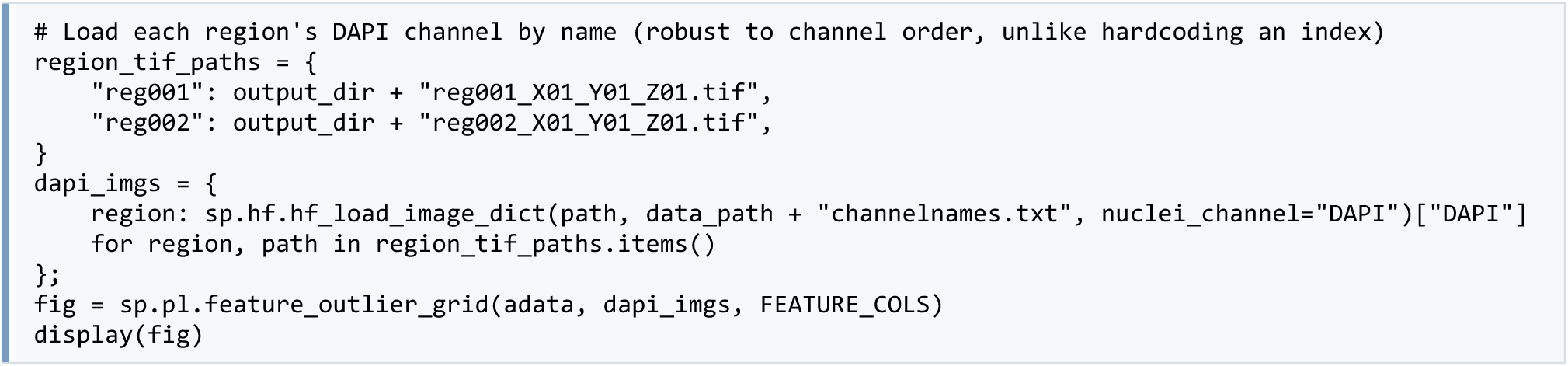

#### 3.5.2 Select markers for clustering

3. Restrict clustering to markers that uniquely define cell types or major cell lineages (e.g., CD45 for hematopoietic cells). Functional markers that occur across lineages should be omitted at this stage (Figure 3A).

**Figure 3.**
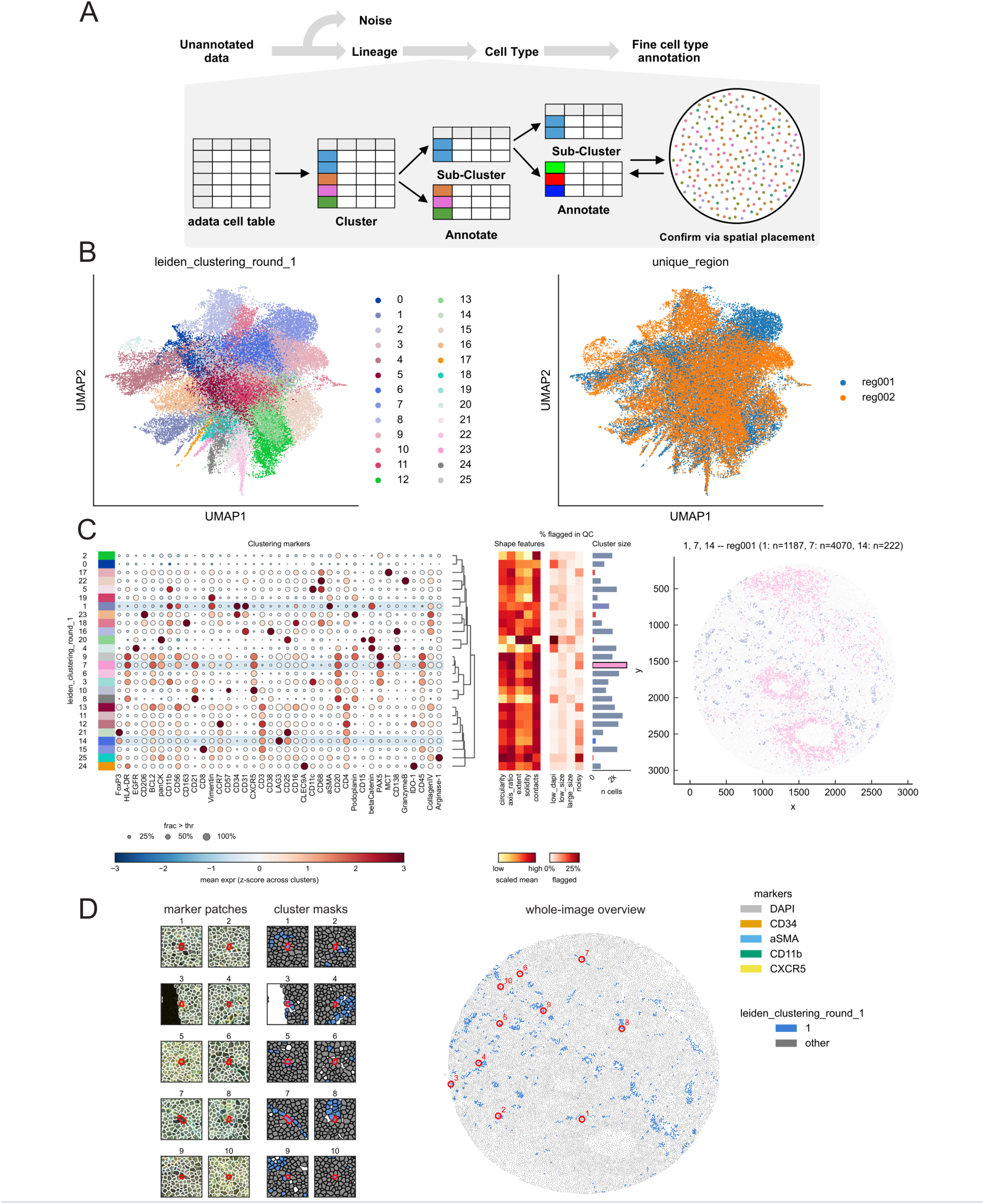
Hierarchical cell type annotation and annotation quality control. **A)** Schematic of hierarchical cell-type annotation. Unannotated cells are first resolved into lineages, with noise removed, then into cell types and finally into more detailed cell types. At each level, the AnnData cell table is clustered. Clear clusters are annotated, and mixed clusters are subclustered and annotated in further rounds. Annotations are iteratively confirmed by inspecting the spatial placement of the cluster in the tissue. **B)** UMAP embedding of all cells, colored by first-round Leiden cluster (left; 26 clusters) and by region (right; reg001, reg002). The overlap of the two regions indicates no major batch effect between the cores. **C)** Extended dot plot of the first clustering round. Leiden clustering (resolution 1, 10 nearest neighbors) on 39 lineage-defining markers produced 26 clusters (0–25). Dot color shows mean marker expression (z-score across clusters). Dot size shows the fraction of cells with expression > 0. The dendrogram shows hierarchical relationships between clusters. Heat maps to the right of the dendrogram show per-cluster shape features (mean, scaled per feature) and the percentage of cells carrying each quality-control flag (low DAPI, small size, large size, noisy (autofluorescent-like signal)). Bars show cluster size. Clusters 1, 7 and 14 are highlighted, and their locations in reg001 are shown on the right (coordinates in pixels). Clusters containing <1% of cells are flagged. **D)** Inspection of cluster 1 in reg001 (tonsil). Cluster 1 expresses both stromal and immune markers. Left, 10 randomly selected cells of cluster 1 shown with their direct neighborhood with marker overlays (DAPI, CD34, aSMA, CD11b, CXCR5). Middle, the corresponding segmentation masks, with cluster 1 cells in blue and other cells in gray. Right, whole-core overview of cluster 1 cells (red marks indicate the positions of the displayed patches).

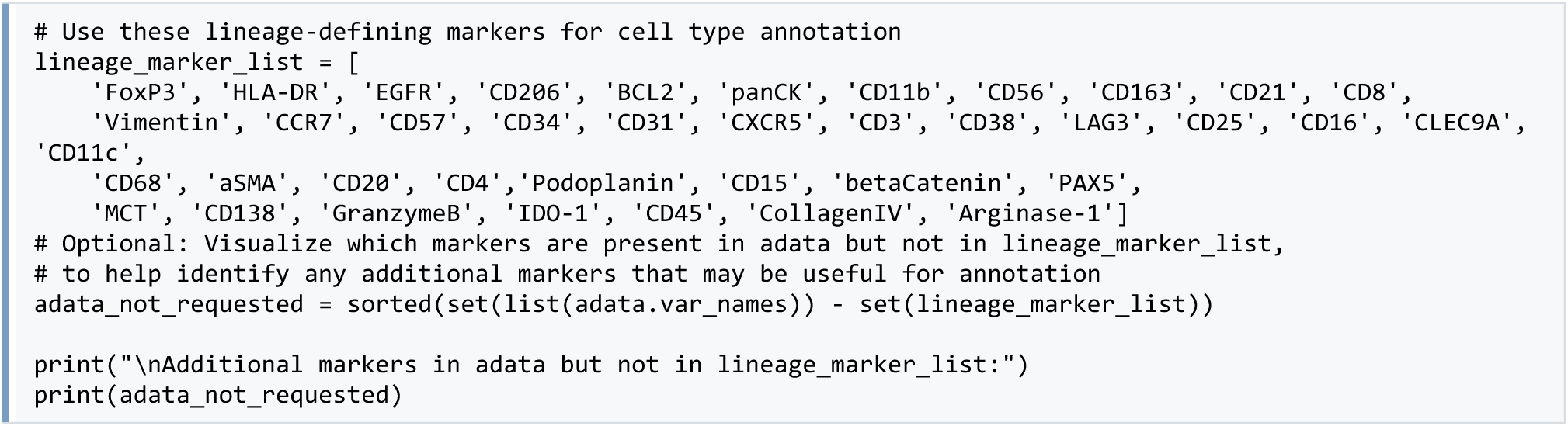

#### 3.5.3 Run initial clustering

Cluster your dataset based on normalized marker expression using sp.tl.clustering(). SPACEc supports multiple clustering backends (see Notes 24–26).

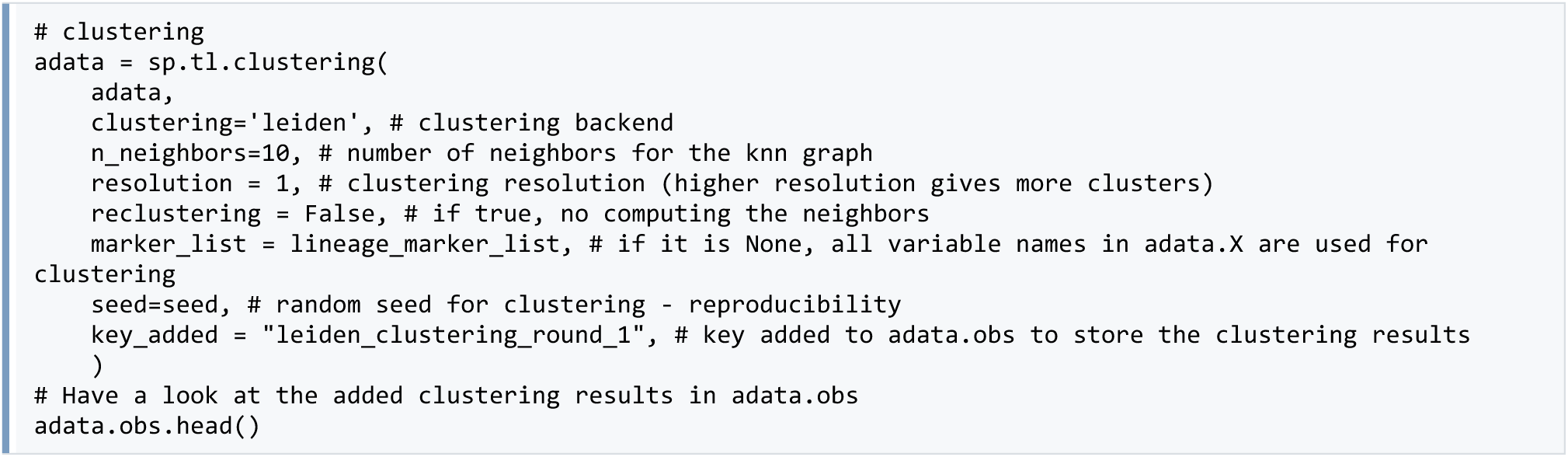

#### 3.5.4 Visualize initial clustering

##### 3.5.4.1 UMAP

4. Investigate clustering results via Scanpy or SPACEc tools. The Uniform Manifold Approximation and Projection (UMAP) space of regions containing largely the same cell types should overlap, as shown in the example (Figure 3B; see Note 27).

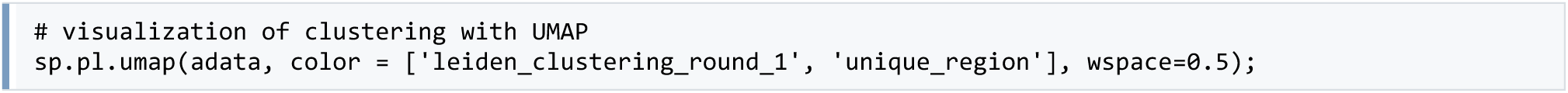

##### 3.5.4.2 Extended dot plot

5. Assign cluster phenotypes: Run sp.pl.extended_dotplot() to visualize marker-expression profiles for each cluster and assign a phenotype based on the combined expression pattern (Figure 3C). The plot includes morphological features, cluster abundance, quality-control flags, and markers excluded from clustering to enable more informed decisions. When a cluster’s identity remains unclear, subcluster the uncertain cluster.

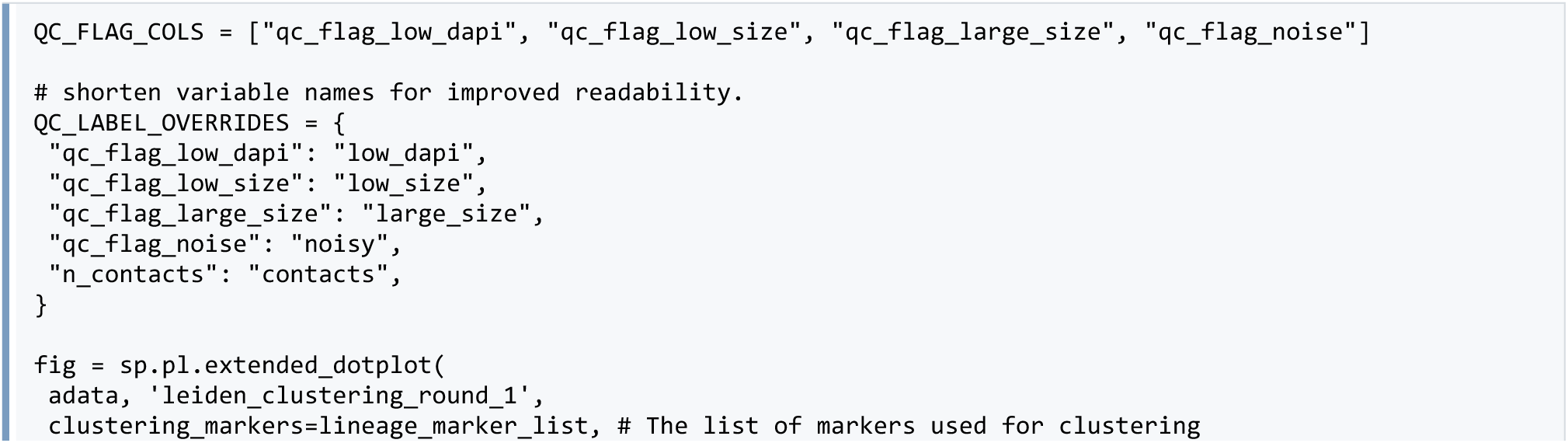
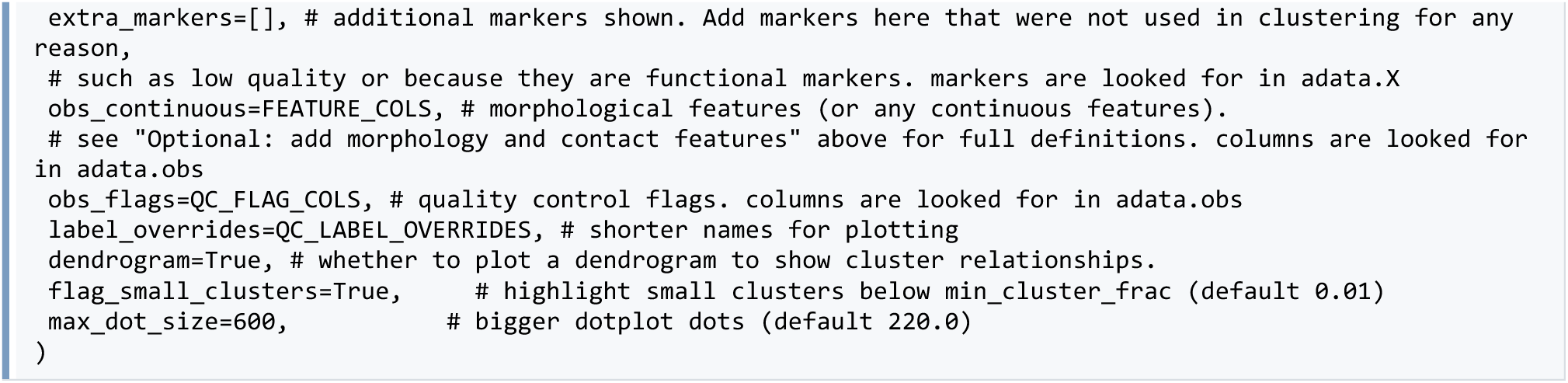

6. Highlight selected clusters and plot their positions on the image using the same function (Figure 3C; see Note 28). This is helpful to inspect if a cluster represents a specific spatial feature.

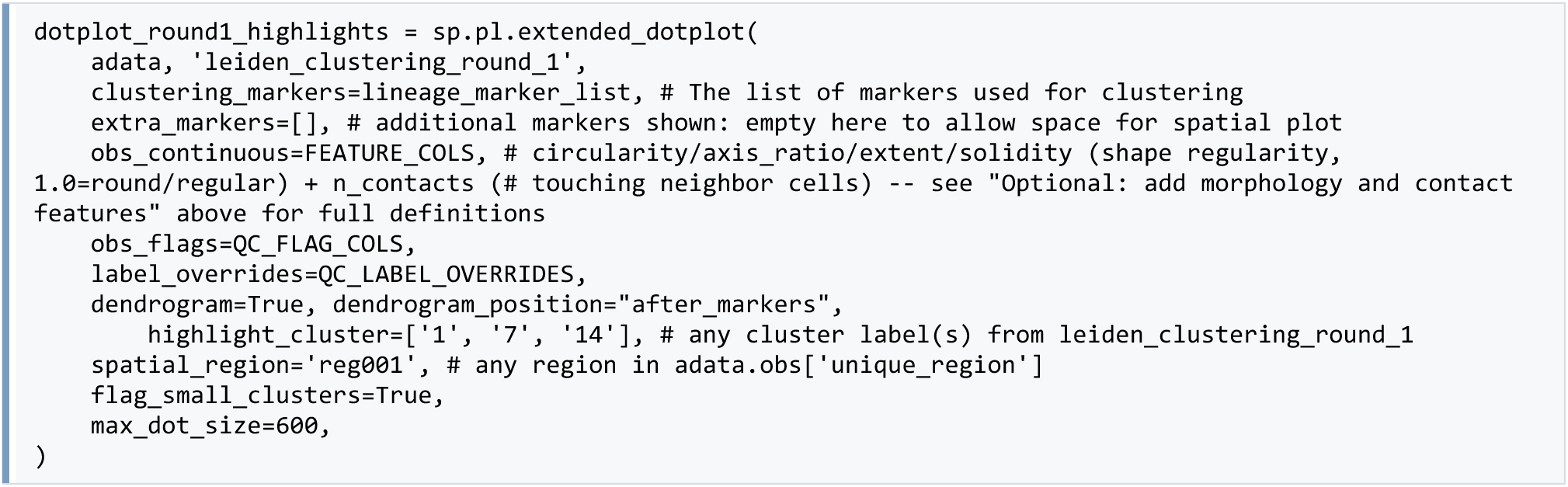

##### 3.5.4.3 Spatial snapshots

7. Inspect a specific cluster in its direct spatial context. Use the sp.pl.patch_QC() function to inspect twenty cells in a small patch and their direct neighborhood (Figure 3D; see Note 29).

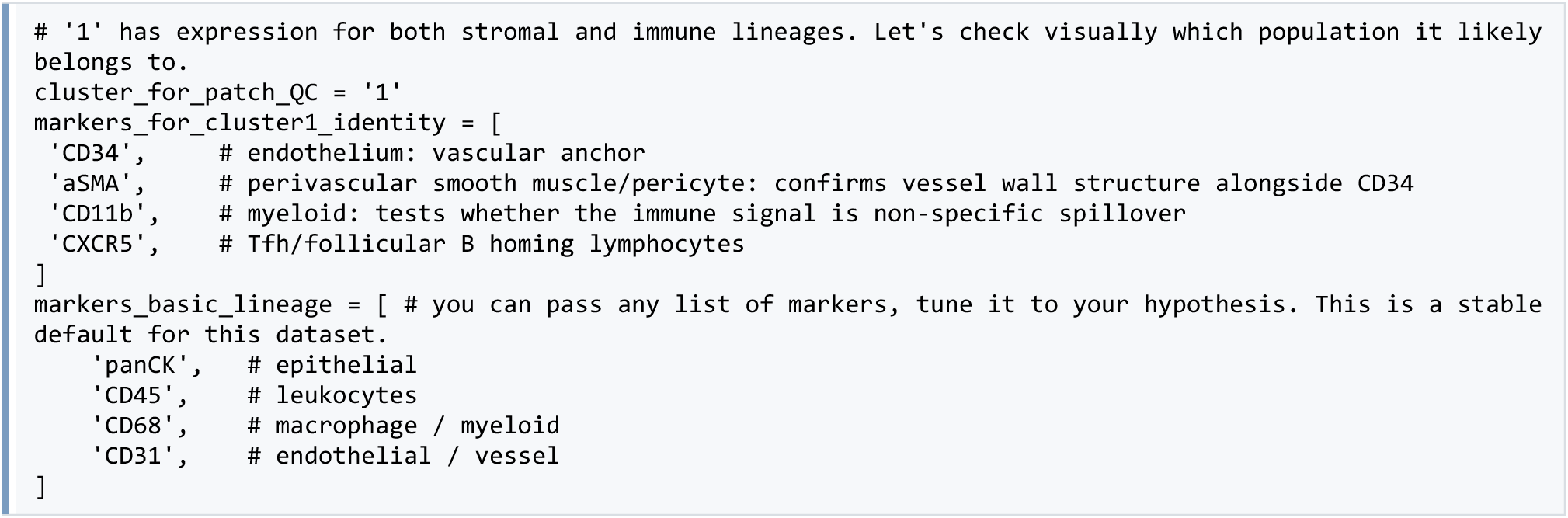

Based on this visual inspection, cluster 1 cells were vessel-like in some but not all patches. Therefore, this cluster was selected for subclustering.

8. For fast but comprehensive inspection of clusters in next steps, select and preload images or regions for patch quality control (see Note 30). Choose representative images from different batches, experimental conditions, staining or quality levels, and samples with known artifacts. The aim is to visualize signals that might be skewing your clustering, and which might only be present in a subset of images. For clusters of interest, create a sp.pl.patch_QC() figure of each of these regions.

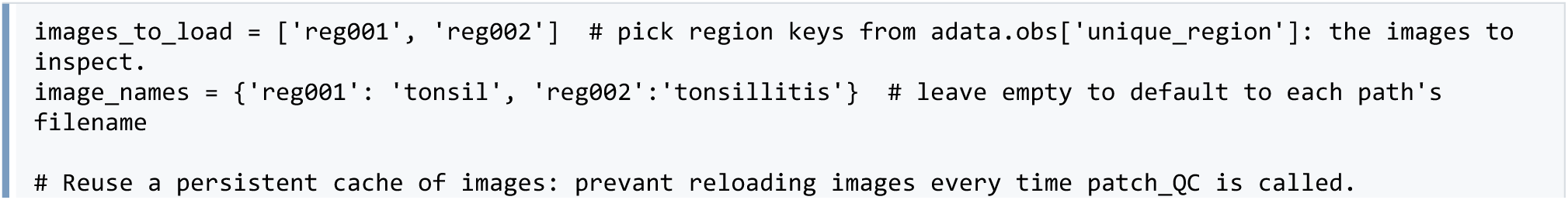
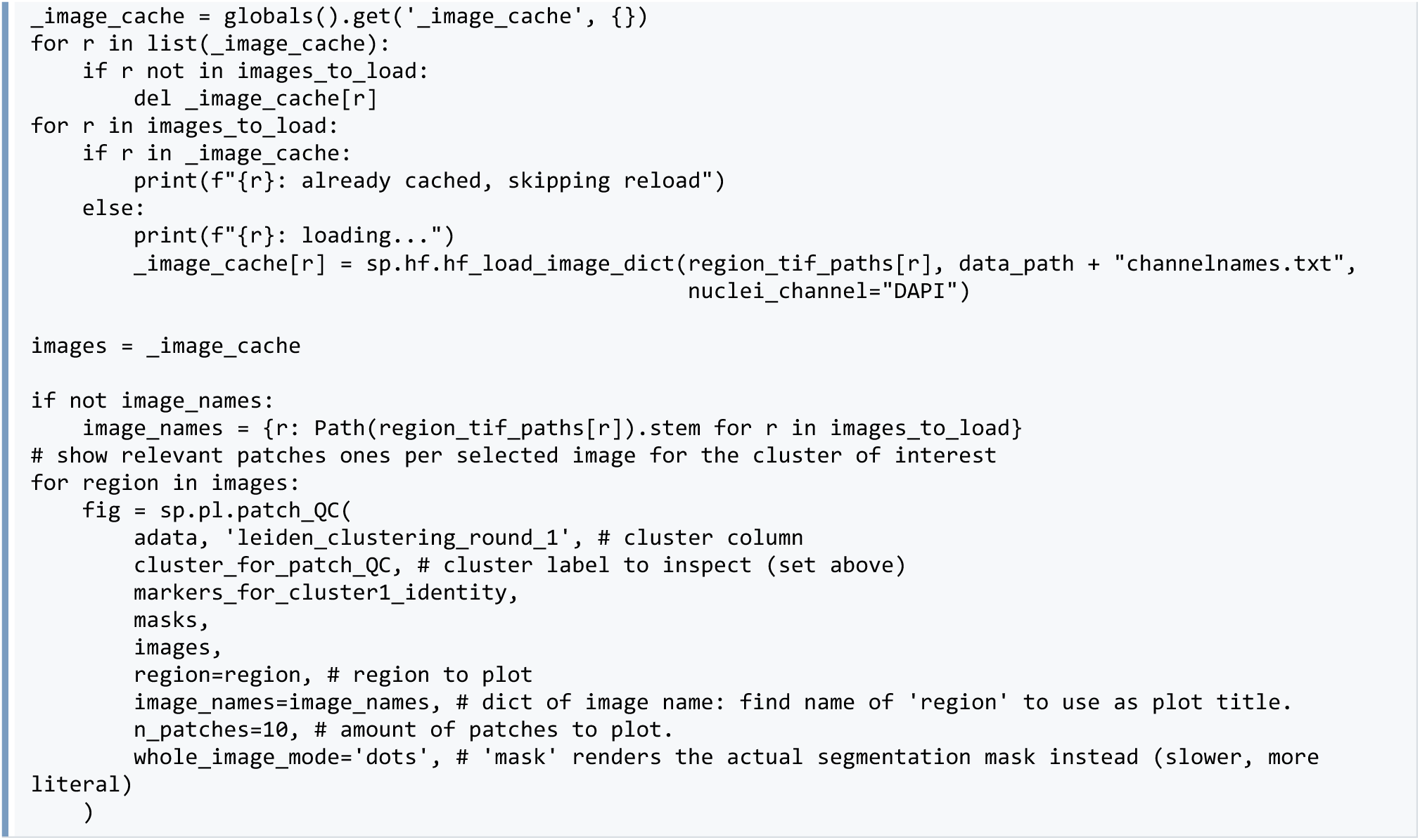

#### 3.5.5 First round of annotations: Define a phenotype dictionary and evaluate the proposed annotation

9. Create, review, and apply the first-round cluster annotations: Define a cell-type-to-marker dictionary, run sp.tl.suggest_annotation() in mode=“auto” to generate all proposed labels or in mode=“manual” to review clusters interactively (Figure 4A).

**Figure 4.**
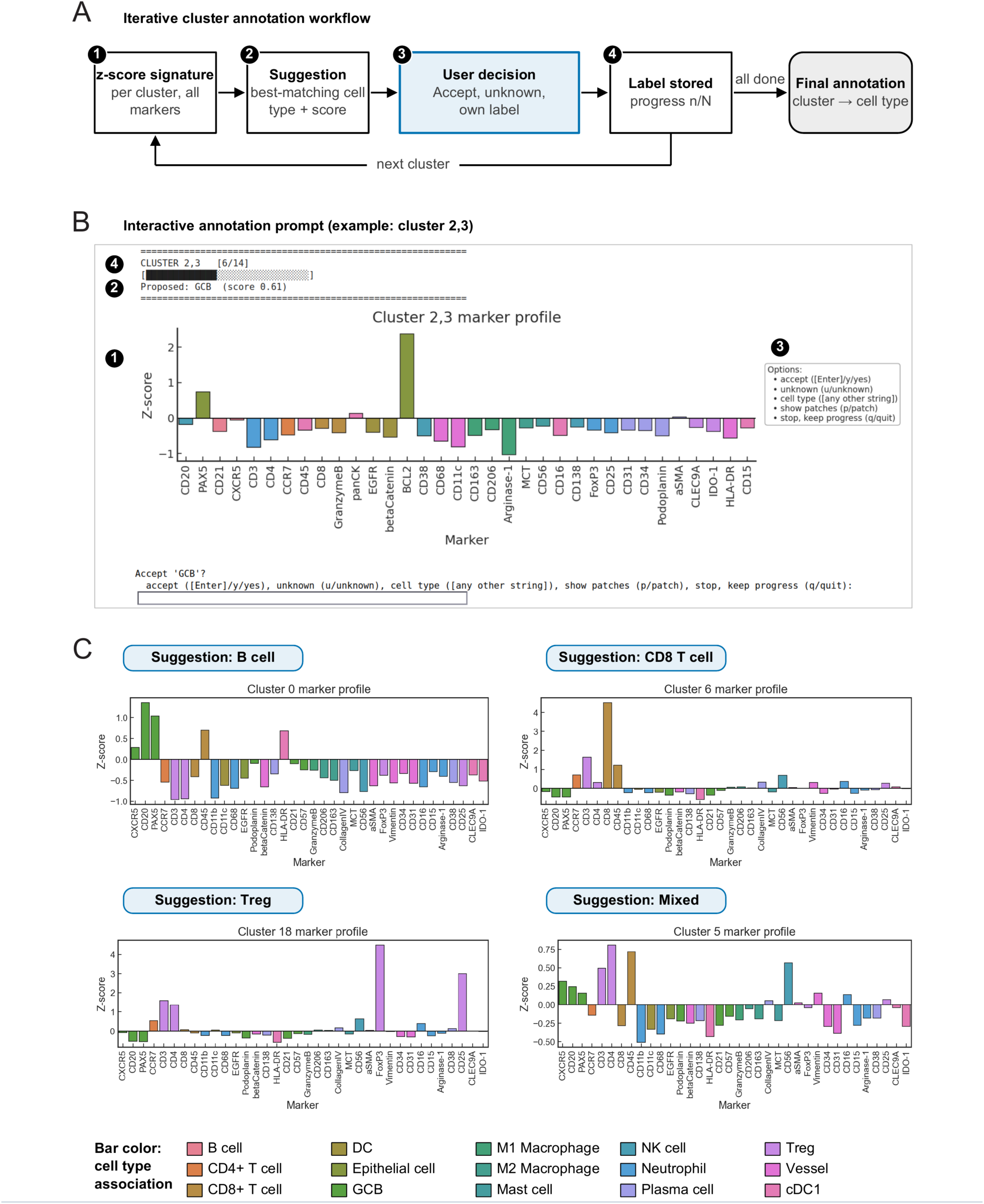
Looped interactive cell type annotation based on z-score profiles. **A)** Workflow of the interactive annotation mode (mode = “manual”), which proceeds one cluster at a time. 1. The per-marker z-score signature of the cluster is displayed. 2. A cell type is suggested together with its score, defined as the mean z-score of that cell type’s markers in a user-defined marker dictionary. A cluster is suggested as “Unknown” if its best score is too low, or as “Mixed” if the two best-scoring cell types are too close to call. 3. The user accepts the suggestion, marks the cluster as unknown, enters an own label, or first inspects image patches of the cluster. 4. The label is stored and the next cluster is shown. Progress is saved, so annotation can be stopped and resumed. Once all clusters are done, the result is a cluster-to-cell-type mapping that is applied with sp.tl.annotate_clusters(). **B)** Example of the interactive prompt (cluster “2,3”; cluster 6 of 14). Numbered badges correspond to the steps in (A): marker z-score profile (1), proposed cell type with score (2), decision options (3) and progress bar (4). **C)** Representative z-score signatures for four clusters with clear (B cell, CD8+ T cell, Treg) or ambiguous (Mixed) suggestions. Bars show the z-score of each marker across clusters and are colored by the cell type with which the marker is associated in the marker dictionary. If a marker is associated with multiple cell types it will only be highlighted for one.

10. Edit the returned annotation dictionary as needed, assign unresolved or mixed clusters the placeholder label “Unknown” or “Mixed”, and pass the reviewed dictionary to (see Note 31). In mode=“manual” (Figure 4B), the header indicates the user’s annotation progress ([6/14]). The options panel on the right lists every choice available for this call. To inspect spatial snapshots using the show patches (p/patch) option, pass masks/images.

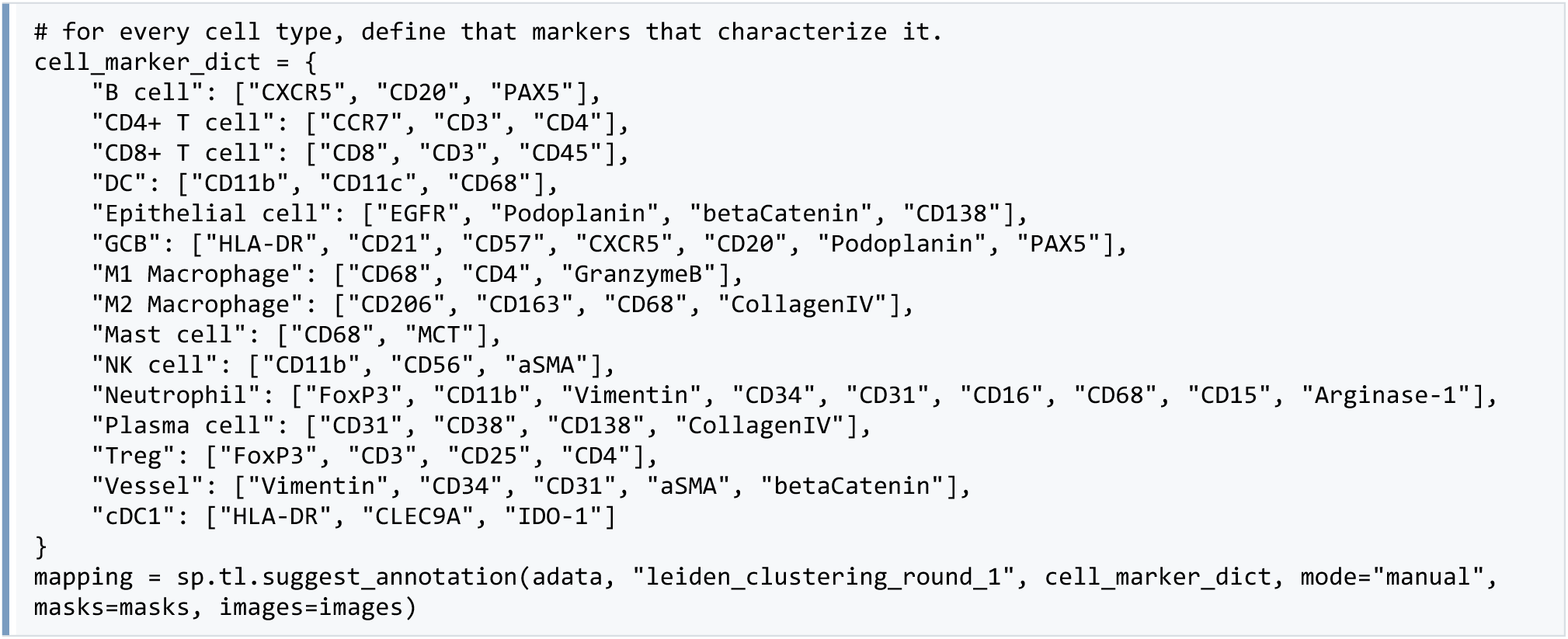

#### 3.5.6 Apply the first round of annotation to the AnnData object and visualize the result

11. Use sp.tl.annotate_clusters() to apply the mapping to the clusters. In SPACEc, mapping generation and annotation of the AnnData object are split on purpose. This lets you inspect and correct the mapping before it is applied. auto_mapping gets you partway, but a real annotation dictionary still needs a careful look at each cluster.

12. Use the mode=“manual” for a per-cluster review (Figure 4C). Alternatively, revisit automatic annotation results using sp.pl.extended_dotplot() or sp.pl.patch_QC(). The dictionary passed to sp.tl.annotate_clusters() is the result of that review (see Note 32).

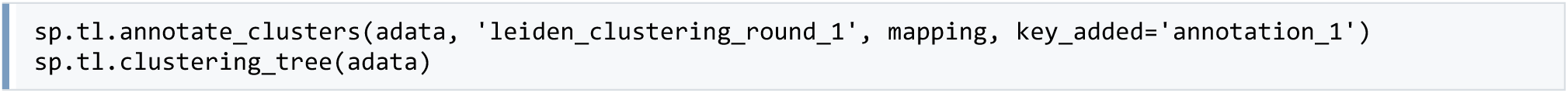

13. Visualize the annotation to decide which clusters need further refinement in the next round (Figure 5A).

**Figure 5.**
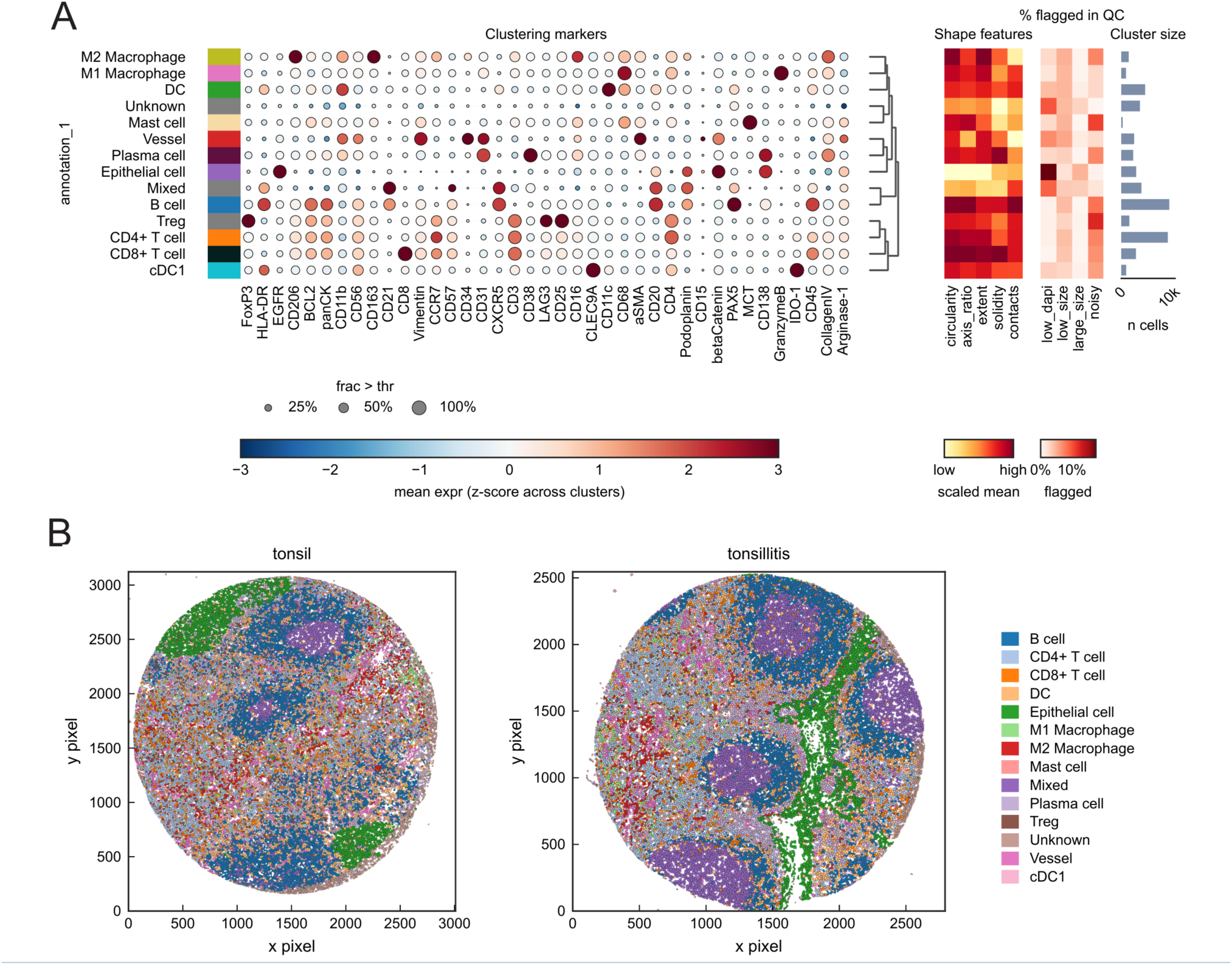
Visualizing the annotated clustering results. **A)** Extended dot plot of the first-round annotation, with the same layout as Figure 3C. Annotations were assigned with sp.tl.suggest_annotation() followed by manual review (explained in Figure 4). “Unknown” and “Mixed” mark clusters that could not be assigned with confidence. **B)** Spatial distribution of first-round cell-type annotations (annotation_1) in the tonsil (reg001) and tonsillitis (reg002) cores. Each mask is colored by its assigned annotation. Axis units in pixels.

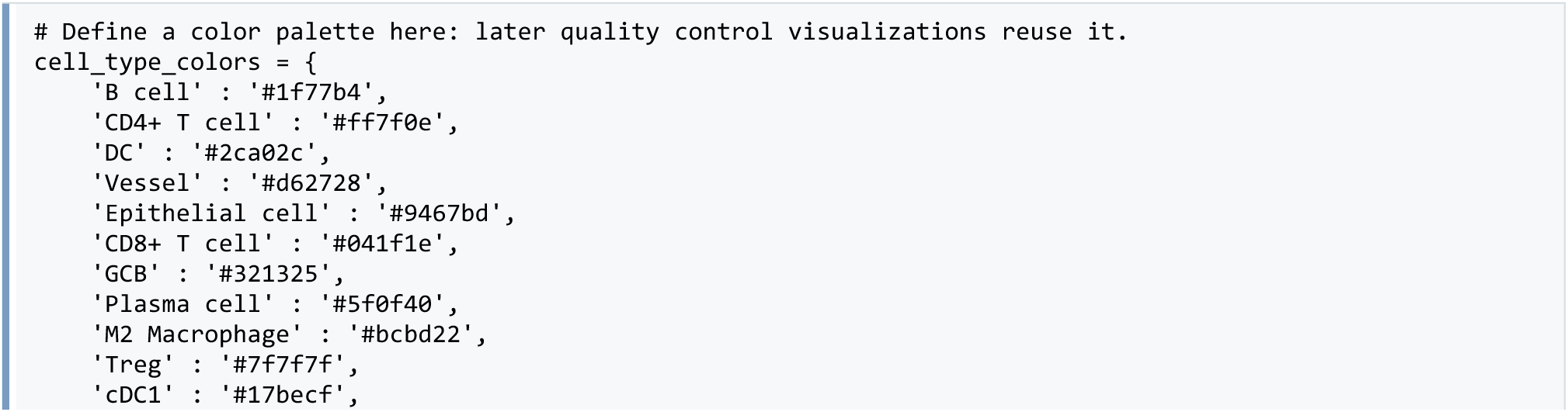
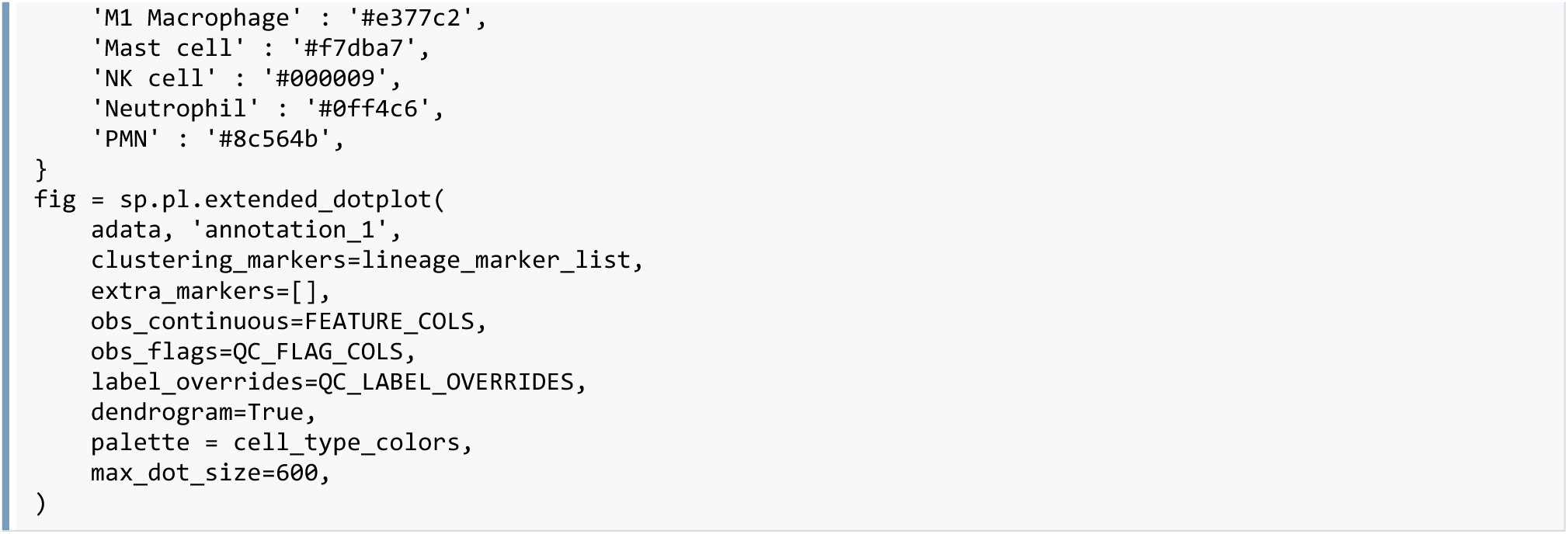

14. Inspect if the spatial positioning of cell types across all images is biologically plausible (Figure 5B). This is much easier in structured tissues such as lymphatic organs. However, we always recommend this step.

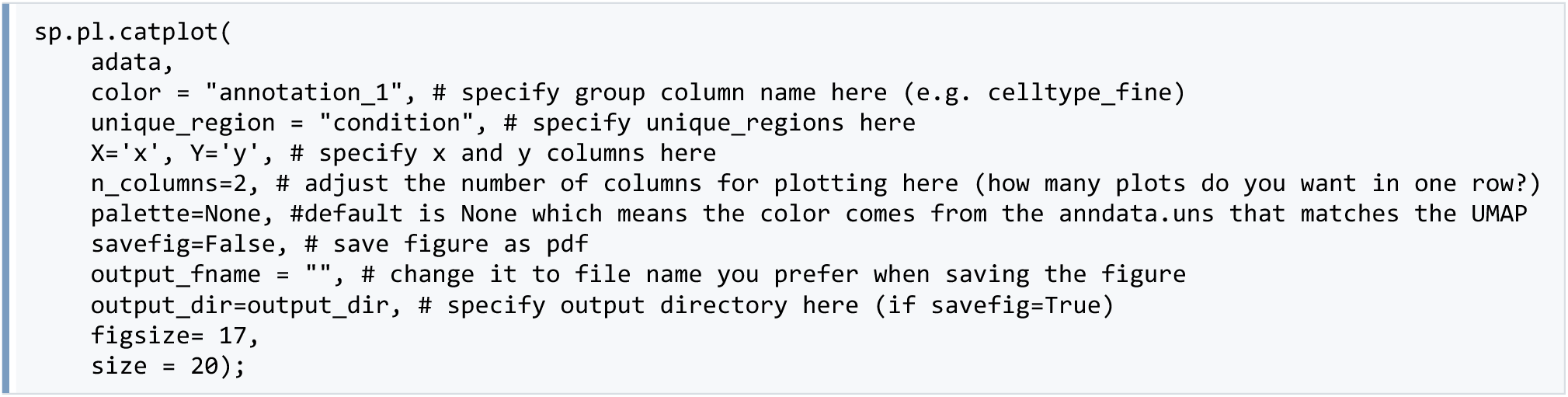

15. Assign clusters for subclustering. Mixed, unannotated, and clusters that are annotated but seem contaminated by other cells should be subclustered. Here, the “Unknown” and “Mixed” clusters should be carried to subclustering, as well as the seemingly contaminated CD4+ T cell cluster. Subclustering can also be used to better differentiate related annotations, such as B cells and germinal center B cells.

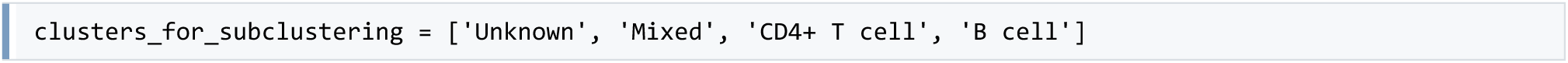

#### 3.5.7 Subclustering of mixed/unclear clusters

16. Perform subclustering to split the clusters defined above into smaller, potentially more coherent, groups. This is especially helpful when mixed clusters appear alongside well-defined clusters.

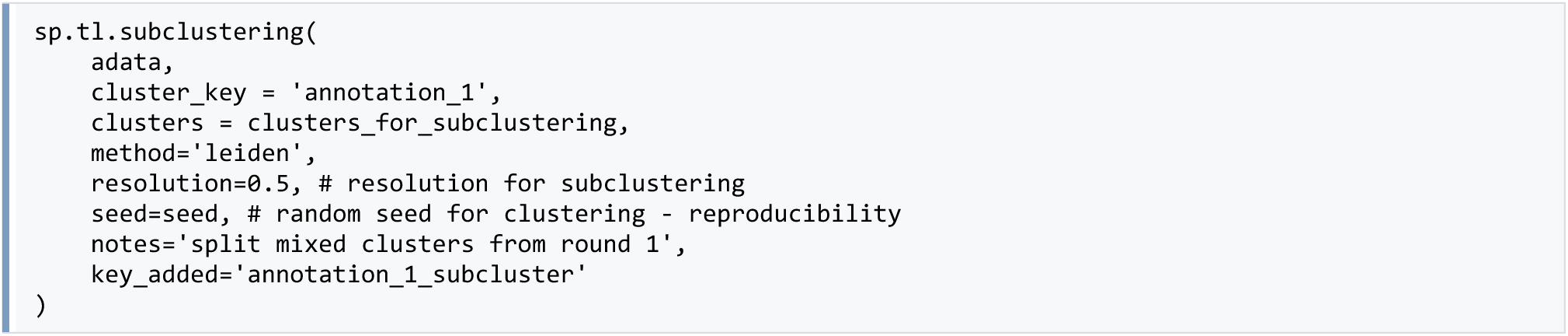

17. Repeat the previously conducted procedure: First, subcluster clusters that are mixed or need refinement using sp.tl.subclustering(). Second, visualize using sp.pl.umap(), sp.pl.extended_dotplot() and sp.pl.patch_QC(). Third, create a (semi-manual) annotation using sp.tl.suggest_annotation() or define the annotation dictionary manually. Fourth, apply the annotation to the AnnData using sp.tl.annotate_clusters(). Finally, inspect the annotations of this round using sp.pl.extended_dotplot() or sp.pl.catplot().

18. Save the AnnData object after each round. Depending on the size and complexity of your dataset, it might be necessary to repeat this procedure multiple times (see Note 33).

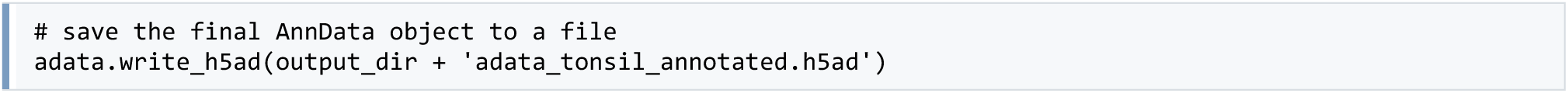

### 3.6 Pre-annotated dataset exploration

In the second part of this chapter, we use the healthy intestine dataset generated by Hickey et al. [26]. With 2.6 million cells across 64 sections of human intestine derived from eight donors, this dataset is much larger than the tonsil dataset. This allows us to demonstrate SPACEc’s spatial analysis functionality on an expert-annotated dataset, including statistical analysis of spatial features on a deeply characterized tissue environment.

#### 3.6.1 Prepare Jupyter notebook

1. Load SPACEc and additional scientific Python libraries for data analysis and visualization. Although SPACEc includes essential statistical and plotting functionalities, users may wish to conduct further statistical analysis or custom plotting. If SPACEc is not yet installed on your machine, follow the instructions in Section 3.1 before continuing here.

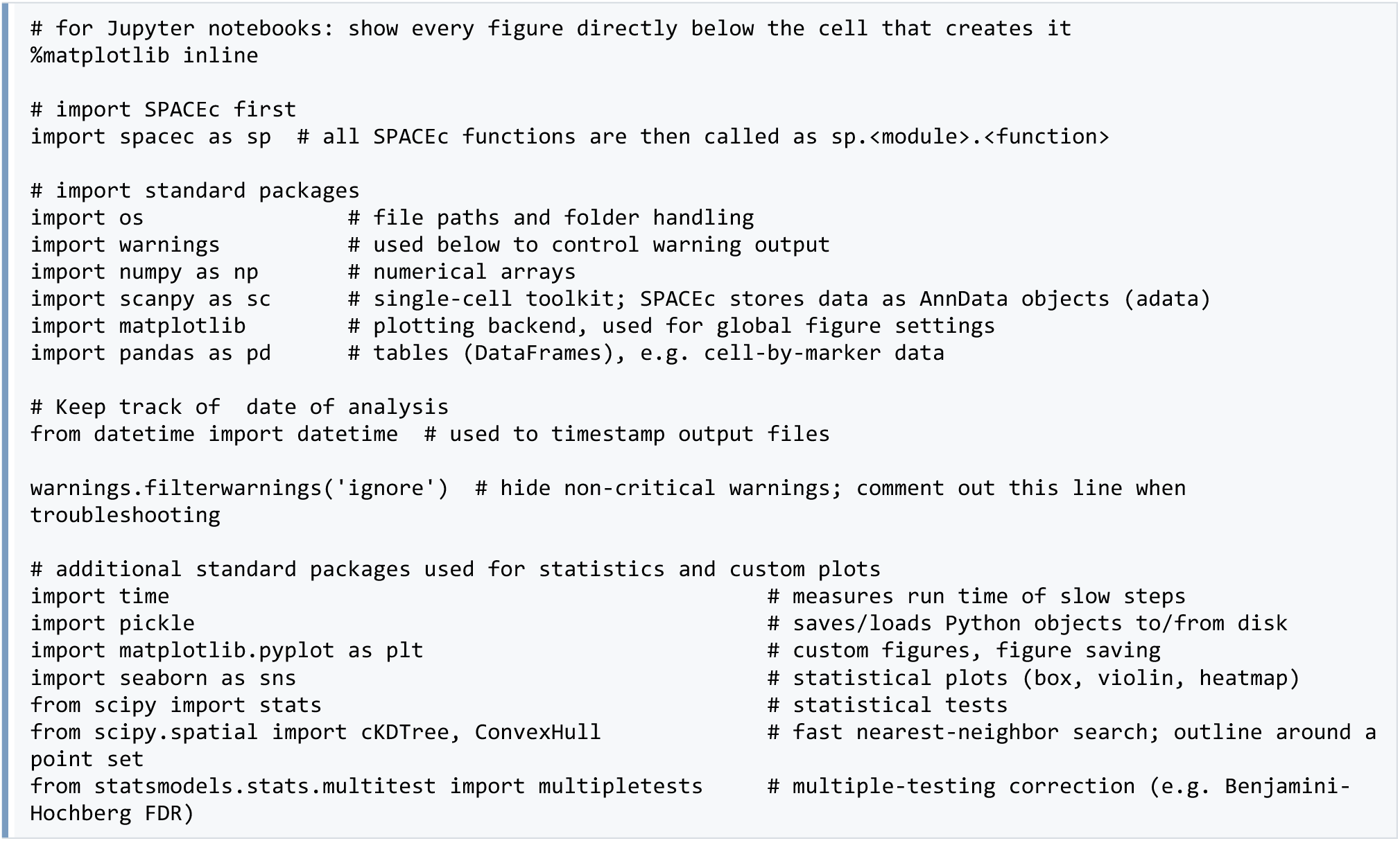

2. Document time and installed SPACEc version.

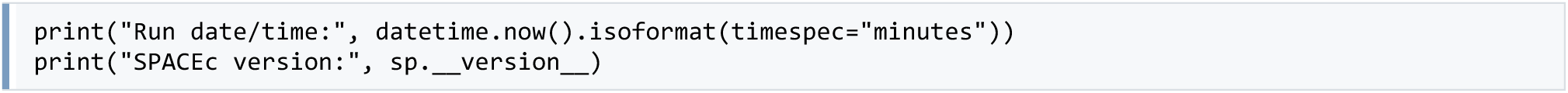

3. Apply a shared style to all subsequent figures to ensure consistent fonts, sizes, and colors. Here, we use the presentation preset (see Note 6).

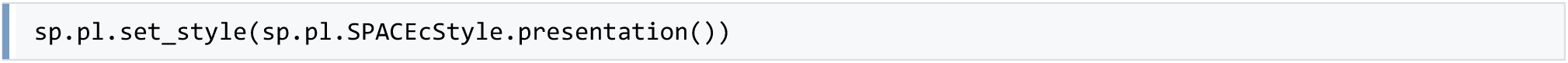

4. Download the preprocessed dataset that already contains annotated cells to reproduce the results shown in the paper [26]. The dataset can be obtained from Dryad [28] and occupies 3 GB when unzipped.

5. Define all major file paths at the beginning of the analysis, including a root_path where the project is located, a data_path to the input data, and an output_directory to save results in.

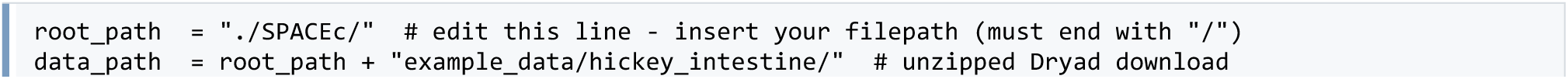
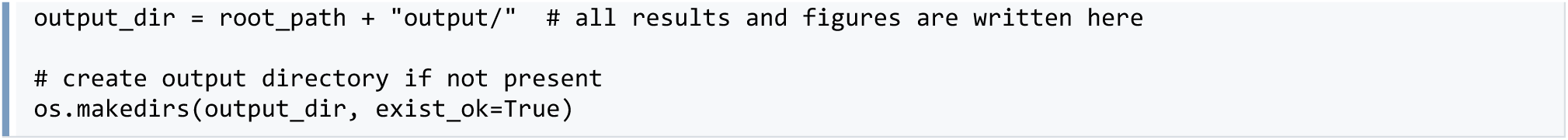

6. Set the number of CPU cores for parallelized functions, the random seed for reproducing probabilistic functions on the same machine, and the pixel size that allows translation of pixels into micrometers (see Note 34).

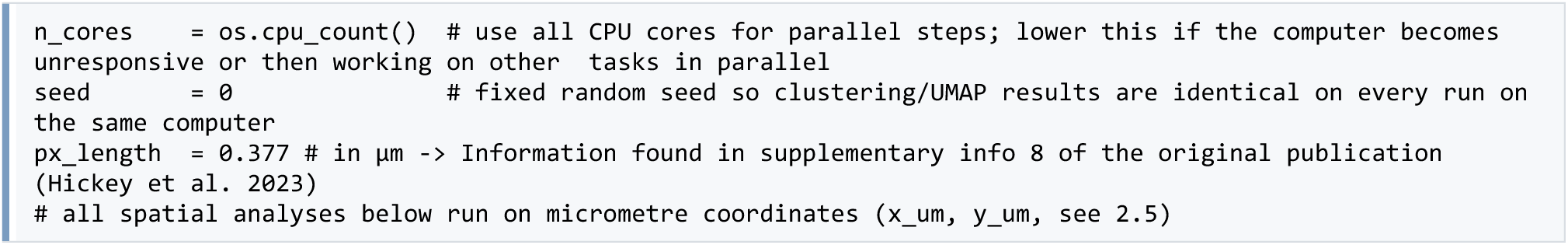

#### 3.6.2 Dataset exploration and preparation

1. Load the cell table and donor metadata. Read the published single-cell table of the CODEX dataset and the table of donor clinical information from disk, and print the columns to get an overview of the dataset. Users should see a list of column names for the cell table and a summary of metadata for donor information.

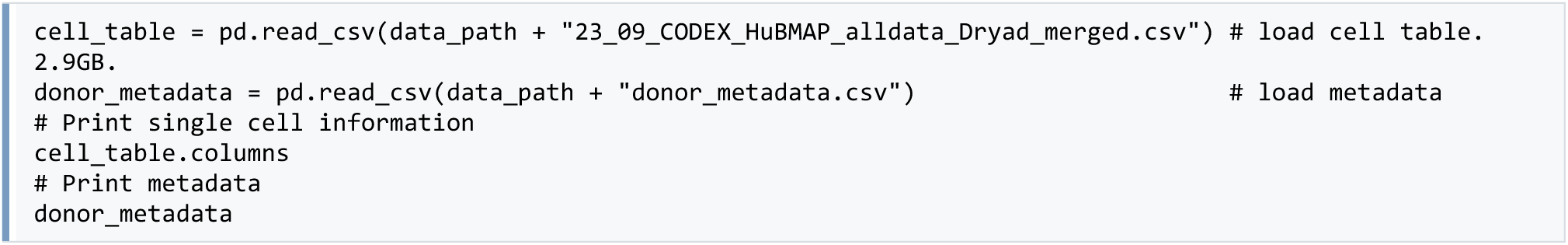

2. Order the marker columns. Before the analysis begins, order columns in a SPACEc-compatible format (see Note 35). Additionally, this step allows the user to remove unwanted columns that might be present in a received table (see Note 36).

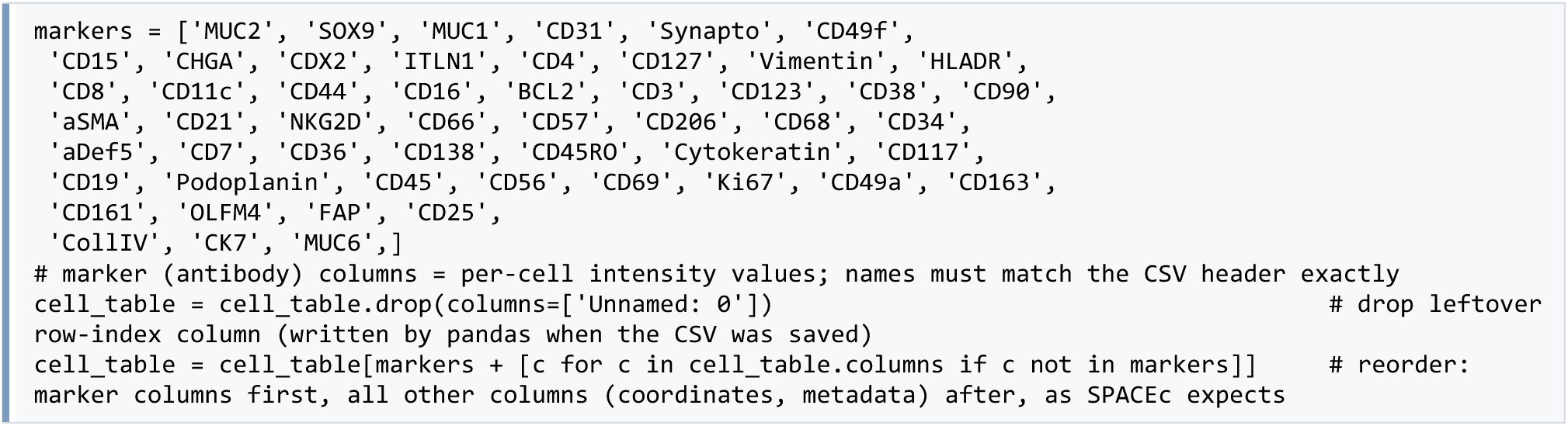

3. Attach donor metadata to every cell. The intestine dataset comes with clinical information for each donor, such as body mass index (BMI) and history of hypertension. To use this information during later analysis, add it to every cell of that donor by merging the tables based on donor ID. After merging the tables, print the column names to verify that the merge was successful.

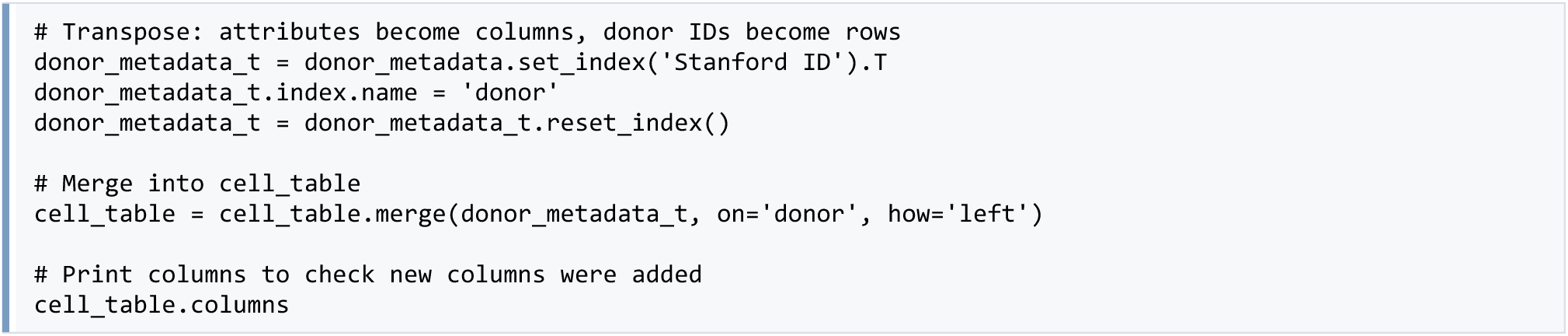

4. Build the AnnData object. SPACEc utilizes AnnData objects that were specifically designed to hold single-cell information [17]. SPACEc’s make_anndata function converts the dataframe. Marker intensities are saved as the expression matrix in adata.X, and all remaining columns are saved as cell metadata.

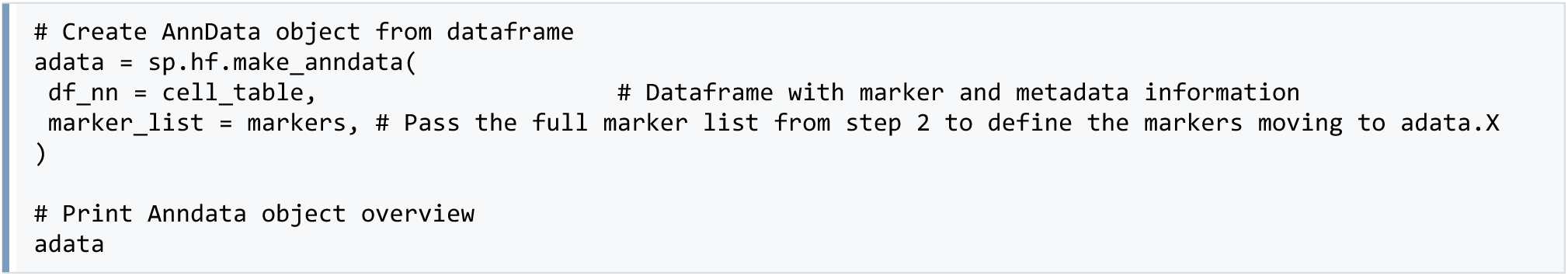

5. Harmonize metadata. To harmonize the provided metadata, order the tissue locations according to anatomical position. Replace tissue abbreviations with full names. Replace spaces from manual annotation with dashes for better machine readability and to avoid later issues when typing. Fix spelling of names. Make sure variables are stored as the correct datatype for the analysis. Convert x and y from pixels to µm for more intuitive plotting (see Note 37).

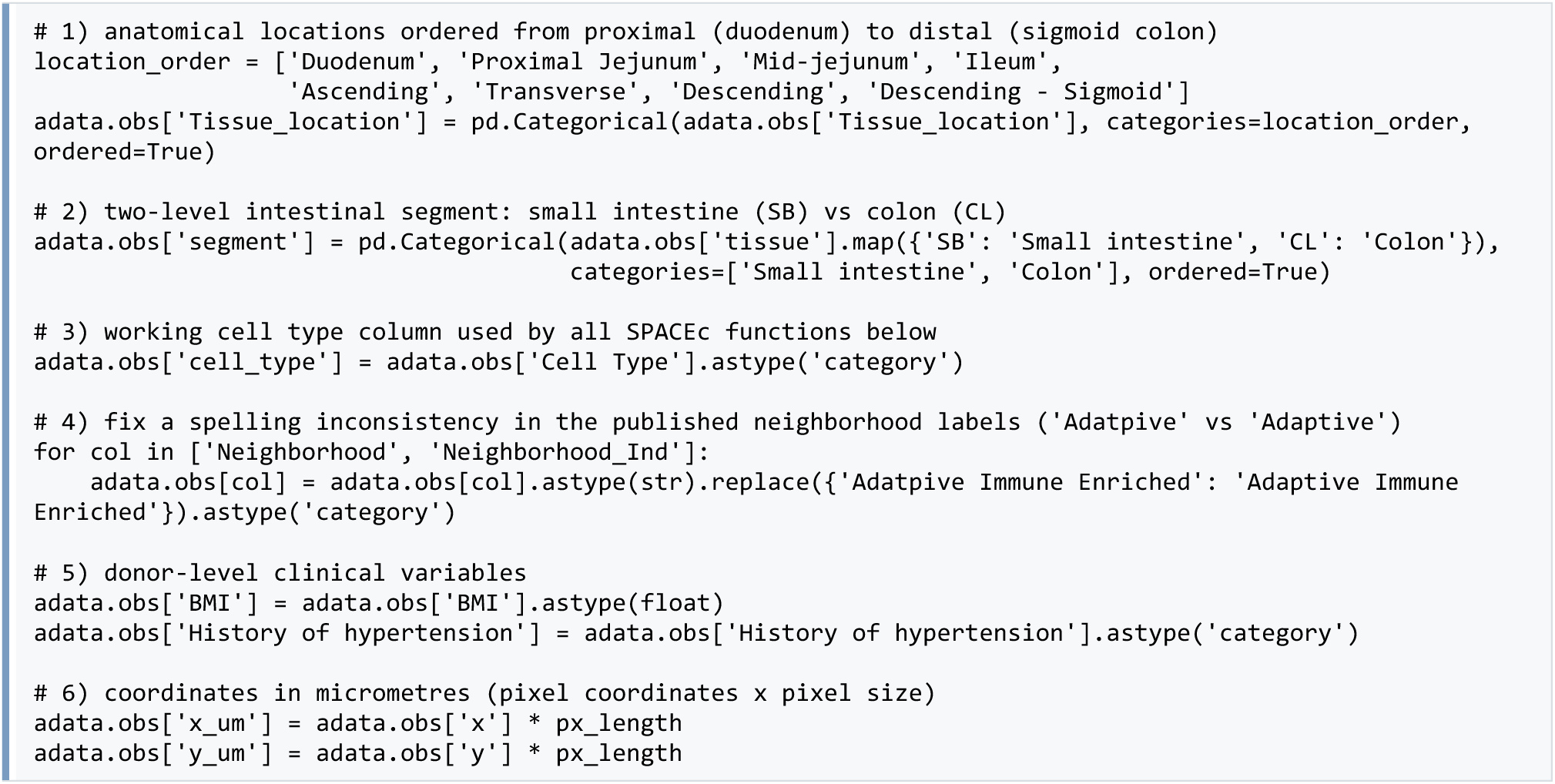

6. Print a contingency table to obtain an overview of the material available for every donor in the study. This summary aids in understanding the study design with respect to biological and technical replicates. Each unique region corresponds to a specific section from a specific tissue region and donor.

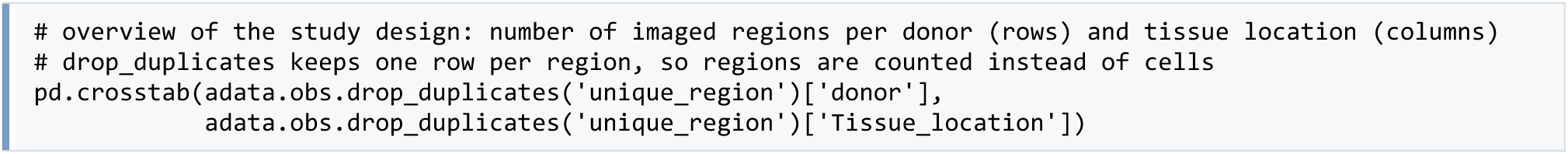

7. Check the marker panel per donor. Before any analysis, check whether every marker was measured in every donor. Markers can be missing because of antibody or material availability, experimental error, panel changes during the study, or miscommunication between operators (see Note 38).

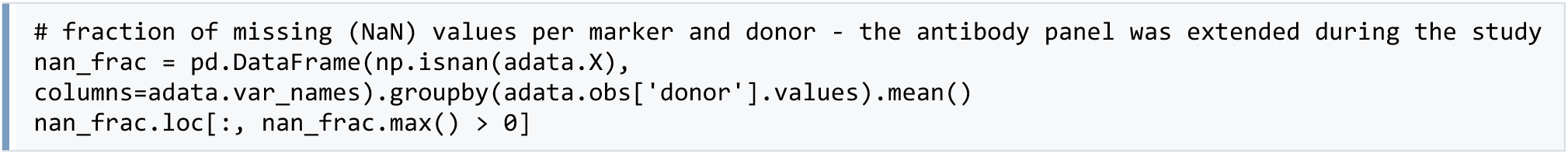

8. Select shared markers for analysis. If additional markers are available, they can be used for additional biological interpretation. Do not delete these columns but keep them in the object and point downstream functions to the shared list for clustering or plotting.

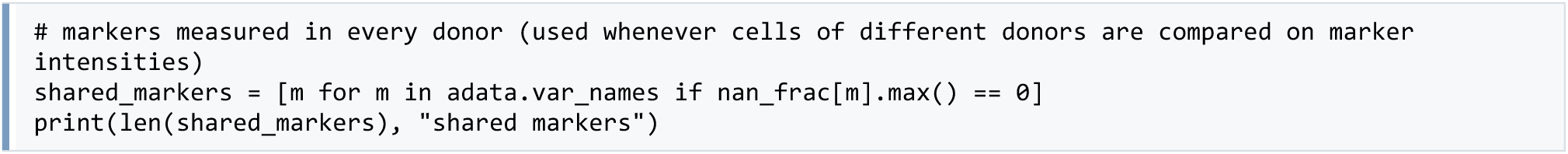

9. Compare the overall normalized marker expression between donors to spot potential outliers early on (see Note 39).

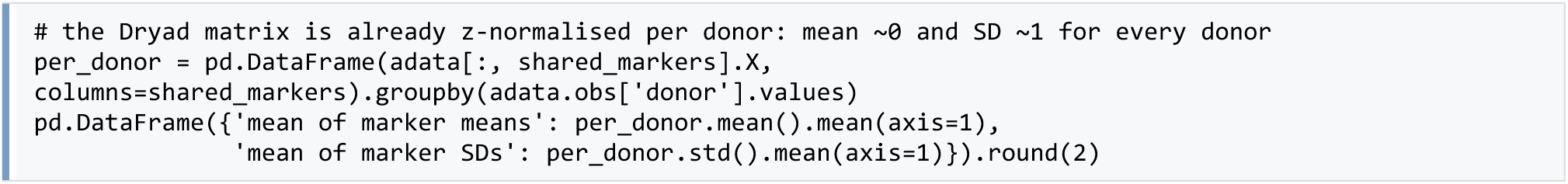

10. Assign a color dictionary for the cell types. Avoid confusion by fixing color palettes early on. Assigned color keys should be stored in the AnnData object to keep them with the attached data in a single dataset.

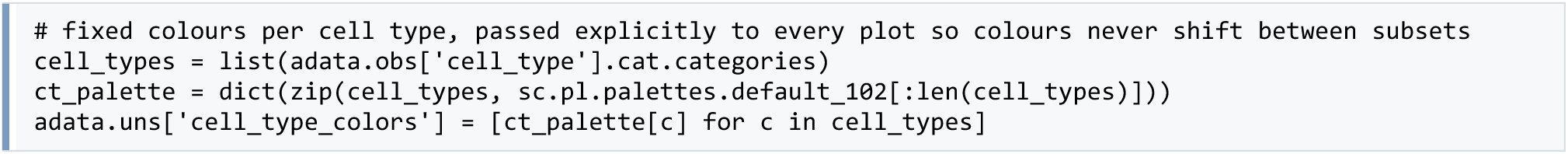

11. Save the AnnData object regularly. Save checkpoints to directly continue at major points of the analysis. This is especially recommended after time-intensive calculations or any major steps, such as the initial construction of the data object.

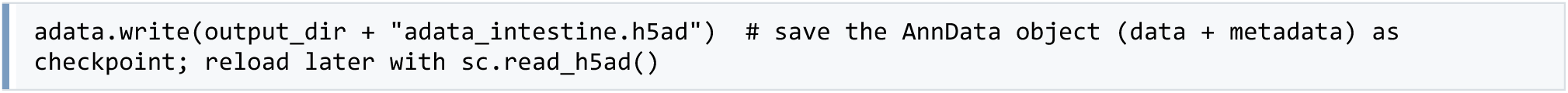

#### 3.6.3 Annotation quality control

1. Visualize marker expression per cell type. Since cell type labels are already assigned, use the extended dot plot to visualize and verify the annotations. For each published cell type, the dot plot displays the mean expression and fraction of positive cells for every marker, confirming that the annotation matches expected profiles (Figure 6A; see Note 40).

**Figure 6.**
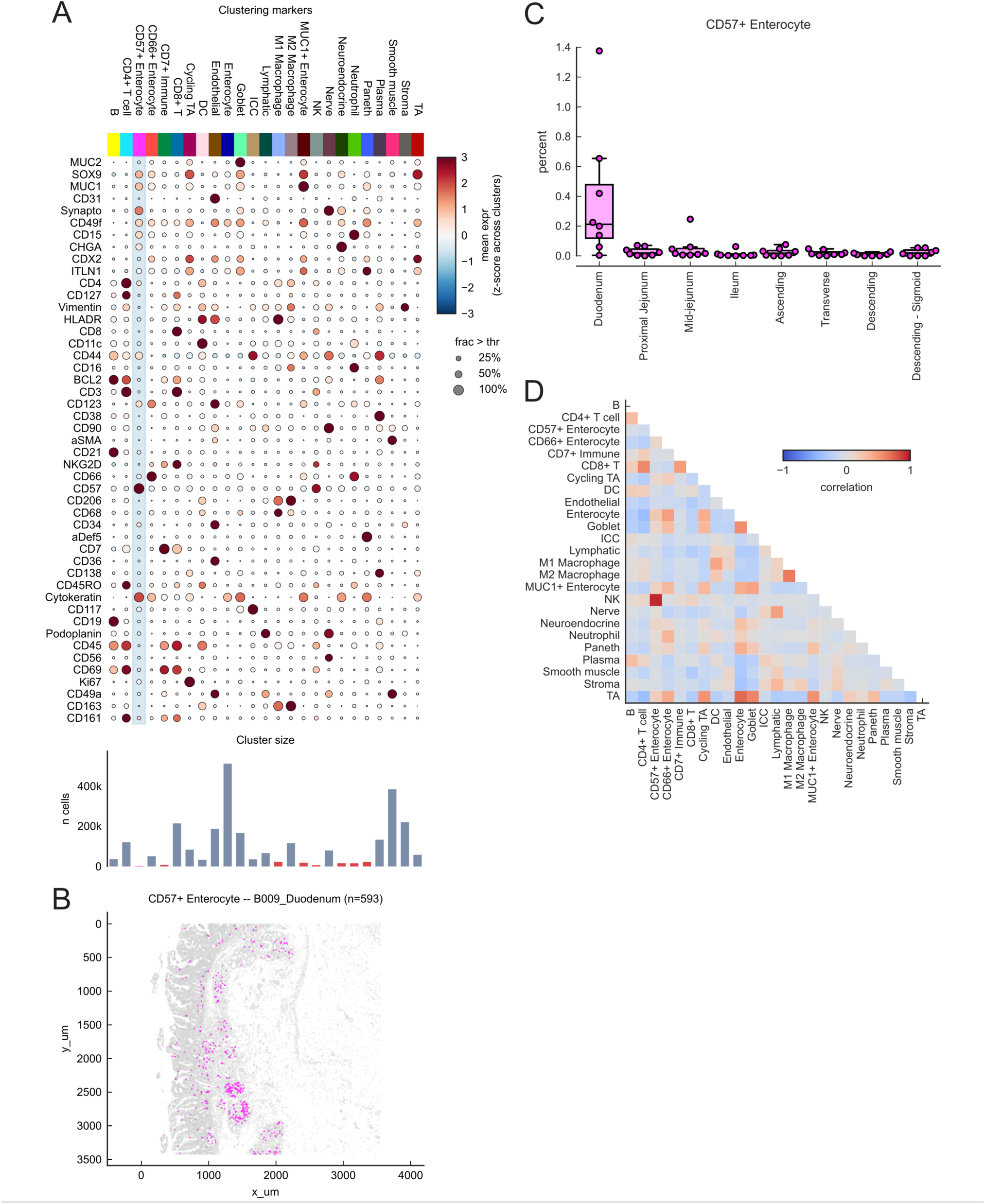
Assessing and visualizing the cell type composition. **A)** Marker expression of the published cell-type annotation. Dot plot of the 47 markers measured in all donors (rows) for each published cell type (columns) of the healthy human intestine CODEX dataset by Hickey et al. [26], comprising 8 donors and 8 locations from duodenum to sigmoid colon. Dot size shows the fraction of cells with a value above 0 in the per-donor z-normalized intensity matrix. Dot color shows the mean marker expression, z-scored across cell types. The bar chart at the bottom gives the number of cells per cell type; red bars mark cell types that make up less than 1% of all cells. CD57+ enterocytes, whose spatial positions are shown in B), are highlighted. **B)** Spatial map of section B009_Duodenum, which is the duodenal section with the most CD57+ enterocytes. CD57+ enterocytes (magenta, n = 593) are plotted on top of all other cells (gray) at their centroid positions in µm. **C)** CD57+ enterocytes are enriched in the duodenum. Percentage of CD57+ enterocytes among all cells for each donor (dots, n = 8 donors) and tissue location, ordered from proximal (duodenum) to distal (descending–sigmoid colon). Boxes show the median and interquartile range, and whiskers extend to 1.5x the interquartile range. **D)** Similarity of cell-type marker profiles. Pearson correlation between the mean expression profiles of all published cell types, calculated over the 47 shared markers. Only the lower triangle is shown. Red = similar profiles, blue = opposing profiles (color scale -1 to 1). The highest correlation is between NK cells and CD57+ enterocytes. High correlations also link TA cells, enterocytes and goblet cells, M1 and M2 macrophages, and CD4+ and CD8+ T cells.

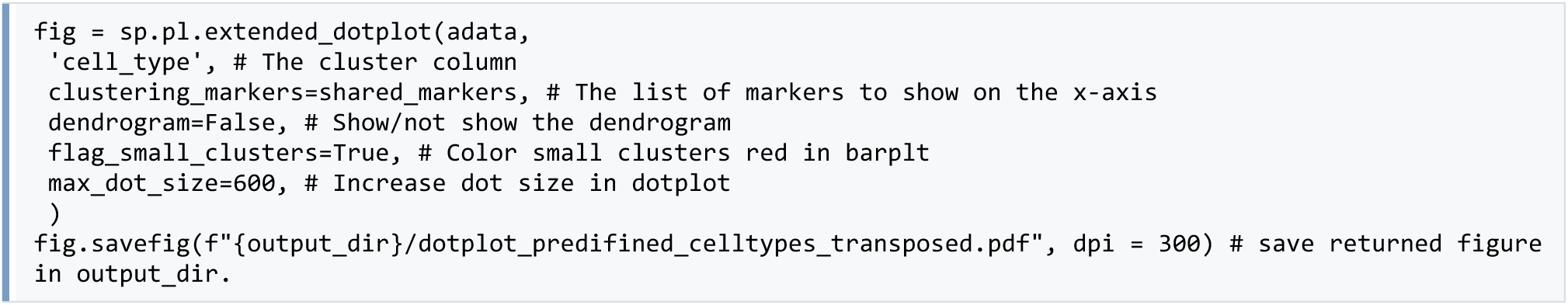

2. Assess the spatial placement of rare cell types. This is especially important for rare cell types, to prove they are not artifacts but true cells. Hickey et al. [26] found a rare population of CD57+ enterocytes that is specifically enriched in duodenal sections. Highlight the rare CD57+ enterocytes in the marker dot plot and map them onto the duodenal section that contains the majority of the population to confirm their identity and location (Figure 6A and B). Plot the percentage of CD57+ enterocytes per tissue location (Figure 6C).

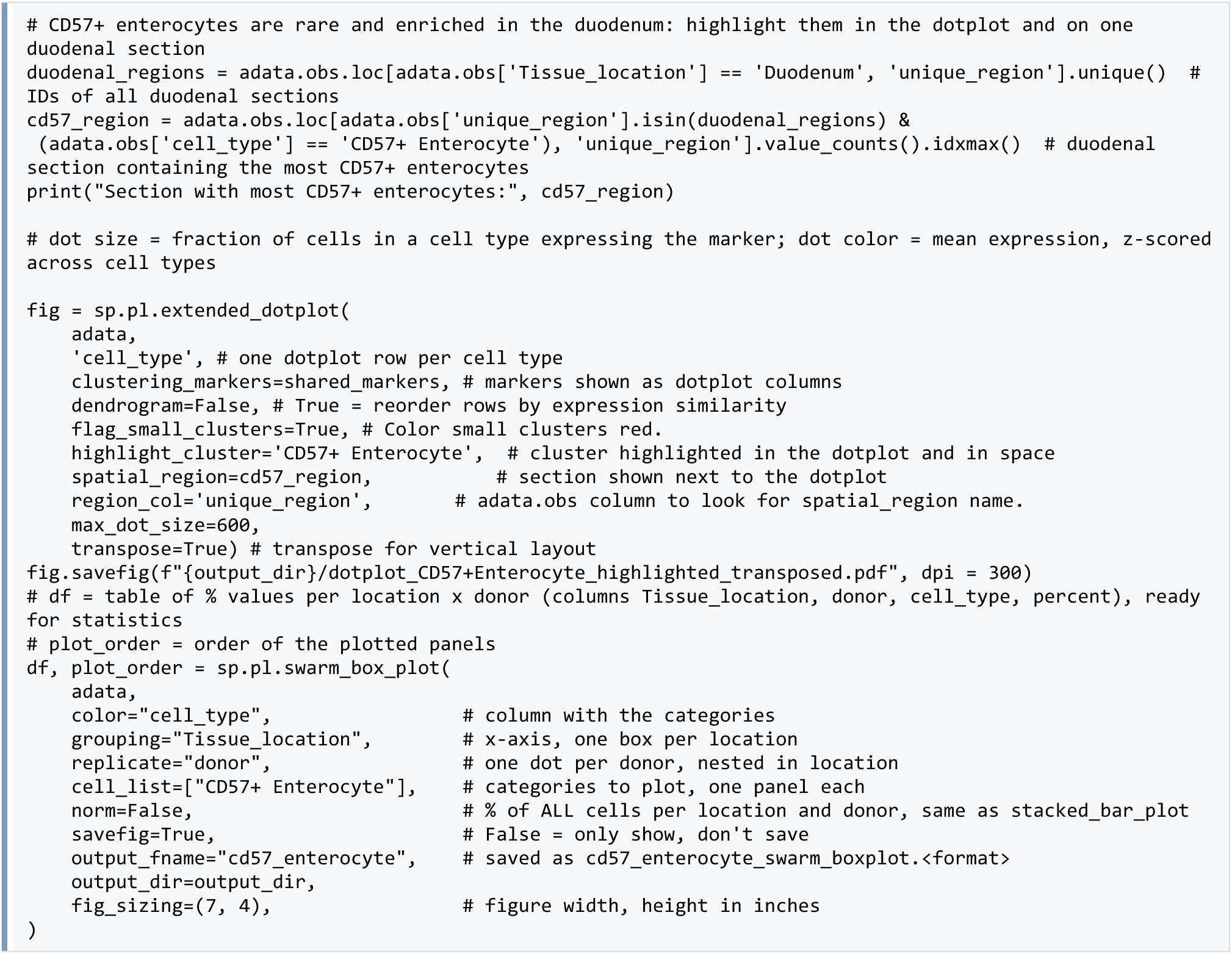

3. sp.pl.swarm_box_plot() outputs a table that is used to run statistics over the plotted frequencies. For this tutorial, conduct a paired Wilcoxon signed-rank test on donor-level values between the duodenum and every other tissue location, followed by Benjamini–Hochberg correction for multiple testing.

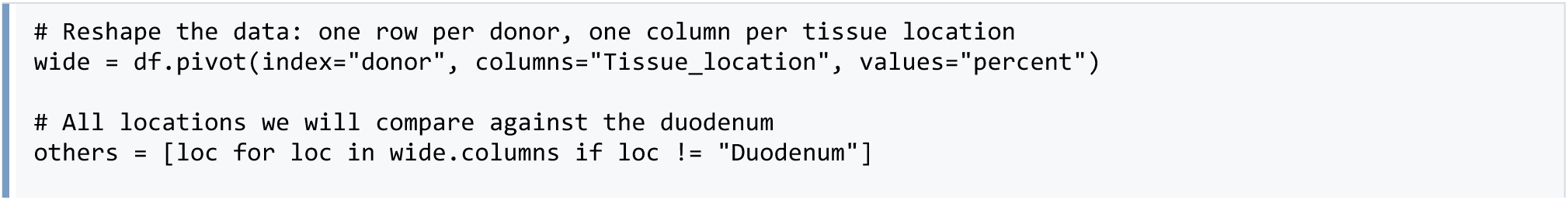
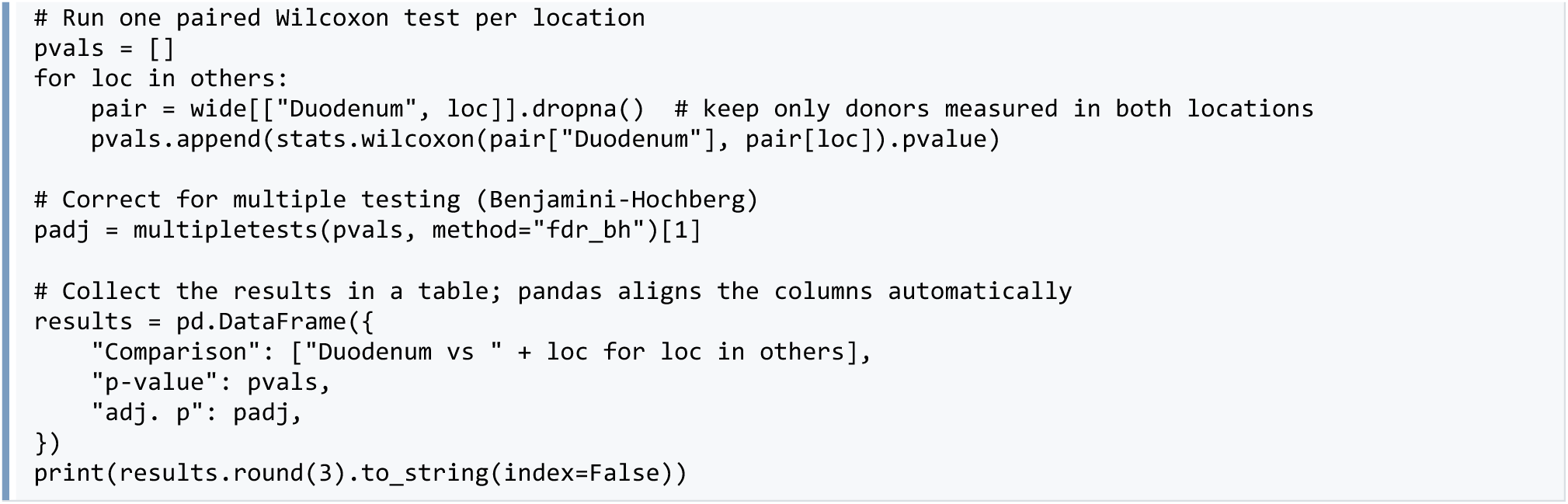

4. Assess cell type distinctness. Calculate the Pearson correlation between the mean expression profiles of all annotated cell types across shared markers (see Note 41). Visualizing the heatmap serves as a quality control step before downstream analyses (Figure 6D; see Note 42).

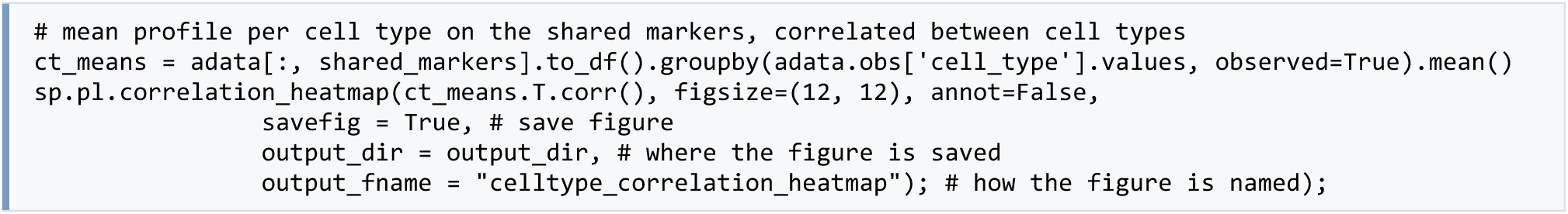

### 3.7 Optional: annotation transfer across donors with STELLAR

#### 3.7.1 Prepare the STELLAR input

STELLAR is a geometric deep learning method that transfers cell-type annotations from a labeled reference to unannotated spatially resolved single-cell data and identifies novel cell types (see Note 43) [27]. Here, we demonstrate its usage by re-annotating parts of the used dataset based on the remaining annotations.

1. Restrict the data to the markers measured in all donors. The markers are already normalized, so no other normalization is necessary.

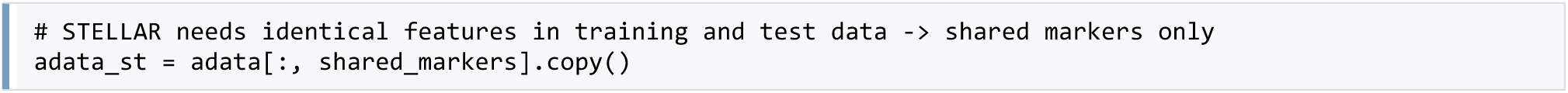

#### 3.7.2 Define training and test donors

2. Define donors B004, B005 and B006 as the annotated training set and all remaining donors as test donors, following the original study [26].

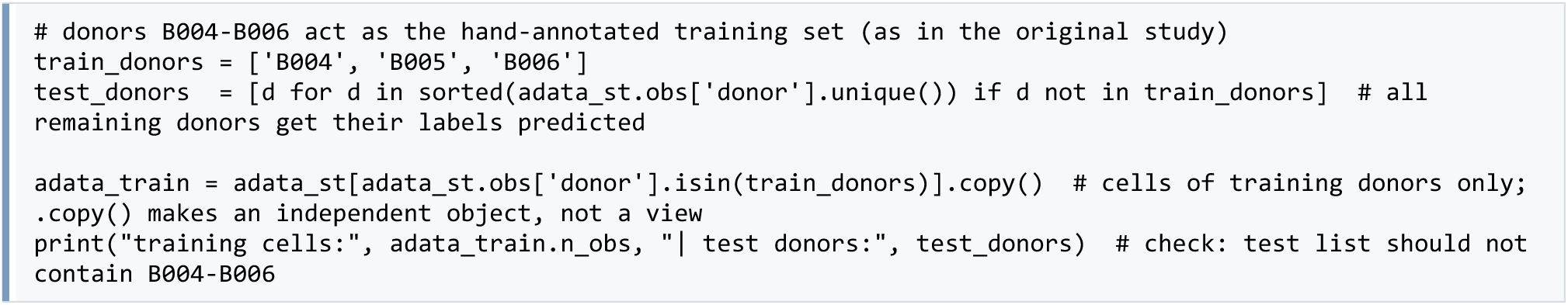

#### 3.7.3 Transfer cell type labels to every test donor

3. Train a separate STELLAR model for every test donor to predict the unlabeled cell types. The model combines marker expression with the spatial neighborhood of each cell (see Note 44).

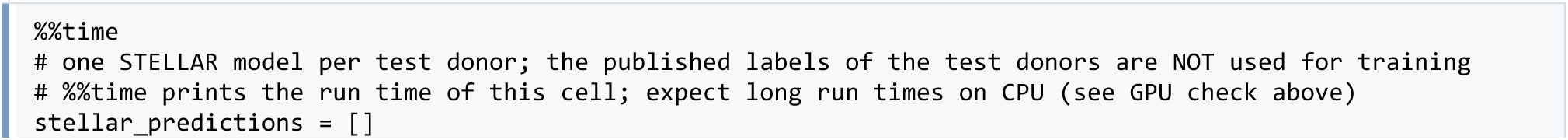
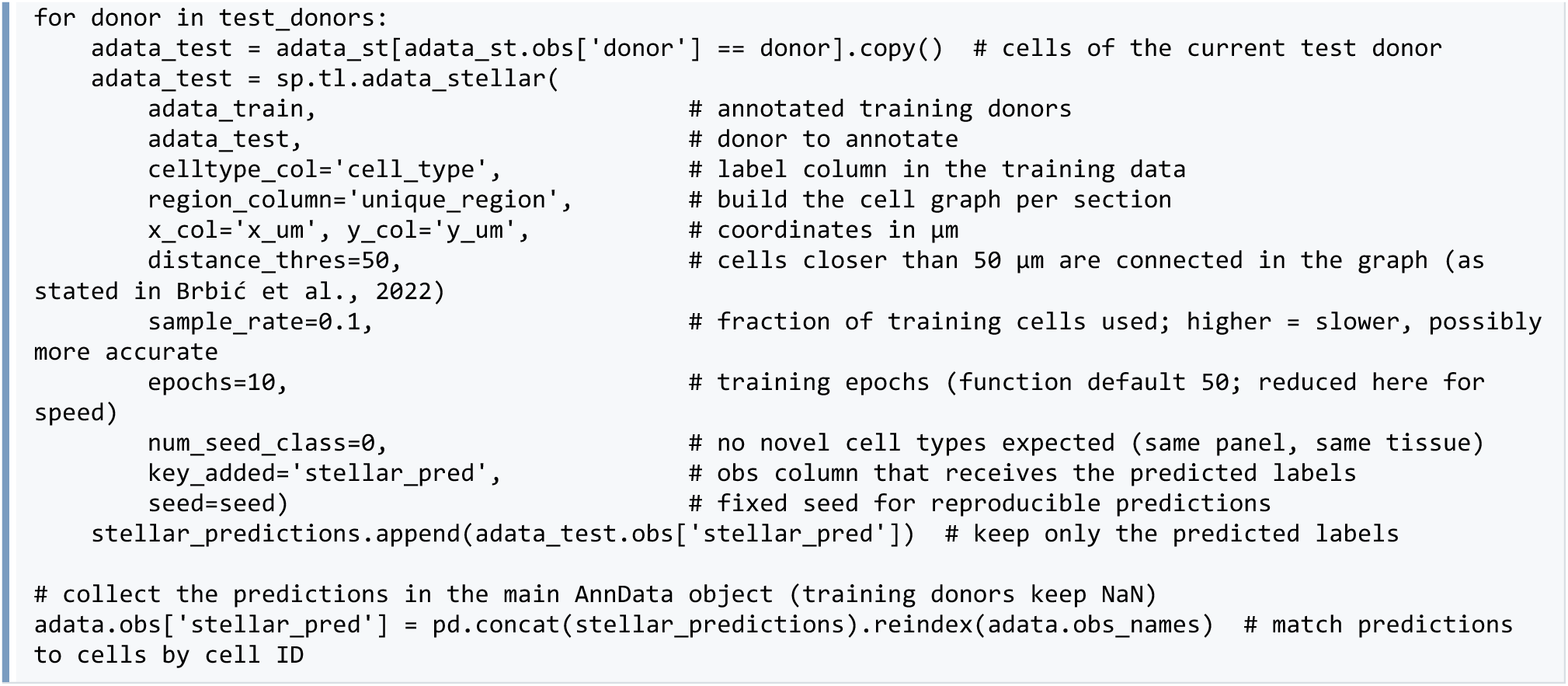

#### 3.7.4 Compare STELLAR predictions with the published annotation

4. After annotation with STELLAR, compare the results with published labels (see Note 45). Compare overall and per-donor agreement, the classification report (Figure 7A) and the confusion matrix (Figure 7B; see Note 46).

**Figure 7.**
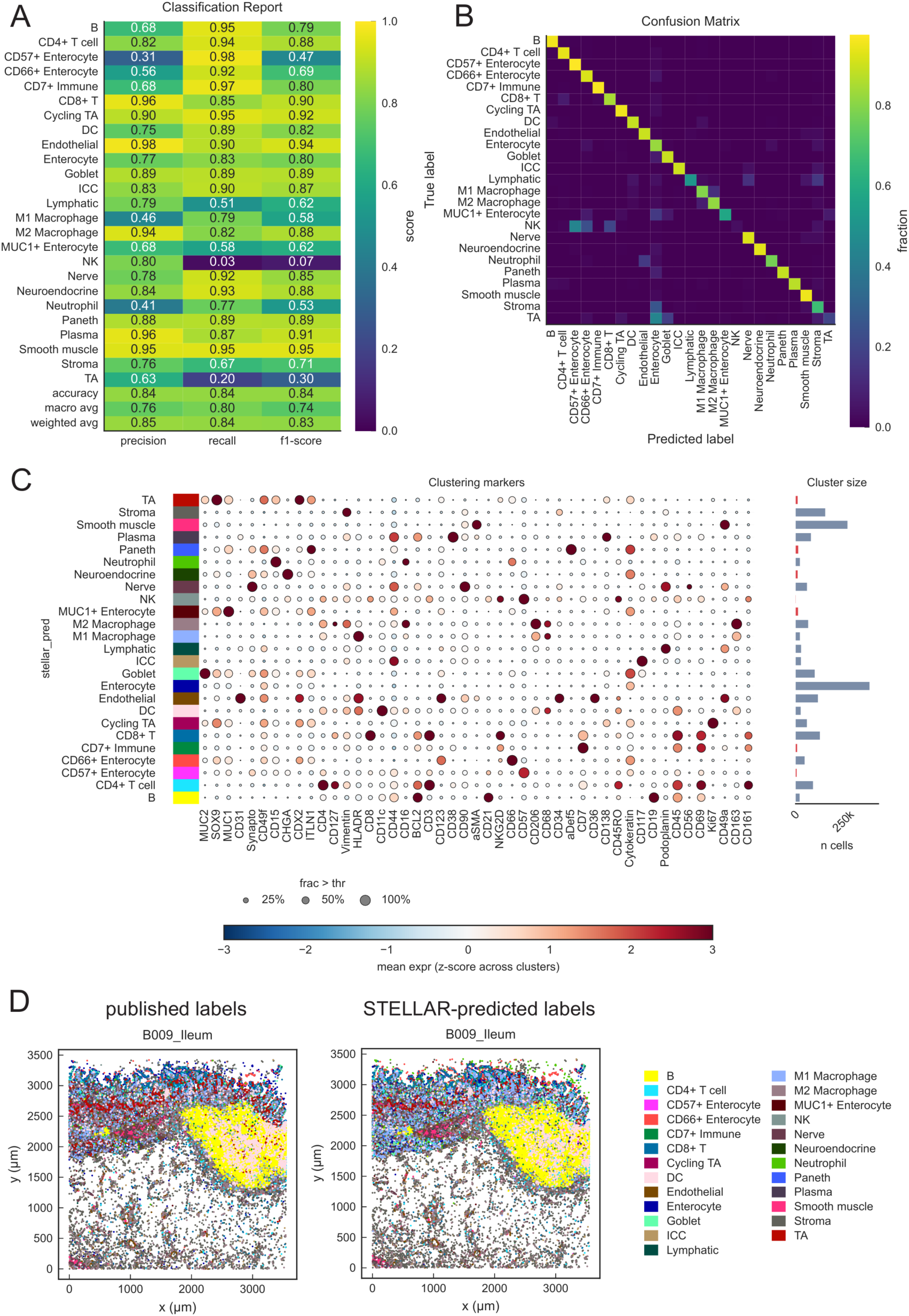
Automatic cell type annotation with STELLAR. **A)** Accuracy of STELLAR label transfer per cell type. STELLAR was trained on the annotated donors B004–B006 and predicted cell types separately for each test donor (B008–B012). It used the 47 shared markers and a cell graph connecting cells within 50 µm (10% of training cells sampled, 10 epochs, no novel classes). Its predictions were compared with the published labels of the test donors. Heatmap of precision (fraction of cells predicted as a type that truly are that type), recall (fraction of true cells of a type that were recovered) and F1 score per cell type, with overall accuracy and macro and weighted averages in the bottom rows (color scale 0–1). Overall accuracy is 0.84. Rare types such as NK cells (recall 0.03) and TA cells (recall 0.20) are recovered poorly. **B)** Confusion between published and STELLAR-predicted cell types. Confusion matrix of the test donors (B008–B012), with published labels as rows and STELLAR predictions as columns. Each row is normalized to 1, so the diagonal shows the recall of each cell type and off-diagonal values show which types a cell type is mistaken for. Examples are NK cells predicted as CD57+ enterocytes (0.44), CD66+ enterocytes (0.23) or CD8+ T cells (0.20), and TA cells predicted as enterocytes (0.44). **C)** Marker expression of STELLAR-predicted cell types. Dot plot of the 47 shared markers for cells of the test donors (B008–B012), grouped by their STELLAR-predicted cell type. Dot size shows the fraction of cells in a cell type with a value above 0 in the per-donor z-normalized intensity matrix. Dot color shows the mean marker expression, z-scored across cell types (color scale -3 to 3). The bar chart on the right gives the number of cells per cell type; red bars mark cell types that make up less than 1% of all cells. **D)** Left: Published (left) and STELLAR-predicted (right) cell-type labels in an example section. Cell centroids of section B009_Ileum (the test-donor section with the most cells), colored by cell-type annotation. Coordinates are in µm.

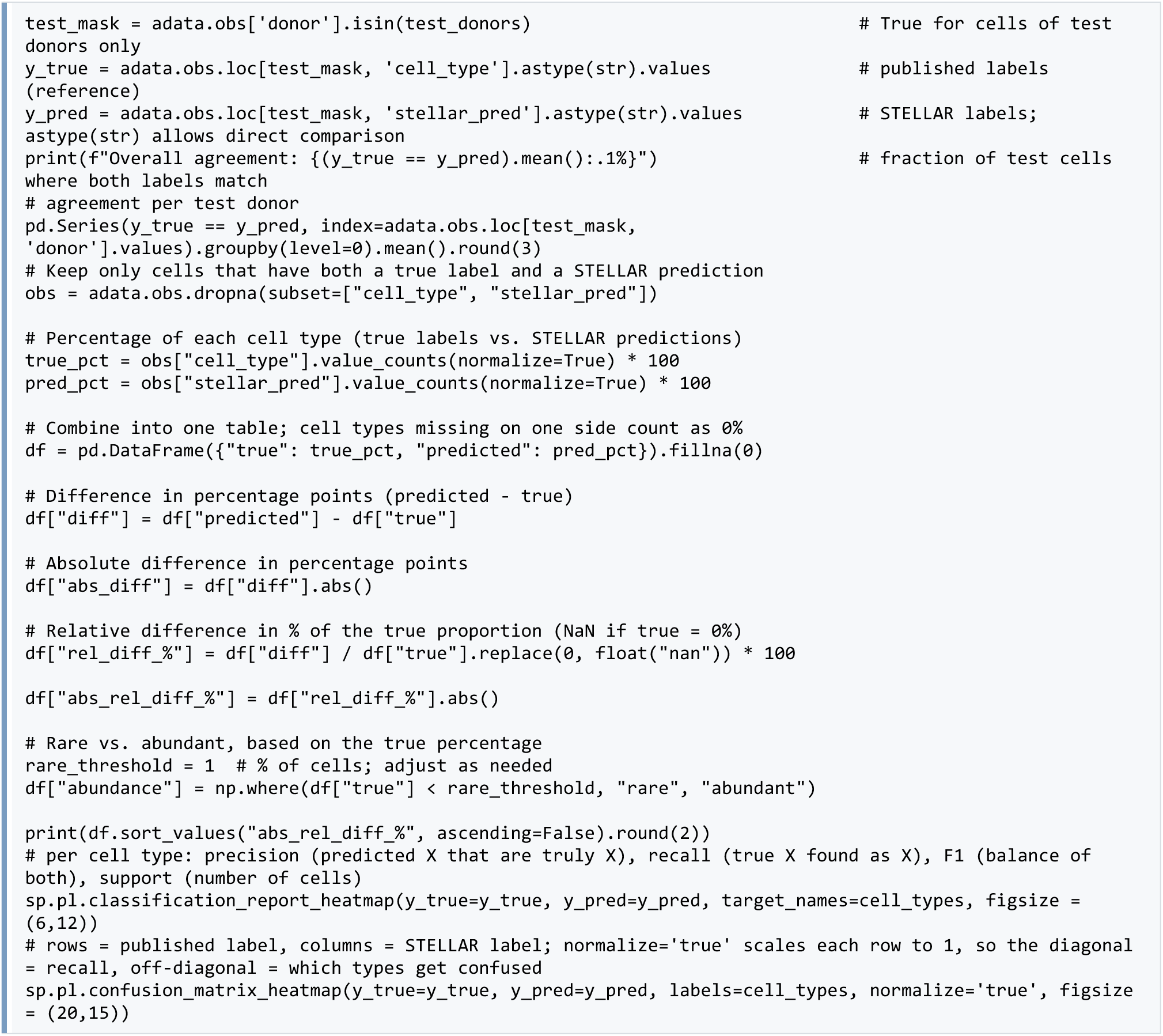

#### 3.7.5 Marker profiles of STELLAR-predicted cell types

5. Display the marker expression of predicted cell types to verify that the transferred labels have the expected protein profiles (Figure 7C).

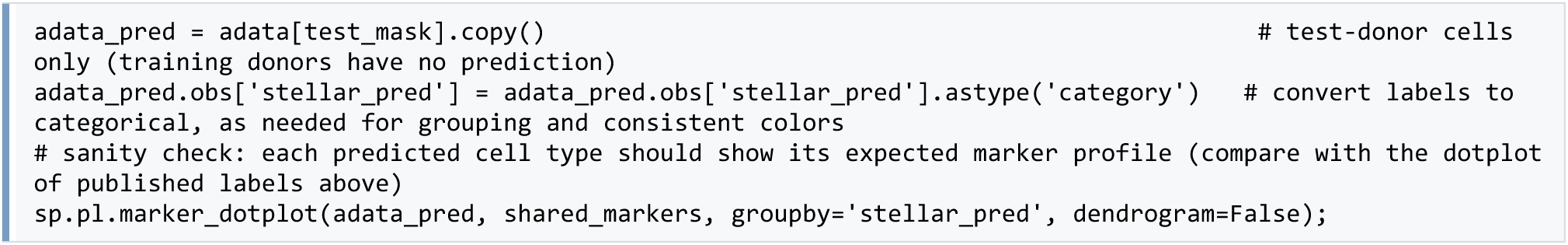

#### 3.7.6 Published vs predicted labels in space

6. Always analyze assigned labels in their spatial context. Here one tissue section is colored as an example by the published and by the predicted cell types to compare both annotations in their spatial context (Figure 7D).

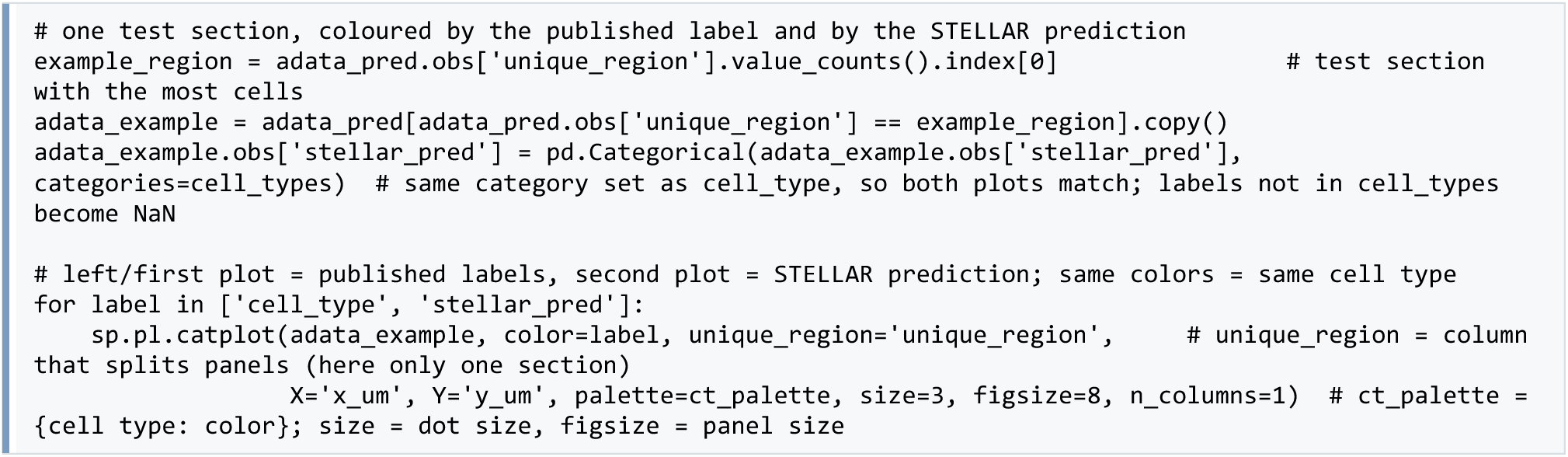

### 3.8 Spatial analysis

#### 3.8.1 Cell type composition along the intestine

1. Inspect the cell type composition along the intestine. With all annotations in place, spatial analysis starts. Consider the decision chart in Figure 8A to decide which SPACEc analysis module should be used (see Note 47).

**Figure 8.**
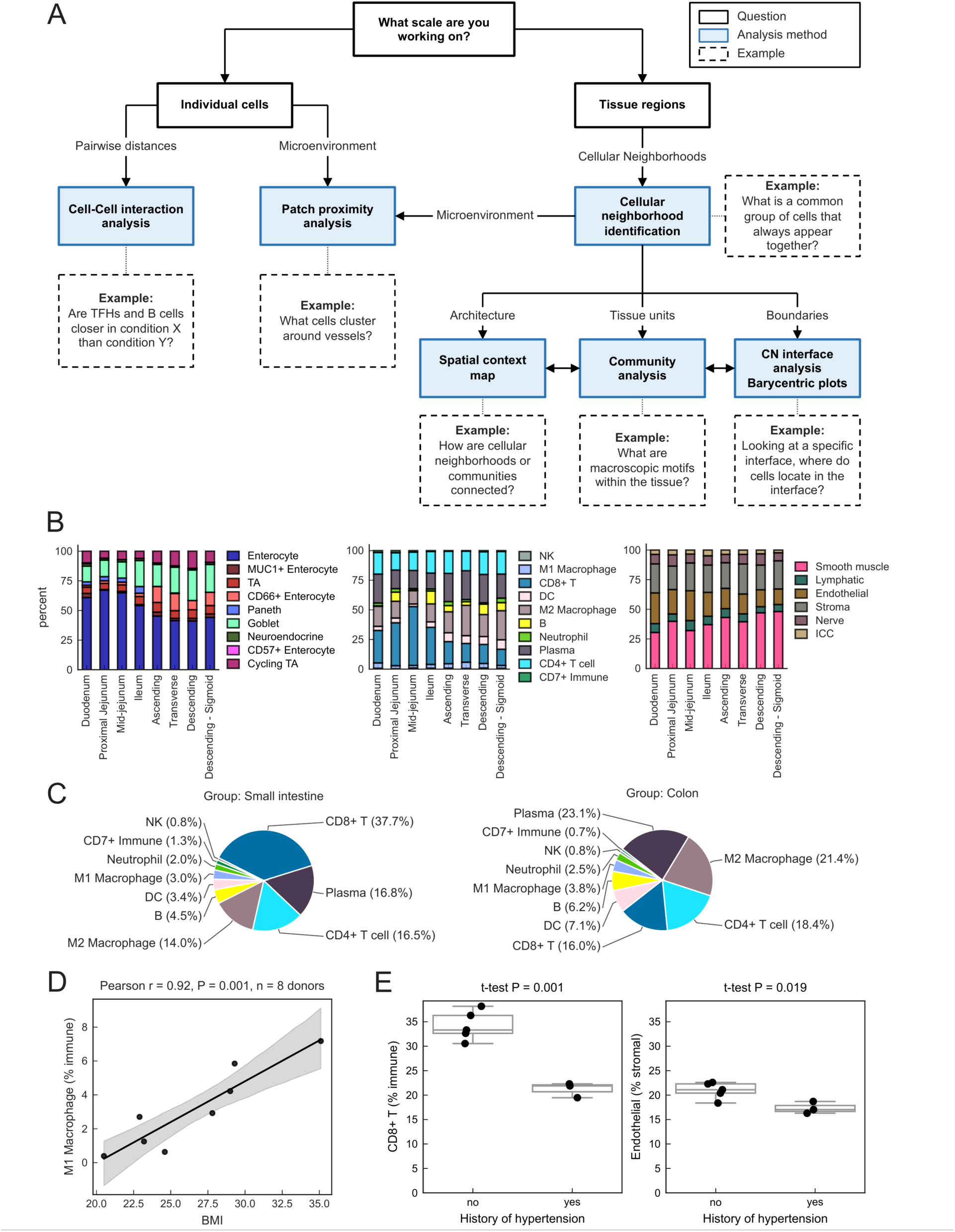
Outlining spatial analysis and summary statistics. **A)** Decision map outlining SPACEc analysis options. SPACEc provides several spatial analysis strategies to accomplish different analysis tasks. The decision map illustrates which research questions are supported by specific analysis avenues. **B)** Proportion of each cell type relative to the total amount of cells in its compartment, sorted along the gut axis (duodenum → descending–sigmoid-colon), averaged over all donors and sections; values are normalized per compartment so that variability in compartment size does not influence the stacked bars (each sum = 100%). Left: Proportion of each epithelial cell type relative to total epithelial cells Middle: Proportion of immune cell types as a fraction of total immune cells. Right: Proportion of stromal cell types as a fraction of total stromal cells. In each panel, bars are ordered proximally to distally, summed across all donors and sections, and reflect intrinsic cellular composition independent of sectional area. **C)** Immune composition of small intestine and colon. Pie charts of the share of each immune cell type among all immune cells in the small intestine (left; duodenum to ileum) and the colon (right; ascending to sigmoid colon), pooled across all donors and sections. Labels give the percentage of each slice. **D)** M1 macrophage frequency correlates with donor BMI. Percentage of M1 macrophages among all immune cells per donor (pooled over all sections and locations) plotted against donor BMI. Each dot is one donor (n = 8). The line shows a linear regression fit with its 95% confidence interval (gray band). Pearson r = 0.92, P = 0.001. **E)** CD8+ T-cell and endothelial-cell frequencies by history of hypertension. Left: CD8+ T cells as a percentage of immune cells. Right: endothelial cells as a percentage of stromal cells. Each dot is one donor without (no, n = 5) or with (yes, n = 3) a history of hypertension. Per donor, cell-type percentages were calculated within the compartment and pooled over all sections and tissue locations of that donor. Boxes show the median and interquartile range. P values are from two-sided Student’s t-tests on donor values (CD8+ T, P = 0.001; endothelial, P = 0.019).

2. Plot spatial maps of a proximal and a distal section using the sp.pl.catplot() function (Example: Figure 5B). Plot the cell types of a duodenal and a sigmoid colon section from the same donor at their tissue positions (see Note 48).

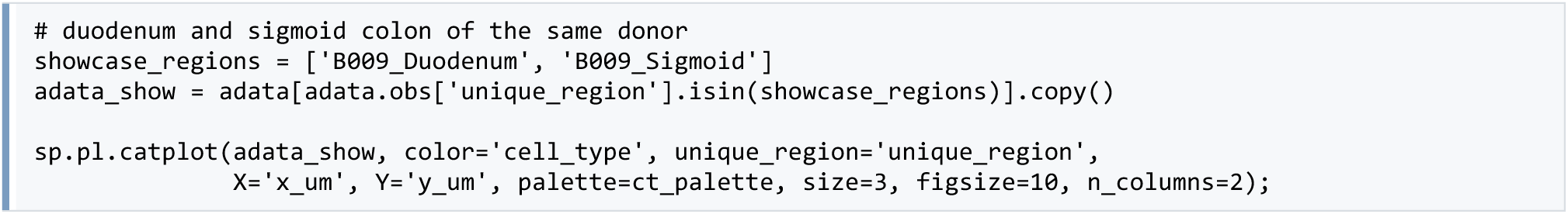

3. Visualize the percentage of each cell type per anatomical location with the sp.pl.stacked_bar_plot() function to generate a quick overview of the compartments (Figure 8B).

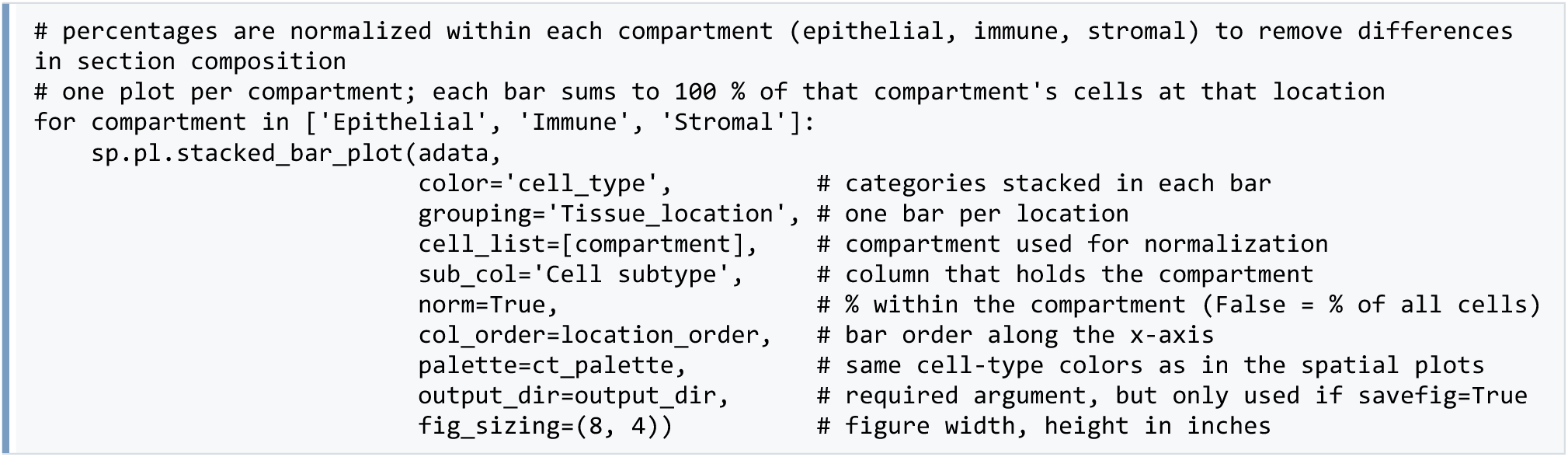

4. Show the immune composition of the small intestine compared to the colon. As alternative to the stacked bar chart, compare the relative frequencies of immune cell types in the small intestine and the colon as pie charts (Figure 8C).

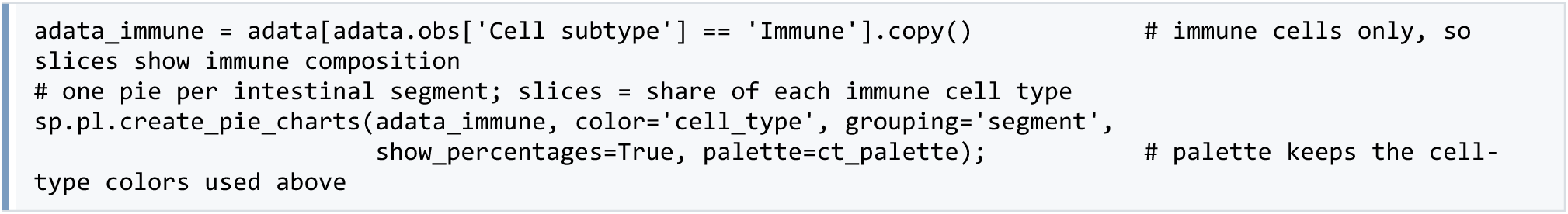

5. Restrict the analysis to the muscularis externa to analyze its stromal composition. Compare the stromal composition between locations within the muscularis externa only, to test whether differences persist when the same tissue layer is considered.

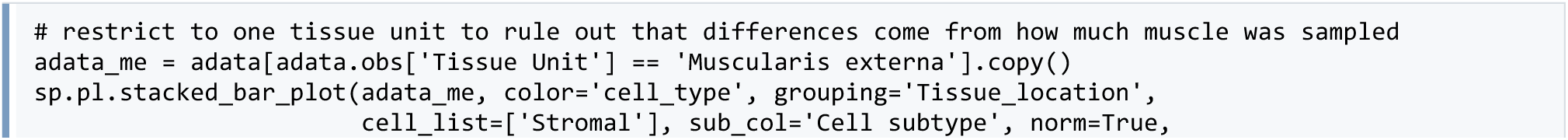
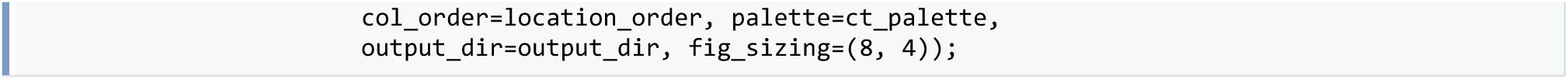

6. Link cell type frequencies to donor clinical data. Storing cells and metadata in one object enables easy extraction of a table for detailed analysis. Hickey et al. [26] linked clinical metadata to cell frequencies: donor-level frequencies of M1 macrophages, CD8+ T cells and endothelial cells correlate with BMI or differ by hypertension history. Extract per-donor percentages of these cell types together with BMI and hypertension label, and print a summary table.

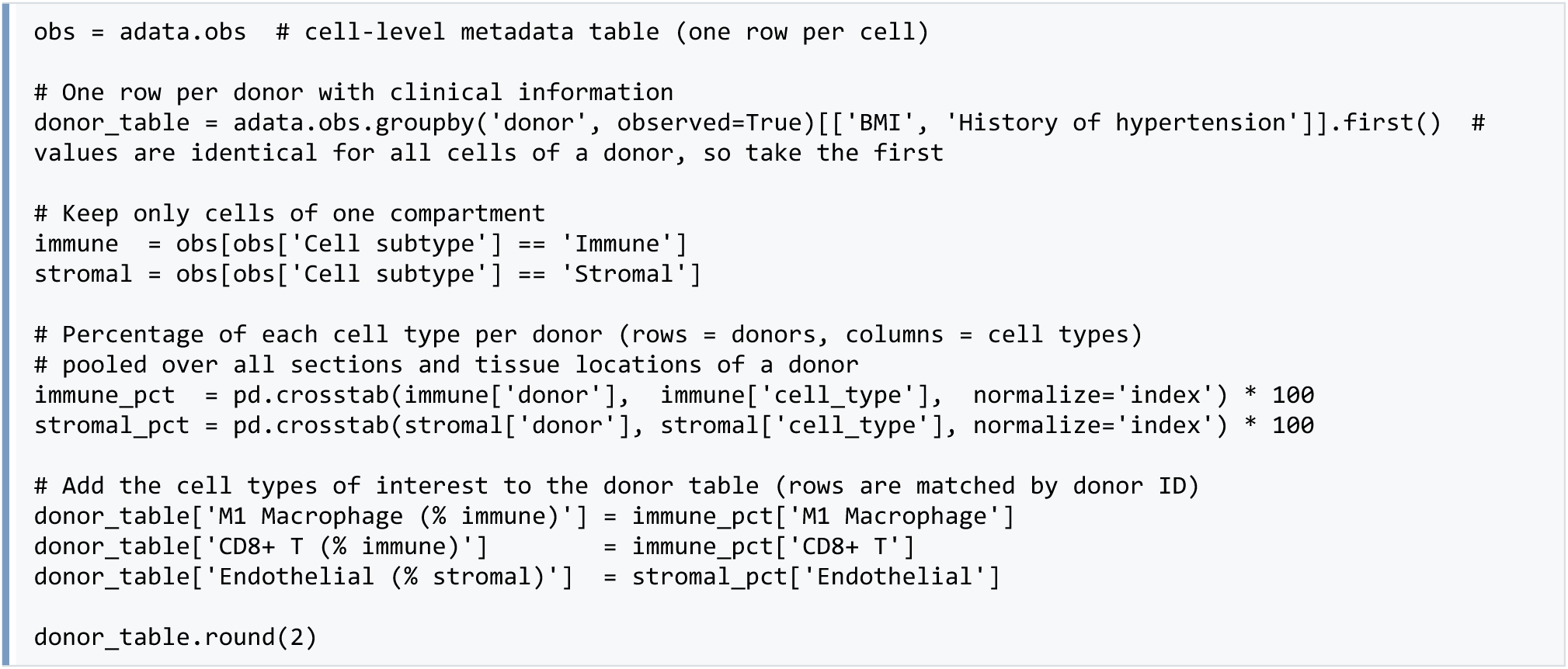

7. Use the resulting table to calculate statistics that reproduce the original findings, including the positive correlation between BMI and M1 macrophage content (Figure 8D) or the influence of hypertension on CD8+ T cell and endothelial cell content (Figure 8E).

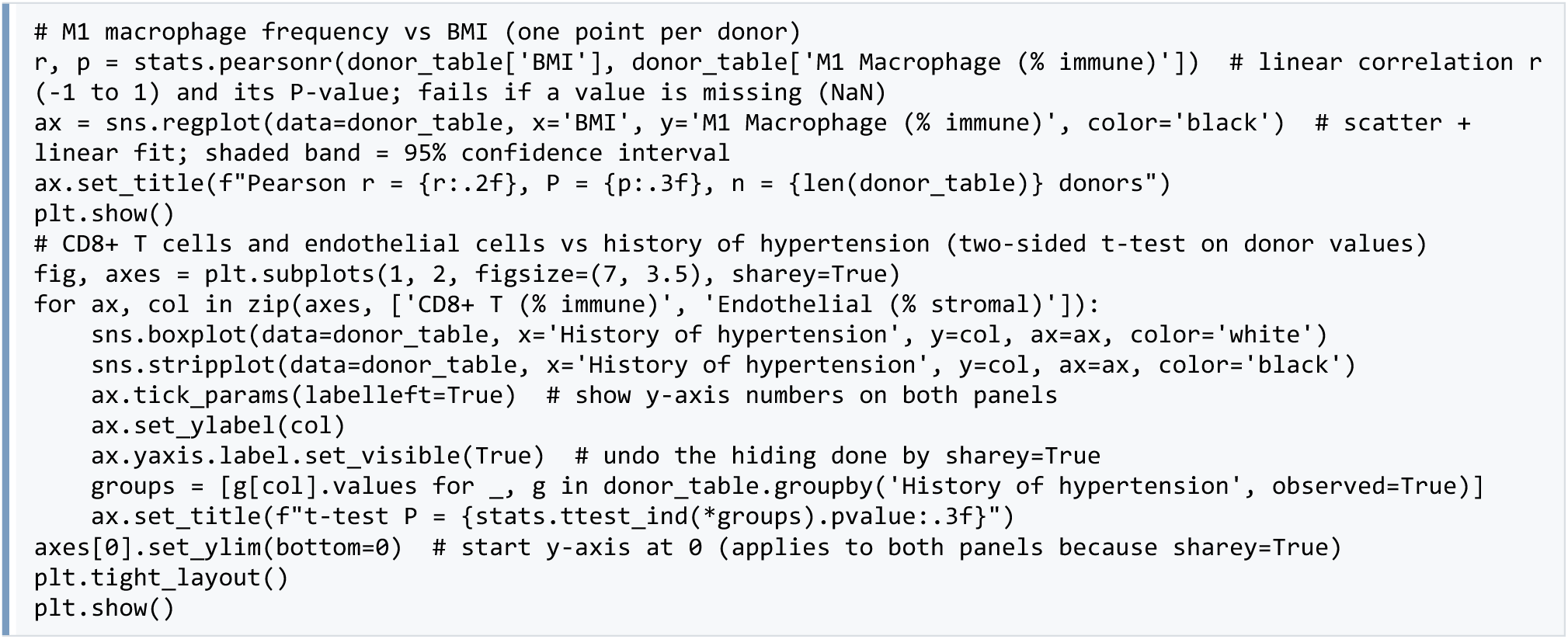

#### 3.8.2 Cellular neighborhoods

CNs are functional tissue compartments identified by clustering each cell with its *k* nearest neighbors into *n* user-defined groups to define local cell-type composition and density [32] (Figure 9A; see Note 49).

**Figure 9.**
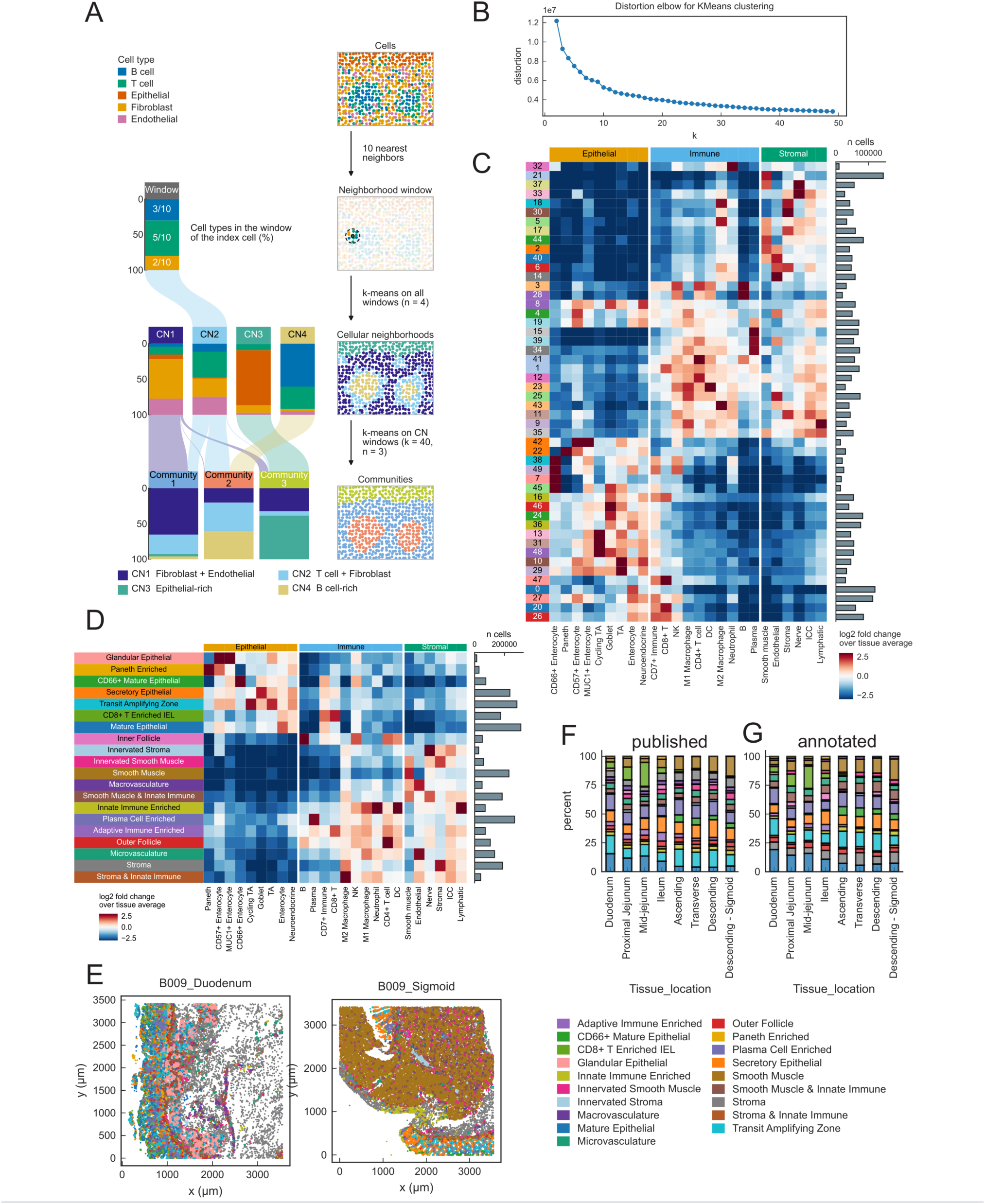
Cellular neighborhood identification and annotation. **A)** Schematic of cellular neighborhood and community detection. Illustration on synthetic tissue with five cell types. Cells colored by cell type. For every index cell, a window of its 10 nearest neighbors (dashed circle) is summarized as a cell-type composition vector (bar, here 3/10 B cells, 5/10 T cells, 2/10 fibroblasts). k-means clustering of all window vectors (n = 4) gives cellular neighborhoods (CN1–CN4). Bars show the mean cell-type composition of each CN. Repeating the procedure on larger windows of 40 nearest cells counted on CN labels and clustering them (n = 3) yields communities. Bars show the mean CN composition of each community, and the bands link CNs to the communities they contribute to. **B)** Choosing the number of cellular neighborhoods. For each cell of donor B009 (all eight locations), the cell-type composition of a window of the 10 nearest cells was calculated within its section. These windows were clustered by k-means for 2 to 49 clusters. Distortion (sum of squared distances of windows to their cluster center) is plotted against the number of clusters. **C)** Cell-type enrichment in 50 neighborhood clusters. The cell-type compositions of windows of the 10 nearest cells (all donors and sections) were over-clustered by k-means into 50 clusters (rows, IDs 0–49). Columns are cell types, grouped into epithelial, immune and stromal compartments. Color shows the log2 fold change of each category’s frequency inside a cluster over its frequency in the whole dataset (red = enriched, blue = depleted). Rows are ordered by hierarchical clustering, and the bar chart on the right gives the number of cells per cluster. **D)** Cell-type enrichment in the annotated cellular neighborhoods. The 50 clusters from C were merged and annotated using the published neighborhood names, yielding 20 cellular neighborhoods (rows). Columns are cell types grouped into epithelial, immune and stromal compartments. Color shows the log2 fold change of each category’s frequency inside a cluster over its frequency in the whole tissue (red = enriched, blue = depleted). Rows are ordered by hierarchical clustering, and the bar chart on the right gives the number of cells per cluster. **E)** Annotated cellular neighborhoods in space. Cell centroids of the duodenum (left, B009_Duodenum) and sigmoid colon (right, B009_Sigmoid) of donor B009, colored by the annotated neighborhoods. Coordinates are in µm. **F)** Frequency of published neighborhoods along the intestine. Stacked bars show the percentage of all neighborhoods annotated, per tissue location from proximal (duodenum) to distal (descending–sigmoid colon). Cells are pooled across donors and sections, and each bar sums to 100%. **G)** Frequency of annotated neighborhoods along the intestine. Stacked bars show the percentage of all published neighborhoods [26], per tissue location from proximal (duodenum) to distal (descending–sigmoid colon). Cells are pooled across donors and sections, and each bar sums to 100%.

1. Calculating CNs depends on two variables: *k* (the window size) and *n* (the number of neighborhoods). Set *k* to reflect the size of the local context that should be included in a neighborhood Choose the optimal number of neighborhoods *n* given the data and *k* using the elbow plot (Figure 9B; see Notes 50 and 51).

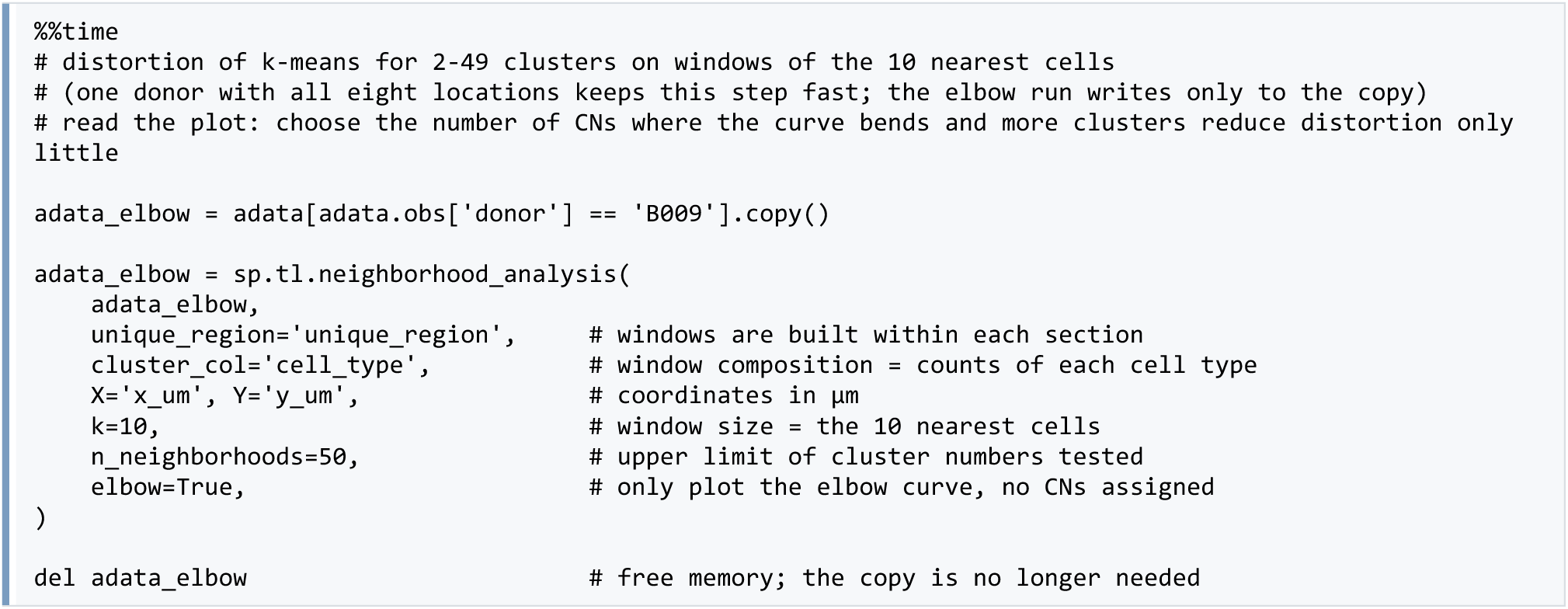

2. Compute CNs. Analyze the ten nearest neighbors of every cell and cluster into 50 groups, deliberately more than the expected number of neighborhoods (see Note 52).

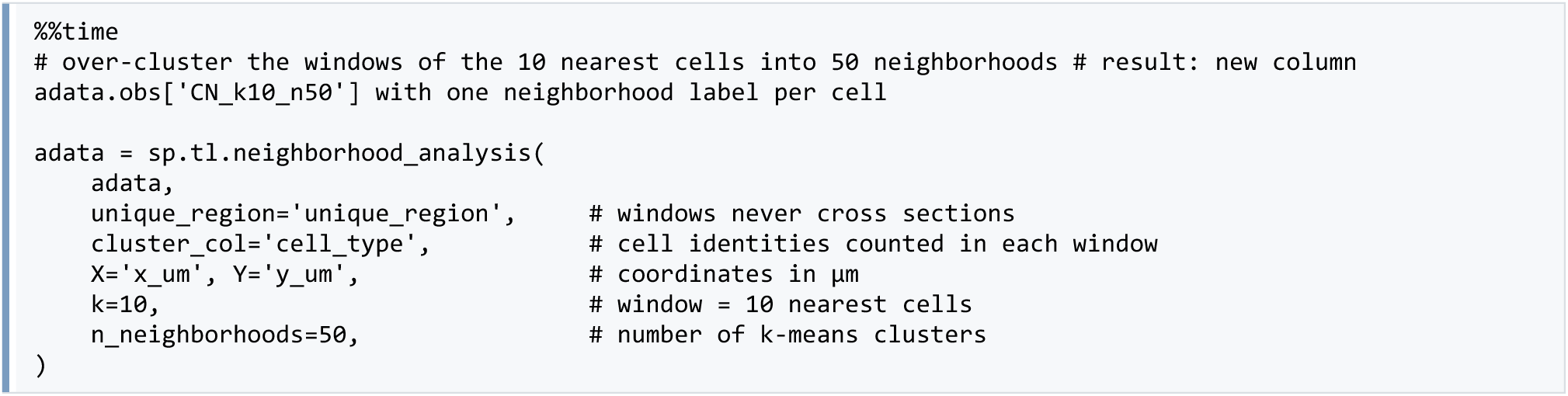

3. Plot the enrichment of each cell type in each of the 50 clusters as heatmap. Grouping by the major cell type classes can provide a good overview (Figure 9C; see Note 53).

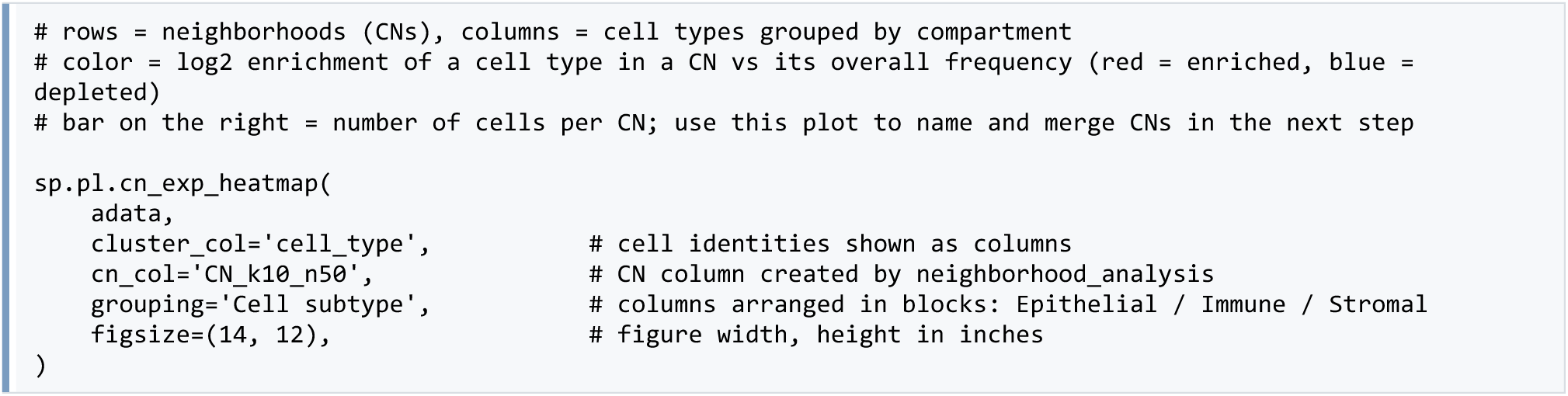

4. Annotate and merge neighborhoods by assigning a neighborhood name to each cluster that describes its cell-type enrichment or biological function, if known (see Note 54). Clusters with the same name are merged.

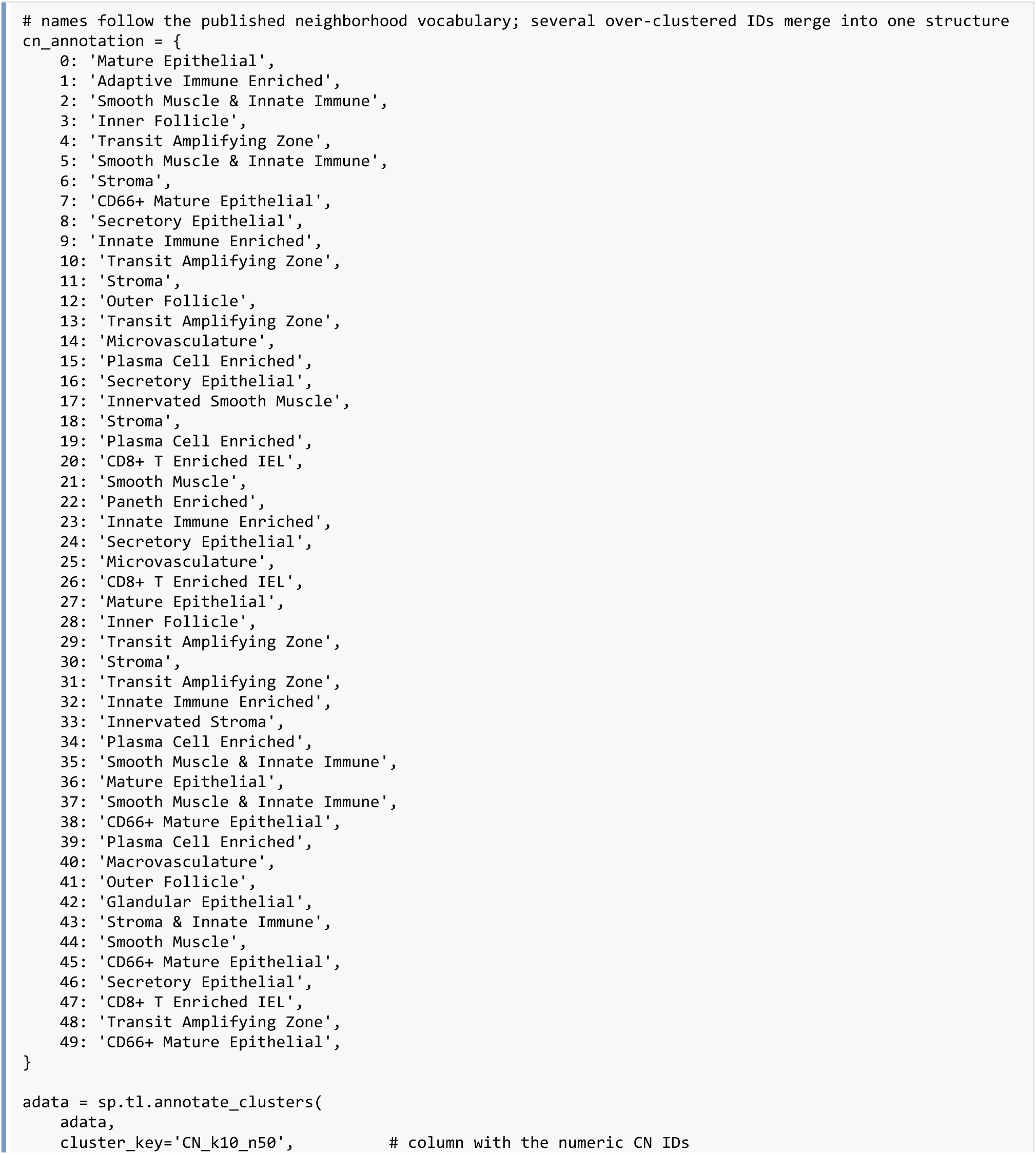
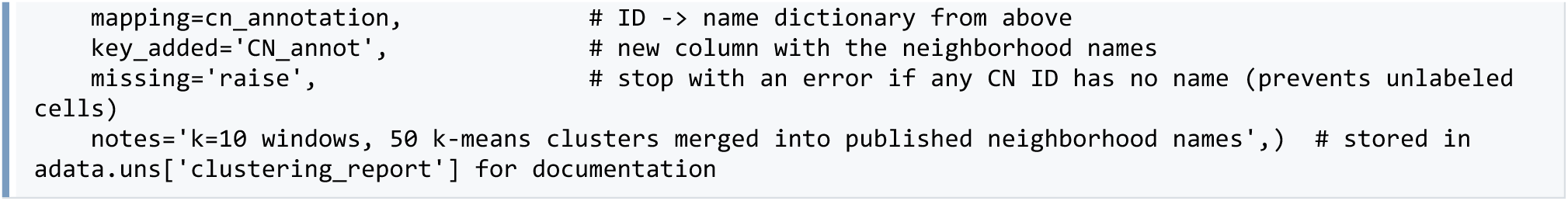

5. Set a fixed color palette and store it to the AnnData object (see Note 55).

[ufgi84]

6. Plot the annotated heatmap for visualization and second round of validation (Figure 9D).

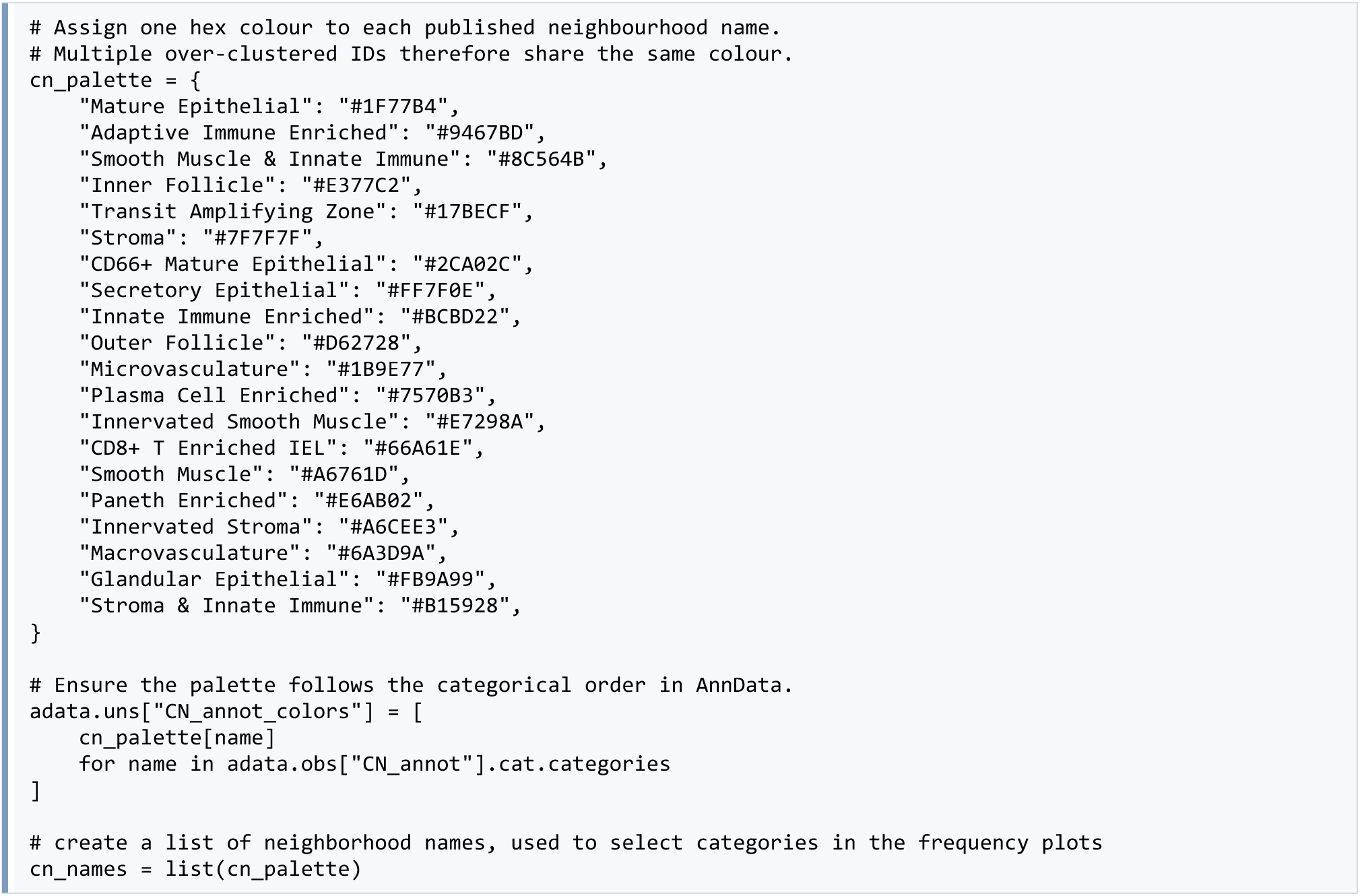

7. Visualize the spatial distribution of annotated neighborhoods. Here, annotated neighborhoods are plotted at their positions in the duodenal and sigmoid colon sections (Figure 9E).

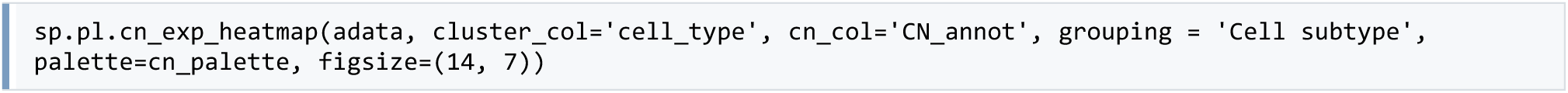

8. Calculate the neighborhood frequencies along the intestine to show how the spatial organization changes from duodenum to colon. Optionally, compare to published frequencies (Figure 9F and G).

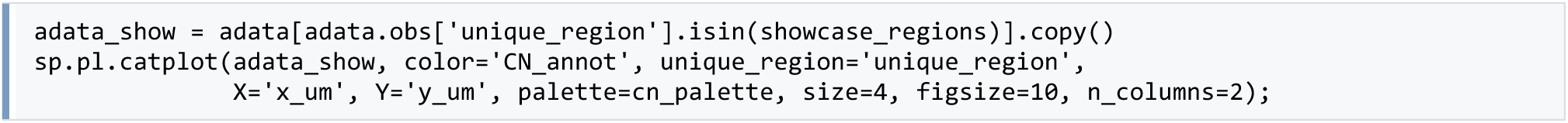

#### 3.8.3 Tissue hierarchy: communities and tissue units

1. Derive communities from assigned neighborhoods (Figure 9A). Cluster the neighborhood composition of the 100 nearest cells of every cell into 25 groups, which are annotated and merged into the published community names (see Note 56).

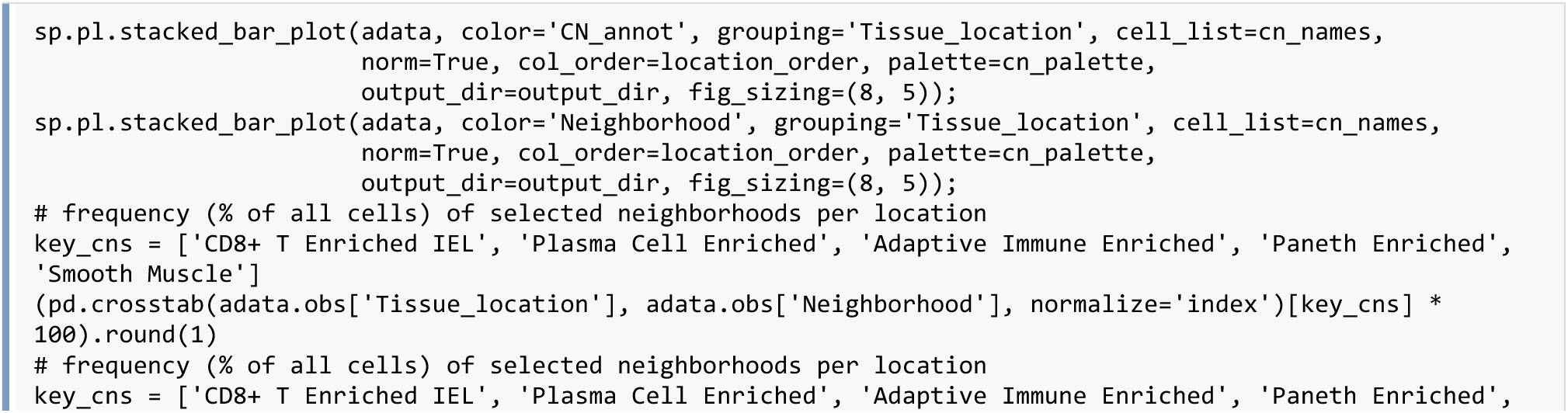
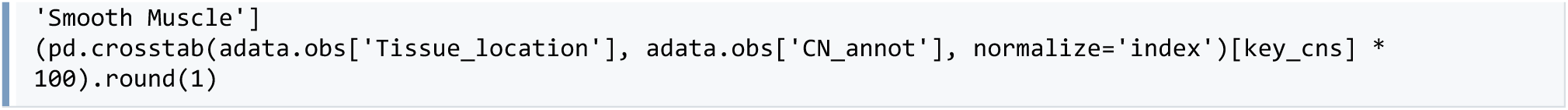

2. Plot the community heatmap (Figure 10A).

**Figure 10.**
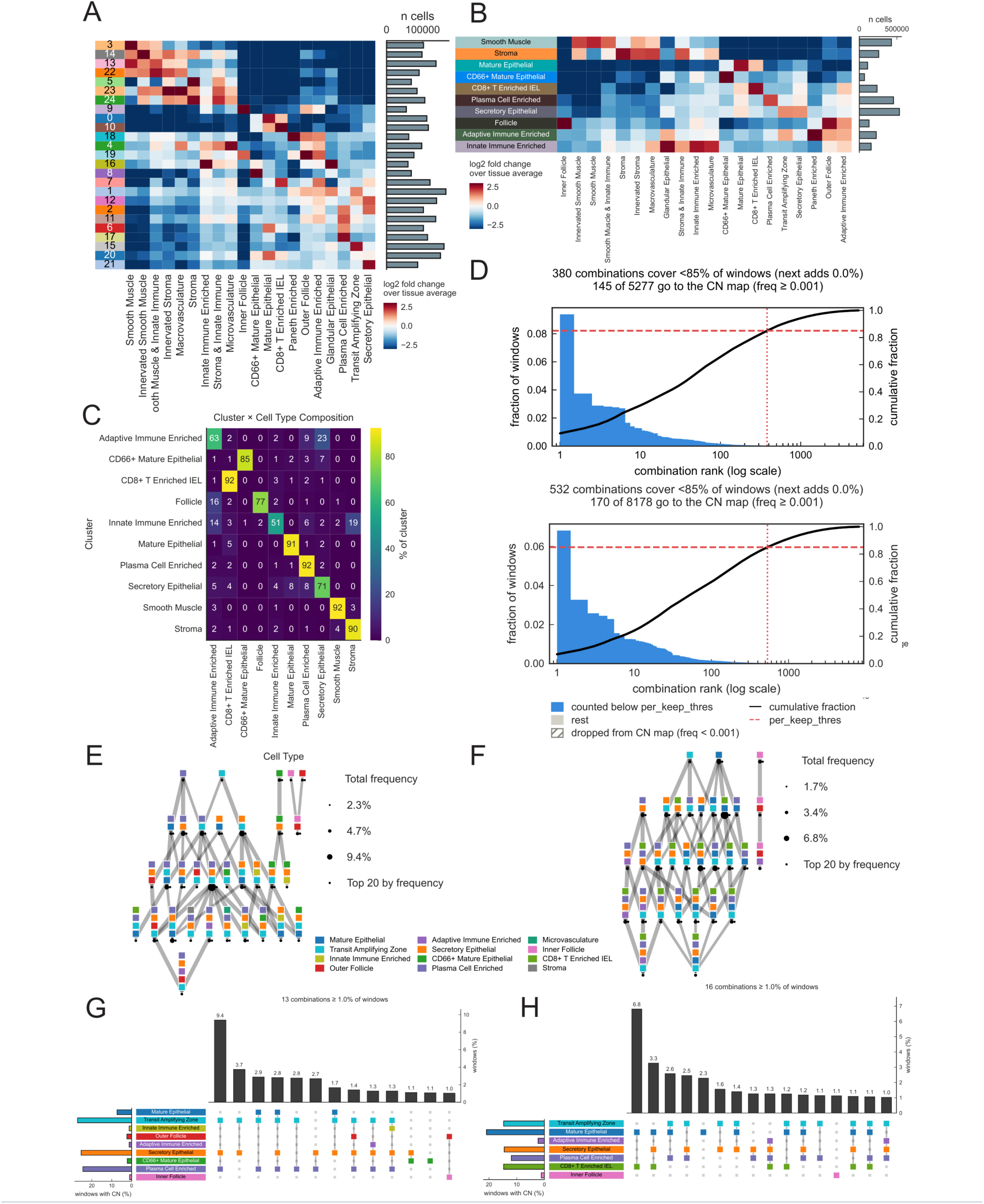
Deriving cellular communities, neighborhood context maps and interface frequencies. **A)** Neighborhood enrichment in 25 community clusters. For every cell, the neighborhood composition of a window of the 100 nearest cells (within its section) was clustered by k-means into 25 clusters (rows, IDs 0–24). Columns are the annotated cellular neighborhoods, ordered by hierarchical clustering. Color shows the log2 fold change of each category’s frequency inside a cluster over its frequency in the whole dataset (red = enriched, blue = depleted). Rows are ordered by hierarchical clustering, and the bar chart on the right gives the number of cells per cluster. **B)** Neighborhood enrichment in the annotated communities. The 25 clusters from A were merged and named using the published community names, resulting in 10 communities (rows). Columns are the annotated cellular neighborhoods, ordered by hierarchical clustering. Color shows the log2 fold change of each category’s frequency inside a cluster over its frequency in the whole dataset (red = enriched, blue = depleted). Rows are ordered by hierarchical clustering, and the bar chart on the right gives the number of cells per cluster. **C)** Agreement between re-computed and published communities. Rows are the communities annotated in this chapter, and columns are the published community labels of the same cells. Values give the percentage of each row’s cells that carry each published label, so each row sums to 100%. **D)** Top: Coverage of neighborhood combinations in the colon. All cells of the colon (all donors and tissue units), labeled with the published neighborhoods. For every cell, a window of the cell and its nearest neighbors (75 cells in total, within one section) was built. Each window was assigned the smallest combination of neighborhoods that together explains more than 85% of its cells. Bars: fraction of windows per combination, ranked from most to least frequent (left axis). Black line: cumulative fraction of windows (right axis). The red dashed line marks the 85% coverage threshold (per_keep_thres = 0.85), and the dotted vertical line marks the rank where it is reached. Blue bars are the combinations counted before the threshold is reached, and gray bars are the rest. Bottom: Coverage of neighborhood combinations in the small intestine. **E, F)** Spatial context map of neighborhoods in the colon mucosa (E) and the small intestine mucosa (F). Mucosa cells of the colon (G) and the small intestine (H) for all donors, labeled with the published cellular neighborhoods. For every cell, a window of the cell and its nearest neighbors (75 cells in total, within one section) was built. Each window was assigned the smallest combination of neighborhoods that together explains more than 85% of its cells. Each node is one combination of neighborhoods, shown as a stack of colored squares, one square per neighborhood. Rows from top to bottom hold combinations of increasing size (1, 2, 3 … neighborhoods). A line connects a combination to every combination in the next row that contains it and one additional neighborhood. Black circle area is proportional to the fraction of windows assigned to that combination (key, top right), and an asterisk marks the top 20 most frequent combinations. Only combinations found in at least 0.5% of windows are drawn. **G, H)** Frequency of neighborhood combinations in the colon mucosa (G) and the small intestine mucosa (H) shown as UpSet plot. Mucosa cells of the colon (G) and the small intestine (H) for all donors, labeled with the published cellular neighborhoods. For every cell, a window of the cell and its nearest neighbors (75 cells in total, within one section) was built. Each window was assigned the smallest combination of neighborhoods that together contains more than 85% of its cells. Top bars: percentage of windows assigned to each combination, ranked by frequency, with values printed above the bars. Dot matrix: colored squares connected by a gray line show which neighborhoods form each combination. Left bars: percentage of windows whose combination contains the neighborhood. Only combinations found in at least 1% of windows are shown.

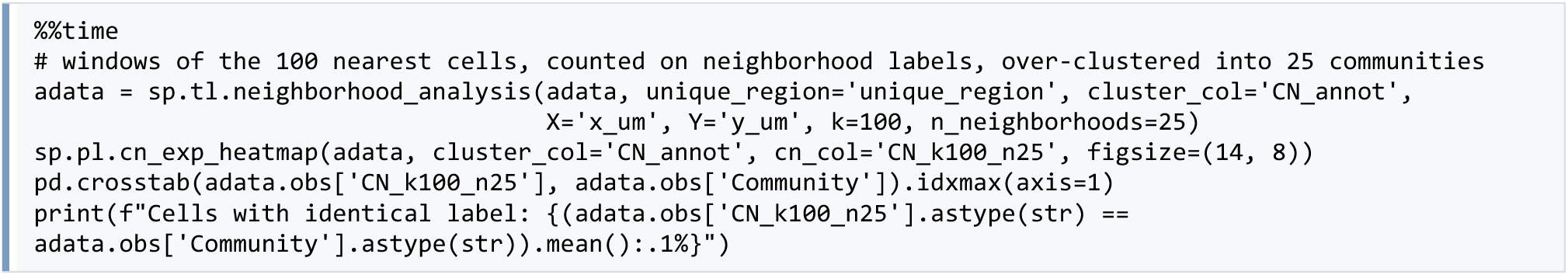

3. Annotate the clusters as shown before.

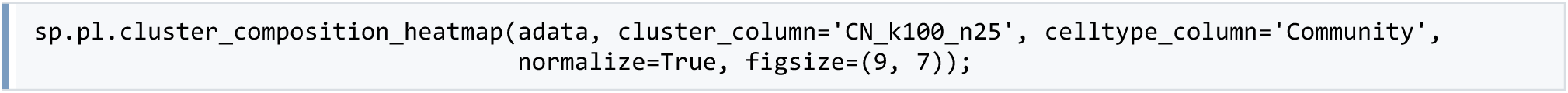

4. Assign a community color palette and save to AnnData.

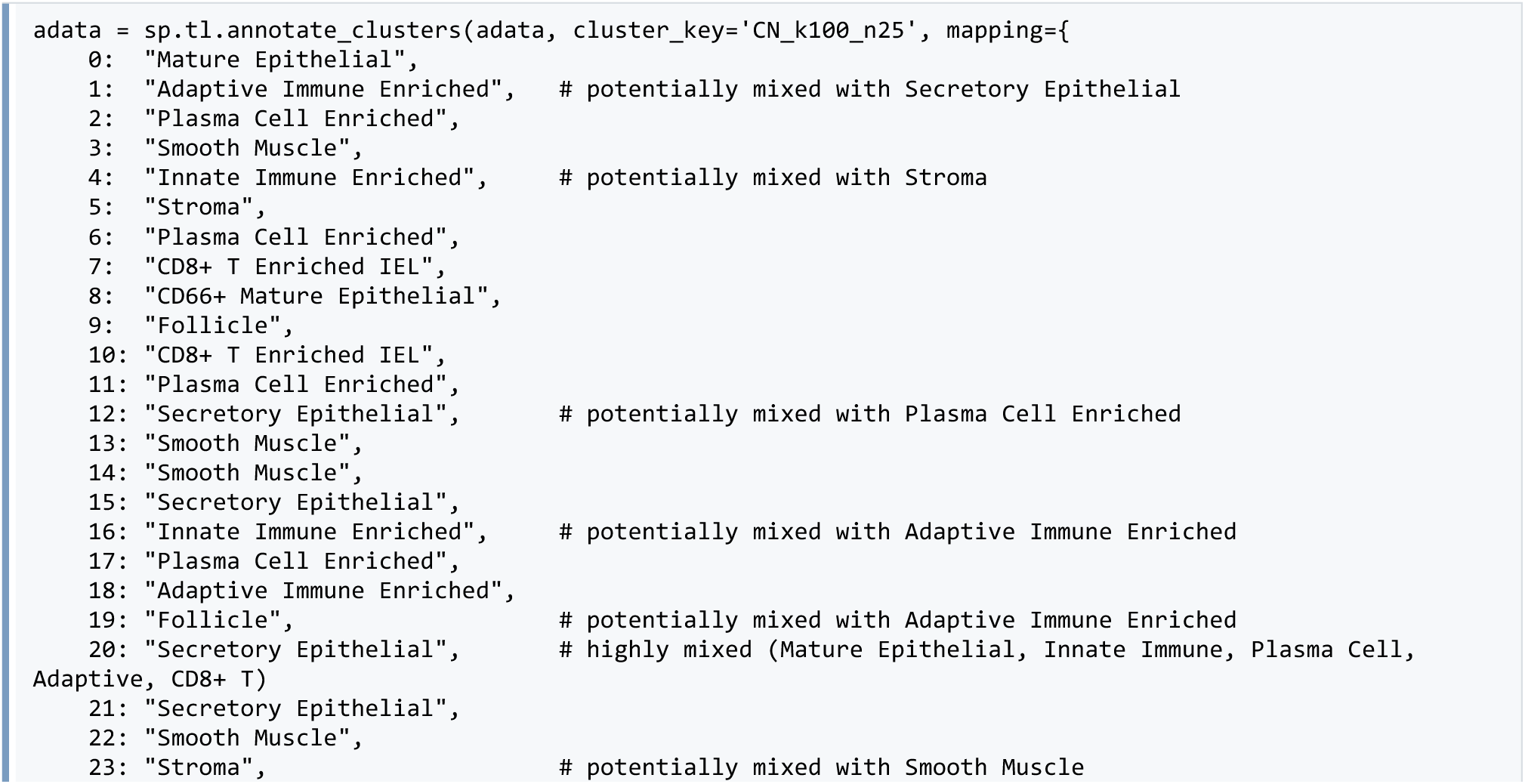
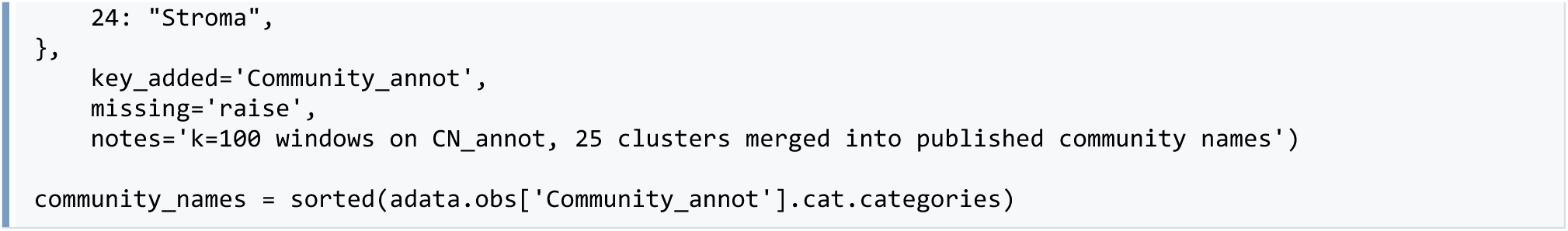

5. Plot the annotated heatmap (Figure 10B).

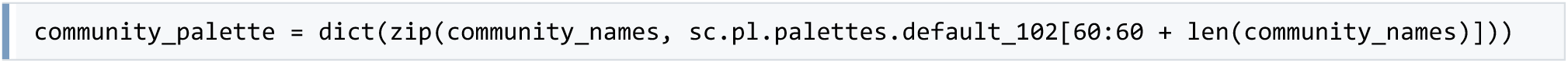

6. Compare the results with the published community labels. Calculate the fraction of cells that receive the same community label as in the original study and display the overlap between both annotations (Figure 10C).

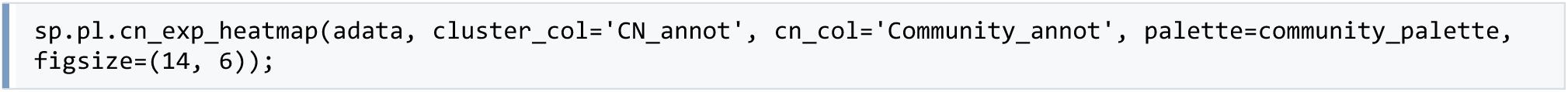

7. Build the neighborhood spatial context map separately for the small-intestinal and colonic mucosa with sp.tl.build_cn_map(). Use windows of 75 cells (*k*=75), the ‘Neighborhood’ labels (cn_col=’Neighborhood’), and a combination threshold of 0.85 (see Note 57). The function returns a dictionary with the CN combinations, their frequencies, and the CN combination network, which is plotted in the next step. The plots produced by the function highlight how many combinations are necessary to explain 85% of the windows (Figure 10D).

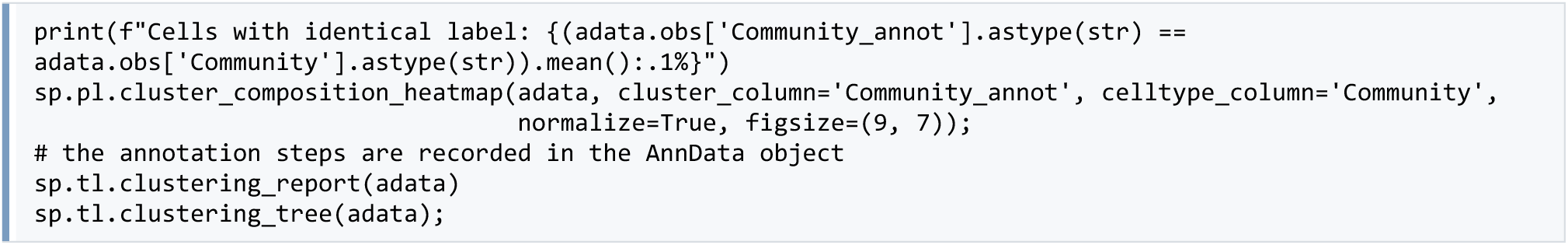

8. Draw a neighborhood map for each graph that summarizes the neighborhoods or neighborhood combinations as hierarchical node-link diagram (Figure 10E and F; see Note 58).

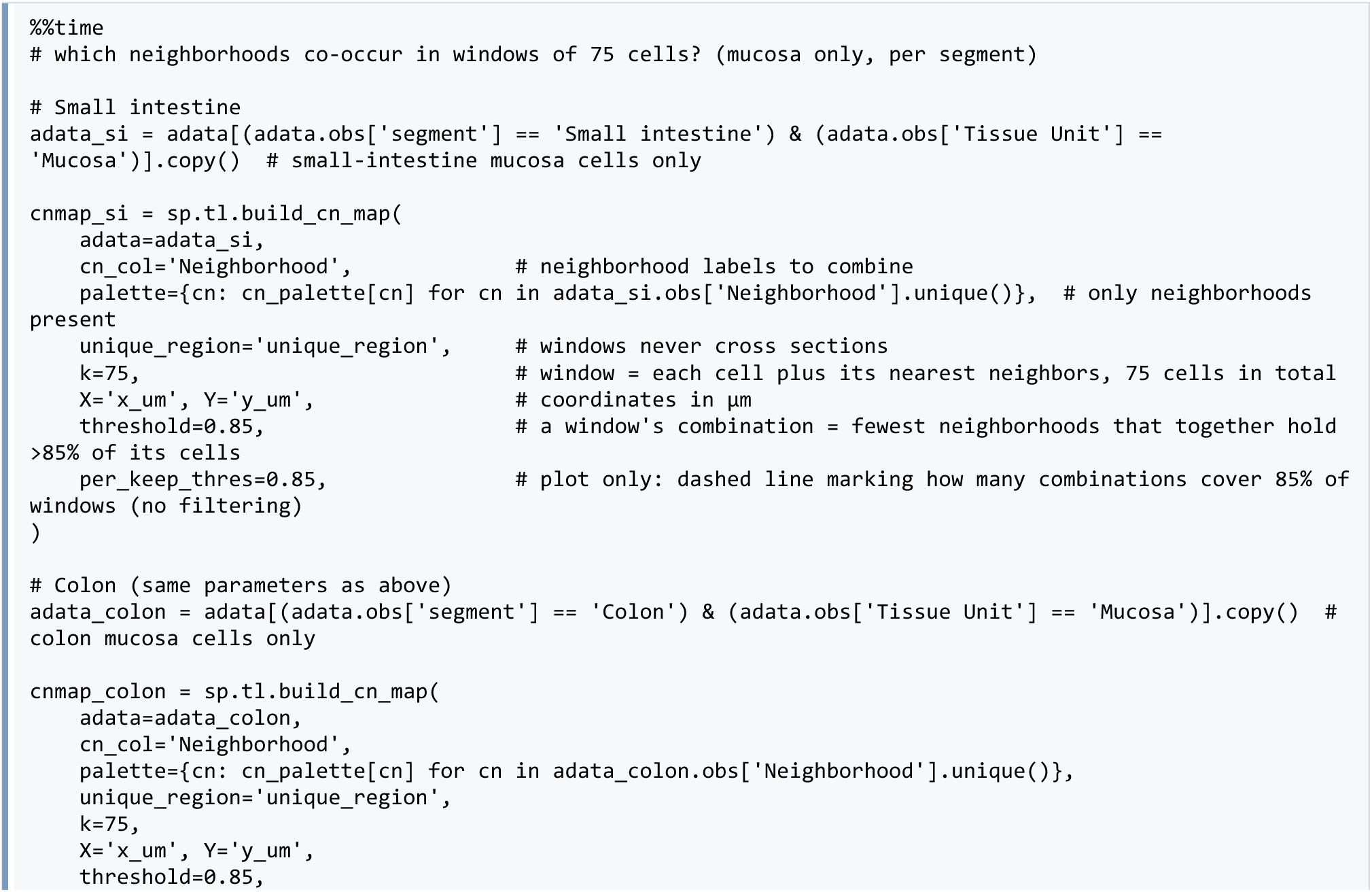
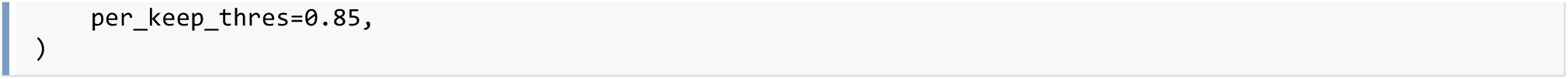

9. Visualize an UpSet plot as an alternative to the map. The UpSet plot is a more suitable visualization if the focus lies on combination size rather than building a hierarchy (Figure 10G and H).

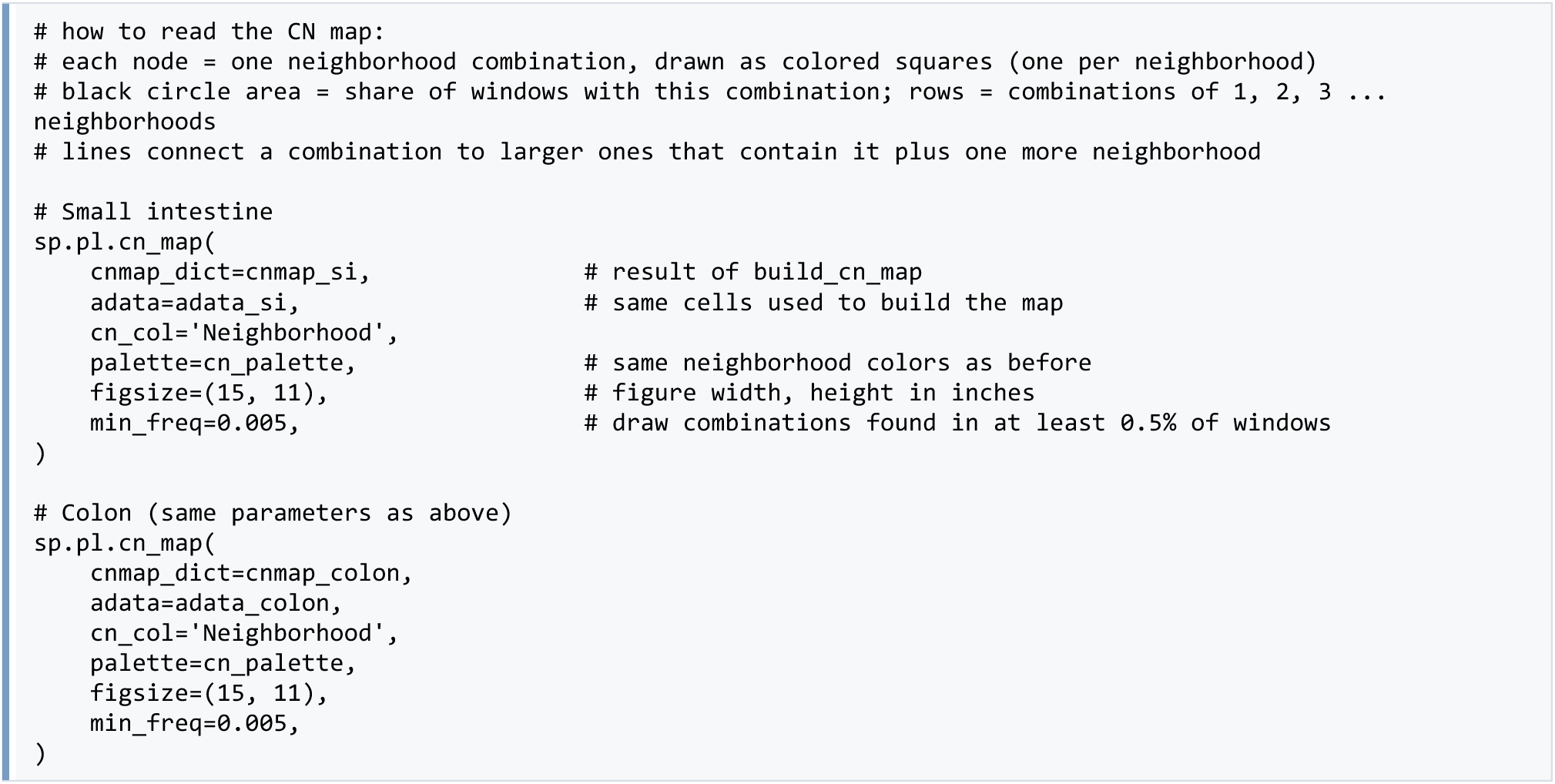

10. Repeat the previous steps at the community level to understand the hierarchy of community interfaces (Figure 11A–D).

**Figure 11.**
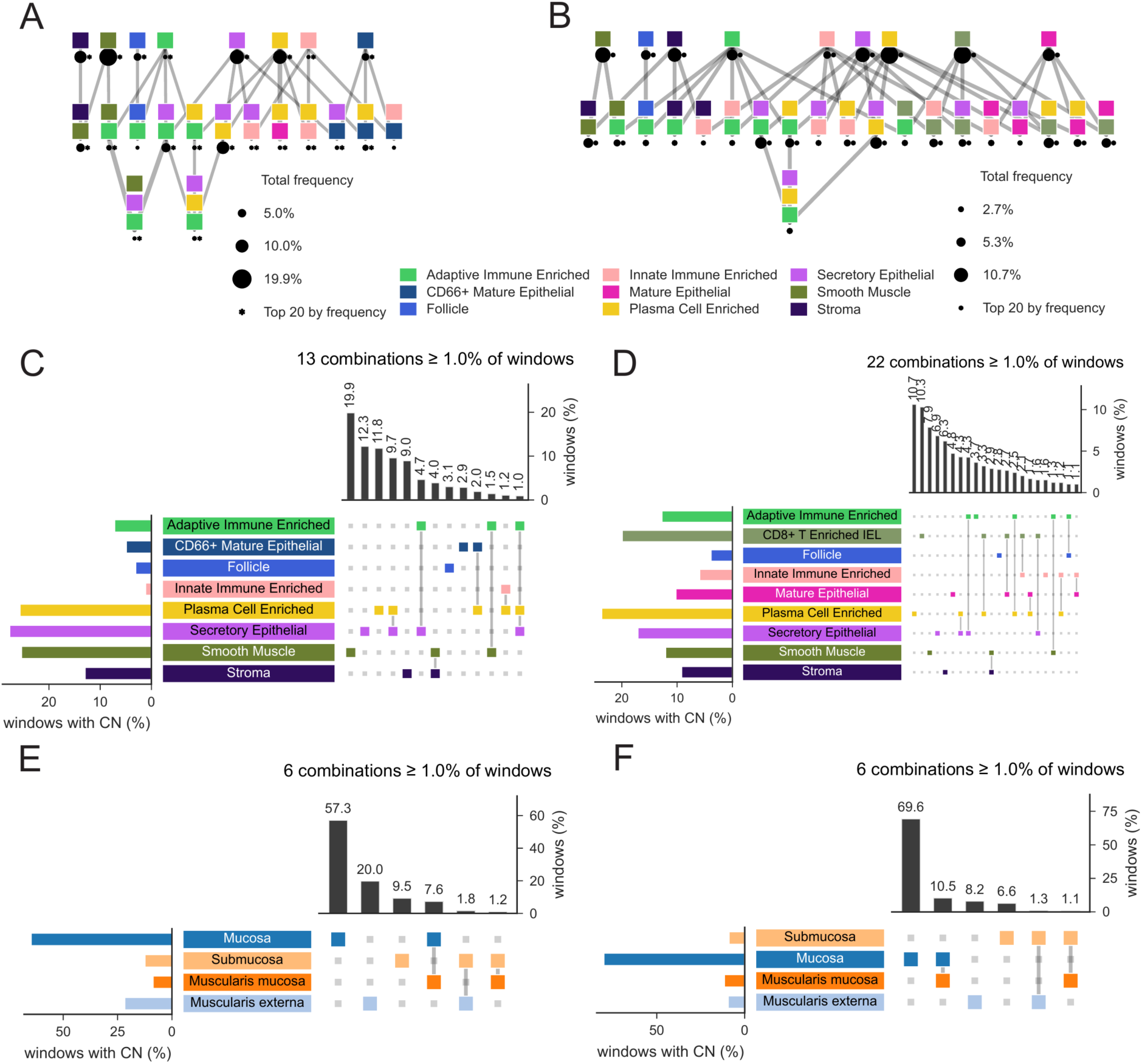
Describing large scale community and tissue unit interfaces A, **B)** Spatial context map of communities in the colon (A) and small intestine (B). All cells in the colon (A) and small intestine (B), all donors and tissue units, labeled with the published communities. For every cell, a window of the cell and its nearest neighbors (75 cells in total, within one section) was built. Each window was assigned the smallest combination of communities that together explains more than 85% of its cells. Each node is one combination of communities, shown as a stack of colored squares, one square per community. Rows from top to bottom hold combinations of increasing size (1, 2, 3 … communities). A line connects a combination to every combination in the next row that contains it plus one more community. Black circle area is proportional to the fraction of windows assigned to that combination (key, top right), and an asterisk marks the most frequent combinations. Only combinations found in at least 0.5% of windows are drawn. **C, D)** Frequency of community combinations in the colon (C) and the small intestine (D) shown as UpSet plot. All cells of the colon (C) and the small intestine (D), all donors and tissue units, labeled with the published communities. For every cell, a window of the cell and its nearest neighbors (75 cells in total, within one section) was built. Each window was assigned the smallest combination of communities that together explains more than 85% of its cells. Top bars: percentage of windows assigned to each combination, ranked by frequency, with values printed above the bars. Dot matrix: colored squares connected by a gray line show which communities form each combination. Left bars: percentage of windows whose combination contains the community. Only combinations found in at least 1% of windows are shown. **E, F)** Frequency of tissue-unit combinations in the colon (E) and the small intestine (F), illustrated as UpSet plot. All cells of the colon (E) and the small intestine (F), all donors, with a published tissue-unit label (mucosa, muscularis mucosa, submucosa, muscularis externa). Unlabeled cells were removed. For every cell, a window of the cell and its nearest neighbors (75 cells in total, within one section) was built. Each window was assigned the smallest combination of tissue units that together contains more than 85% of its cells. Top bars: percentage of windows assigned to each combination, ranked by frequency, with values printed above the bars. Dot matrix: colored squares connected by a gray line show which tissue units form each combination. Left bars: percentage of windows whose combination contains the tissue unit. Only combinations found in at least 1% of windows are shown.

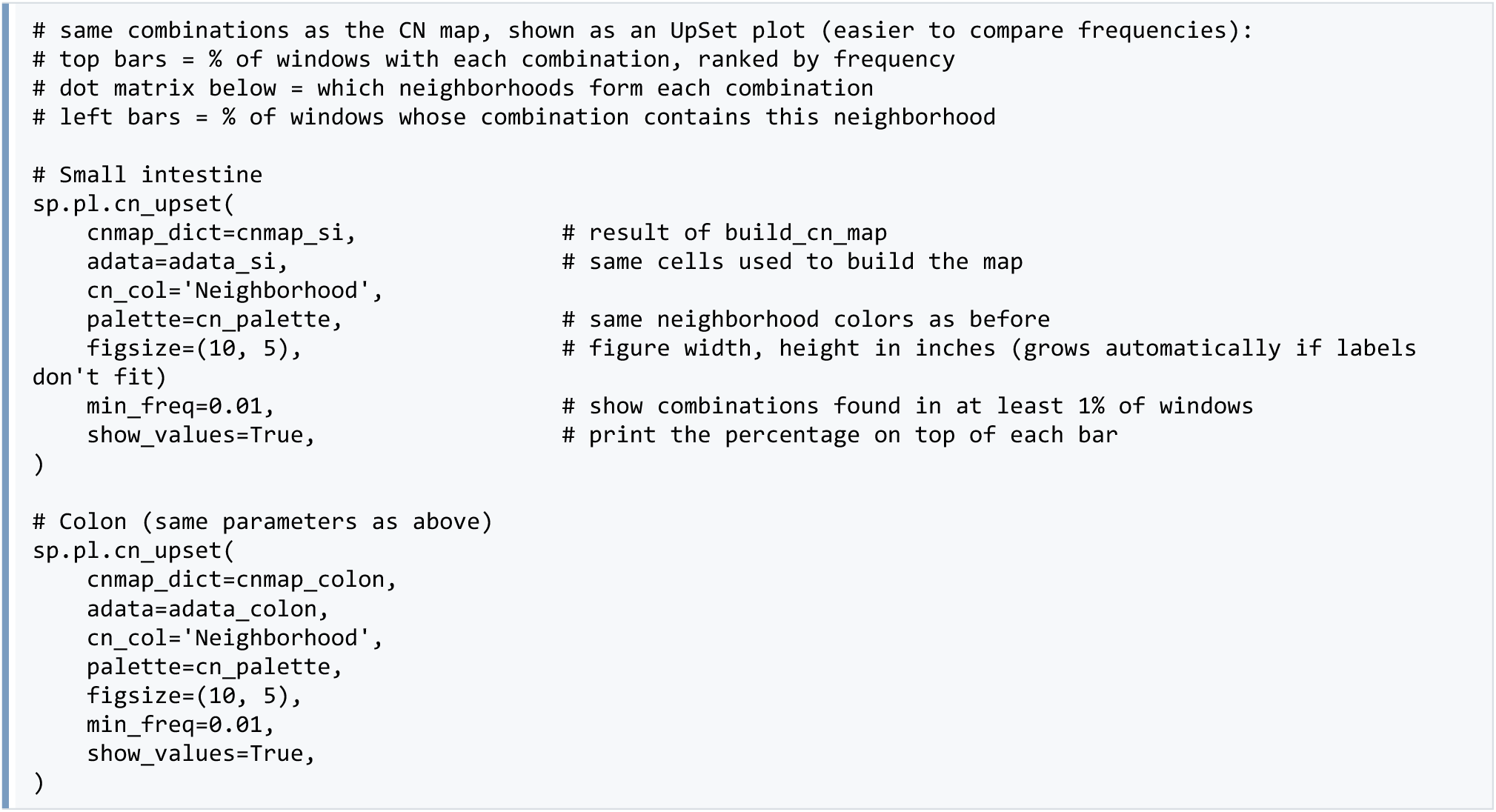

11. Illustrate the tissue unit interfaces as a UpSet plot to show the overarching tissue organization. This visualization illustrates the layered structure of the gut (Figure 11E and F) [26].

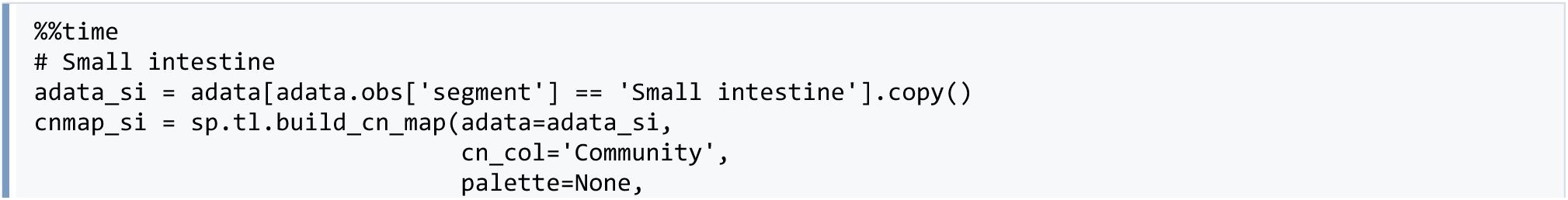
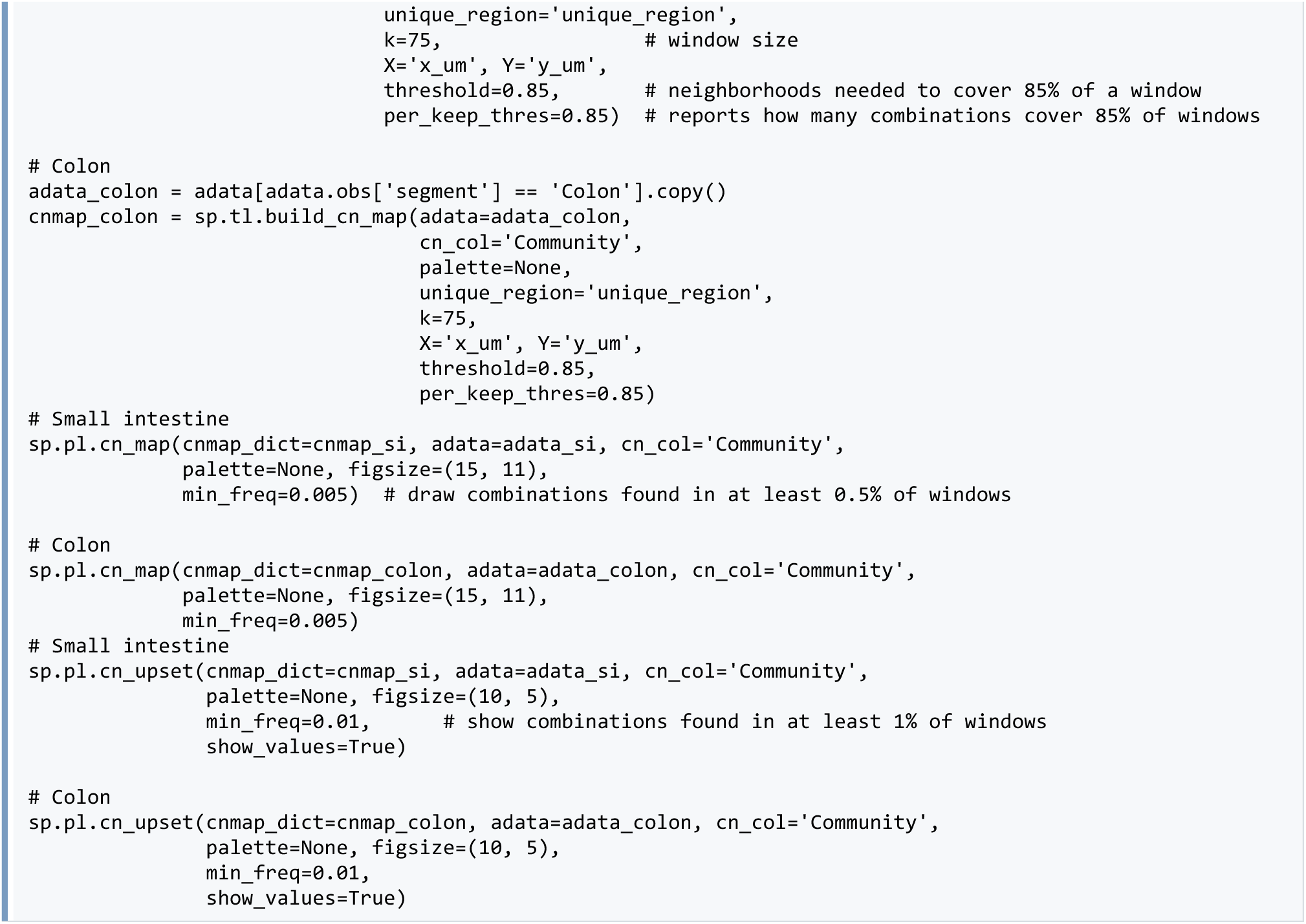

#### 3.8.4 Cell-cell proximity in small intestine mucosa compared to colon

Cell-cell proximity analysis determines whether cell types are significantly closer or further apart than expected by chance. The analysis compares observed distances to a distribution of randomly shuffled distances, thereby controlling for local tissue density and structure [22, 33].

1. Select the mucosa of the ileum and the ascending colon, two anatomically adjacent segments, for the analysis [22, 33].

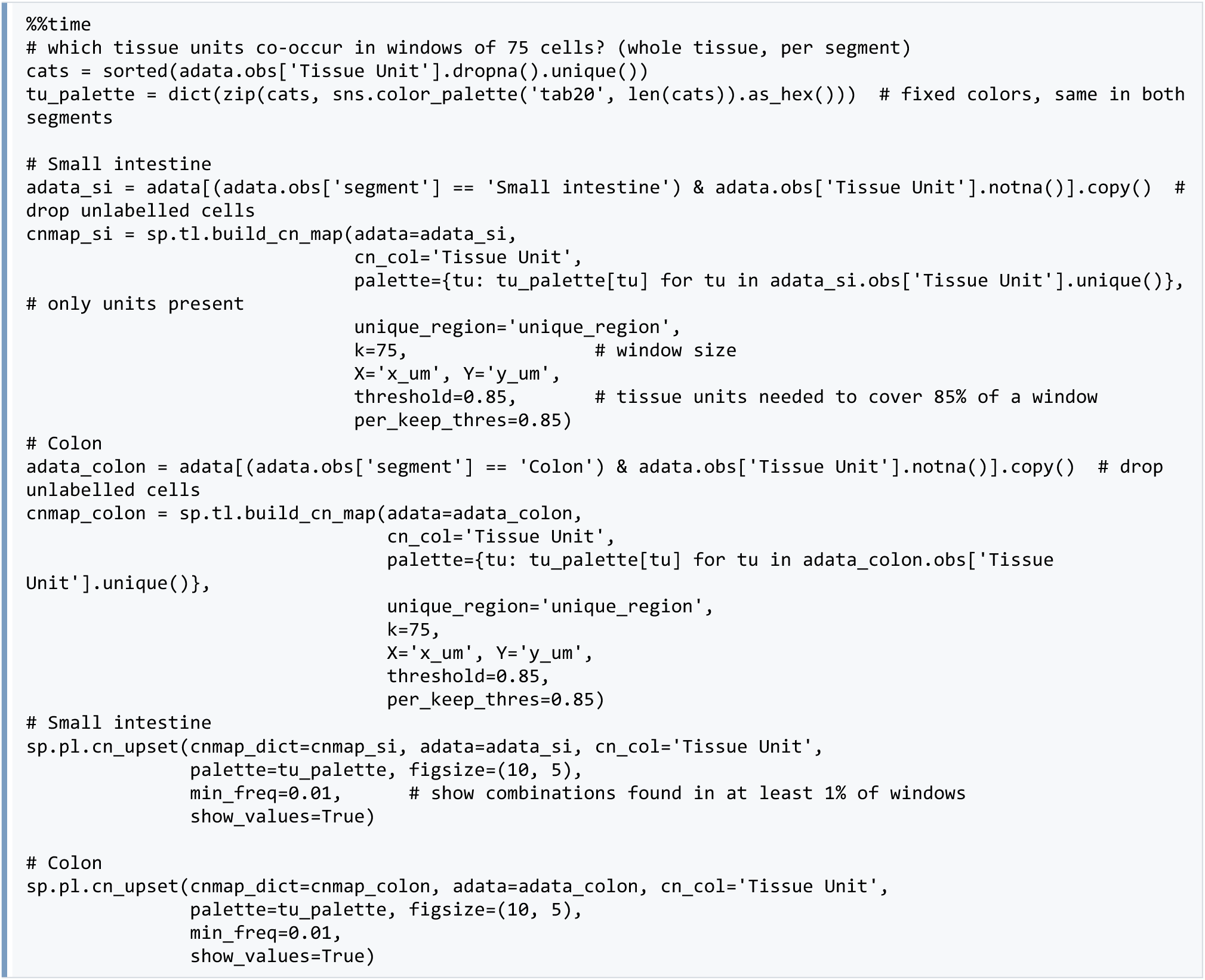

2. Generate observed and expected distance distributions. The observed distances between neighboring cells of each pair of cell types are compared with distances obtained after randomly shuffling cell-type labels within each section (see Note 59). The function compares observed and expected distances automatically and calculates a log fold change between them (see Note 60).

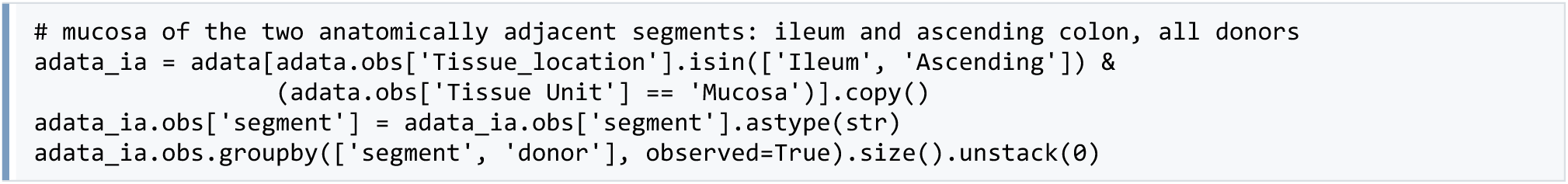

3. Filter the derived interactions. Remove rare cell types from the distance analysis (see Note 61).

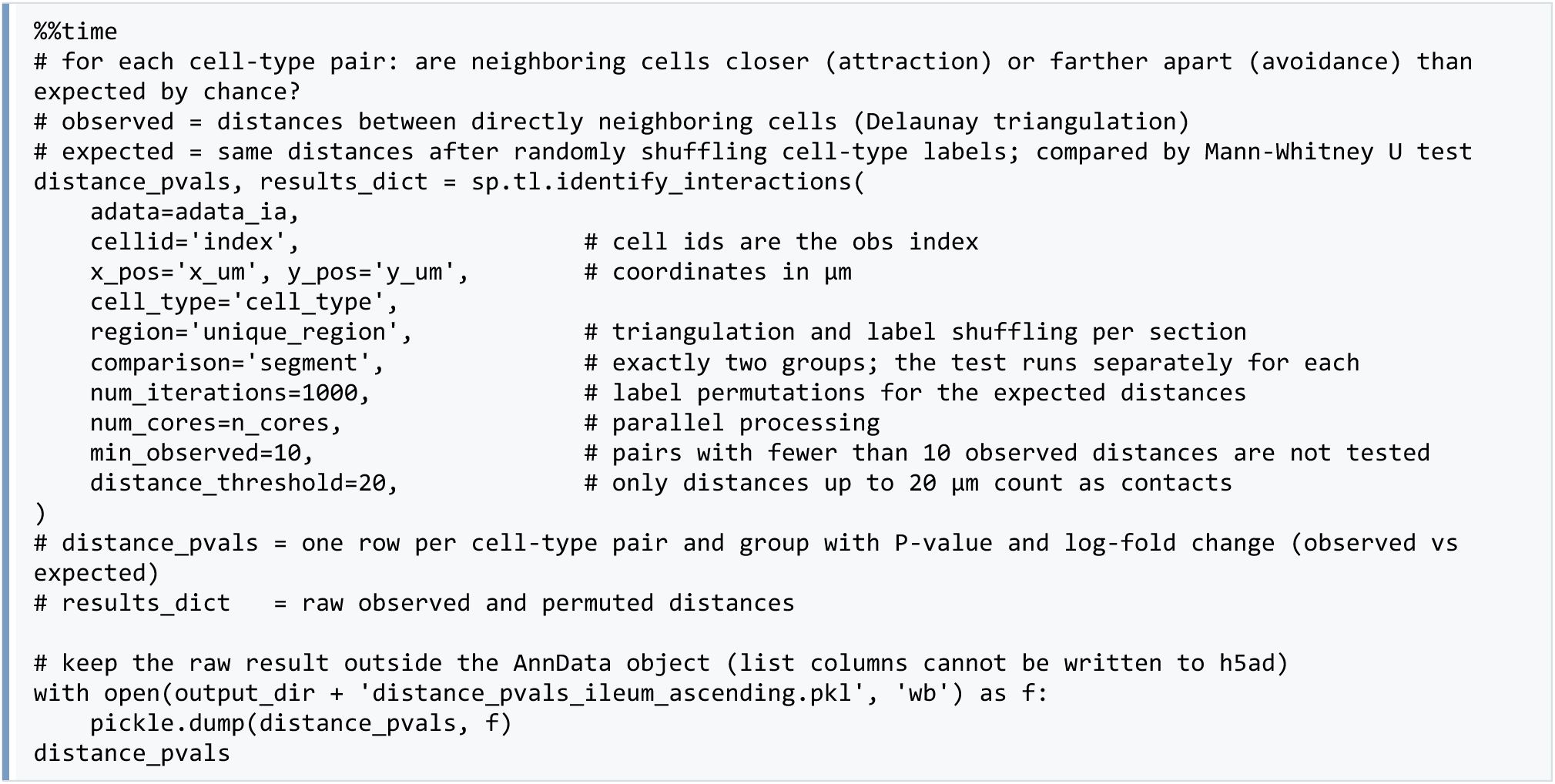

4. Filter interaction pairs for significance and consistency (see Note 62).

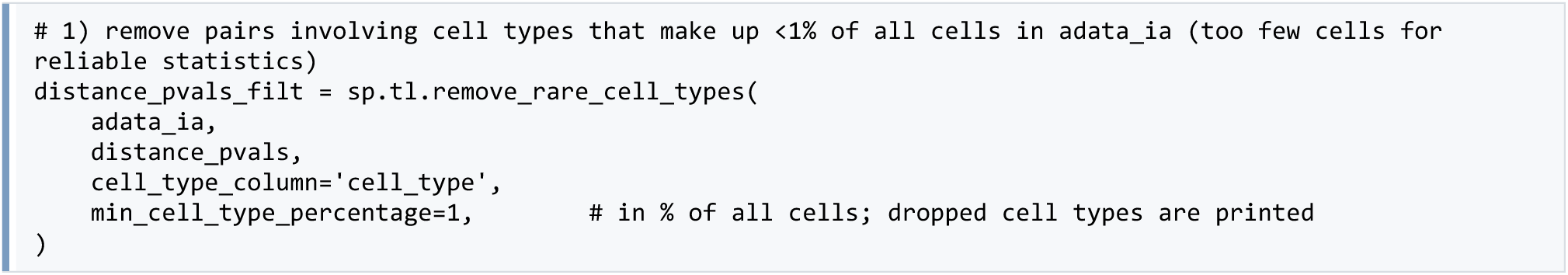

5. Display the retained cell-type pairs as dumbbell plot, comparing their log fold change in both conditions (Figure 12A).

**Figure 12.**
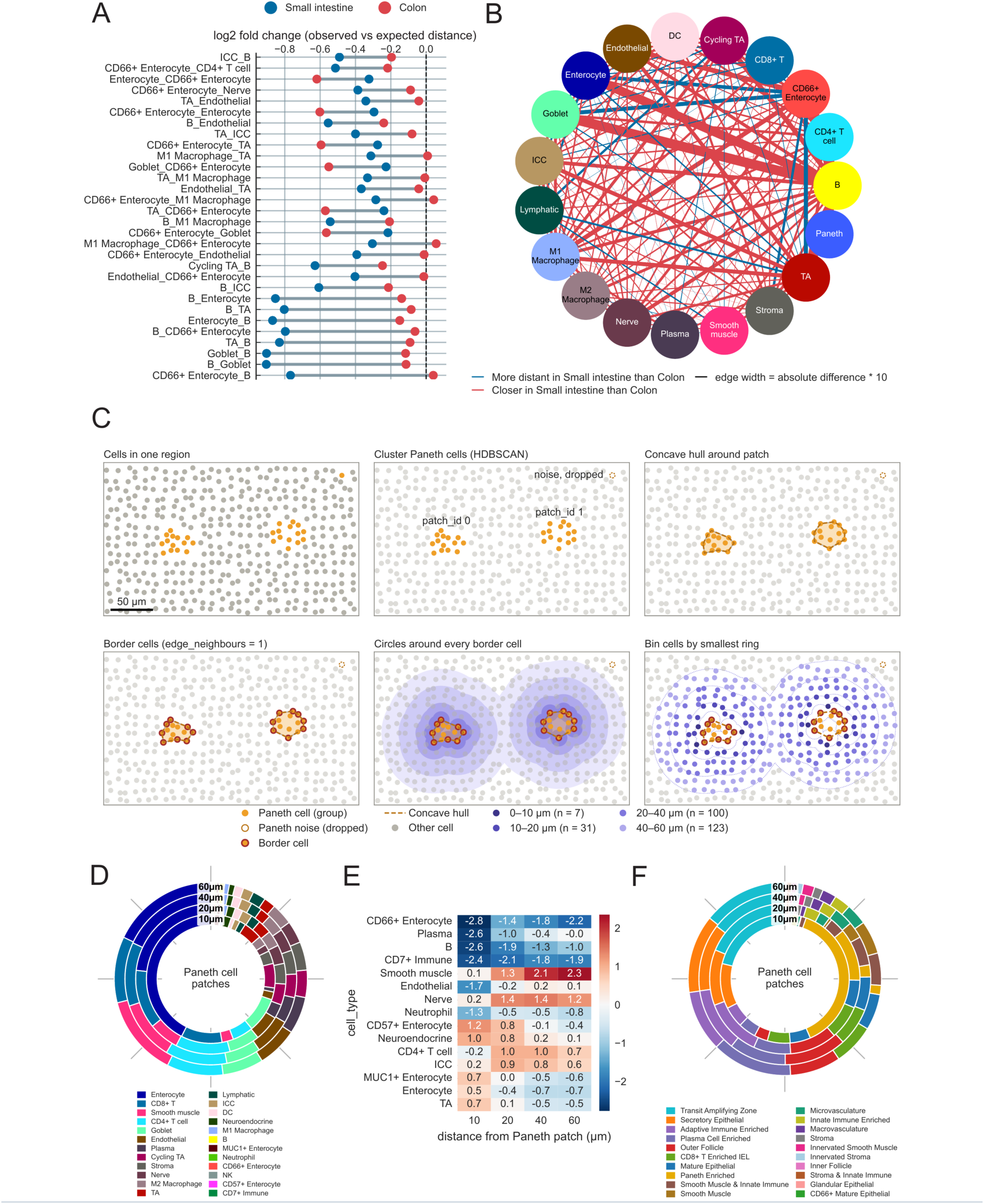
Cellular distance and patch proximity analysis. **A)** Cell–cell distance changes most between ileum and ascending colon. Cell–cell distances were analyzed in the mucosa of the ileum (small intestine) and the ascending colon (colon) from all eight donors. For each cell, links to its direct neighbors (Delaunay triangulation within each section, links of 20 µm or less) were measured. The mean distance from cells of type A to neighboring cells of type B was compared with a null distribution from 1,000 permutations of the cell-type labels within each section (positions fixed; Mann–Whitney U test). log2FC = log2(observed / expected mean distance): negative values mean A and B sit closer than expected by chance, positive values mean they sit further apart. Cell types making up less than 1% of the analyzed cells were removed. Pairs were kept if they reached P < 0.05 and |log2FC| > 0.1 in at least one segment, and could be measured in both segments. Self-pairs were excluded. Shown are the 30 retained directed pairs (A_B = cells of type A looking at neighboring cells of type B) with the largest difference in log2FC between segments. Dots give the log2FC in the small intestine (blue) and the colon (red), and the gray line shows the difference. The dashed line marks log2FC = 0 (distance as expected by chance). **B)** Network of segment-specific cell–cell proximity. Cell–cell distances were analyzed in the mucosa of the ileum (small intestine) and the ascending colon (colon) from all eight donors as explained in A. For the network, self-pairs were excluded. Nodes are cell types, their position on the ring has no meaning. Edges connect retained pairs. Edge width illustrates the difference in log2FC between segments. Edge color shows in which segment the two cell types sit relatively closer: red = closer in the small intestine than in the colon, blue = further apart in the small intestine than in the colon. **C)** Schematic of patch proximity analysis (PPA). Illustration on synthetic data, using the same rules as sp.tl.patch_proximity_analysis() (method = ‘border_cell_radius’). (a) All cells of one region: two groups of Paneth cells (orange), one isolated Paneth cell and other cells (gray). Scale bar, 50 µm. (b) HDBSCAN (min_samples = 10) groups Paneth cells into patches (patch_id 0 and 1); the isolated cell is noise and is dropped. (c) A concave hull outlines each patch. (d) Hull points are matched to their nearest Paneth cell, which becomes a border cell (edge_neighbours = 1, red outline). (e) Circles of 10, 20, 40 and 60 µm are drawn around every border cell and merged into rings. (f) Each non-Paneth cell is assigned to the smallest ring that contains it (0–10, 10–20, 20–40 or 40–60 µm; cell counts per ring in the key). **D)** Cell-type composition around Paneth-cell patches. Small-intestinal Paneth cells were grouped into patches in each section with HDBSCAN (min_samples = 10; sections with fewer than 10 Paneth cells were skipped) and outlined by a concave hull. Every non-Paneth cell within 60 µm of a border Paneth cell was assigned to the smallest ring it falls into: 0–10, 10–20, 20–40 or 40–60 µm (method = ‘border_cell_radius’, edge_neighbours = 1). Each donut ring shows the cell-type composition of one distance ring (inner ring = 0–10 µm, outer ring = 40–60 µm), counting only the cells inside that interval. Data are pooled over all small-intestinal sections. The figure shows composition, not enrichment. **E)** Cell-type enrichment around Paneth-cell patches. Rings were derived as explained in D. For each ring, the fraction of each cell type was compared with its fraction in all small-intestinal mucosa cells, as log2(ring fraction / mucosa fraction) with a pseudocount of 1e-4. Shown are the 15 cell types with the strongest enrichment or depletion in any ring. Columns are the outer edge of each ring (10 = 0–10 µm, 20 = 10–20 µm, 40 = 20–40 µm, 60 = 40–60 µm). Numbers give the log2 ratio (red = enriched, blue = depleted near the patches). **F)** Neighborhood composition around Paneth-cell patches. Small-intestinal Paneth cells were grouped into patches in each section with HDBSCAN (min_samples = 10; sections with fewer than 10 Paneth cells were skipped) and outlined by a concave hull. Every non-Paneth cell within 60 µm of a border Paneth cell was assigned to the smallest ring it falls into: 0–10, 10–20, 20–40 or 40–60 µm (method = ‘border_cell_radius’, edge_neighbours = 1). Each donut ring shows the published neighborhood composition of one distance ring (inner ring = 0–10 µm, outer ring = 40–60 µm), counting only the cells inside that interval. Data are pooled over all small-intestinal sections.

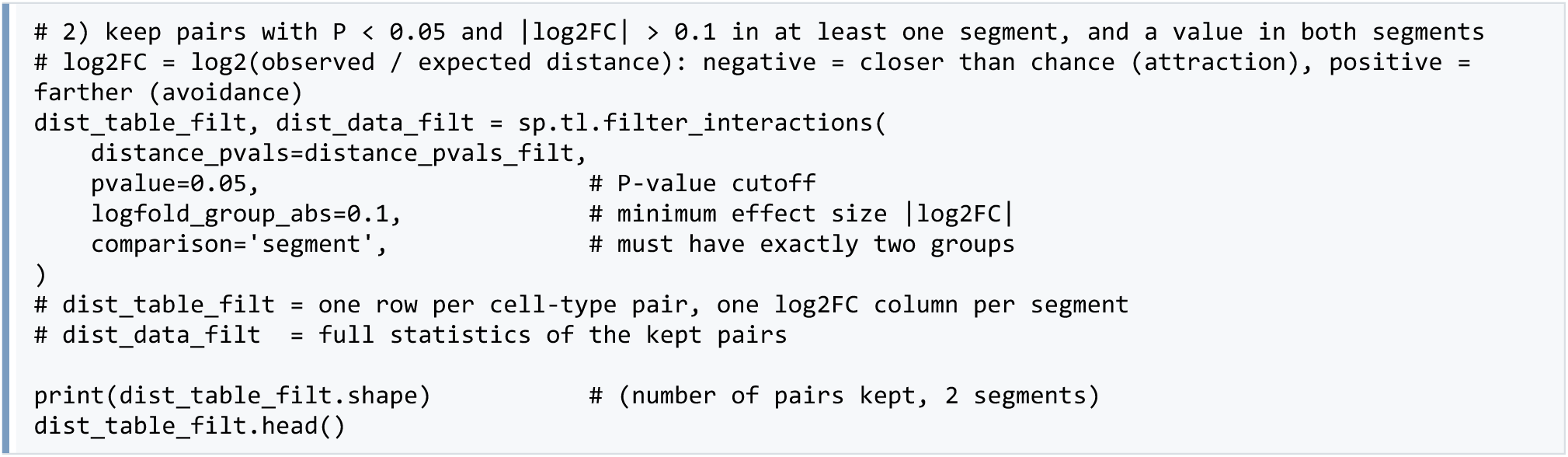

6. Draw a distance graph to gain a global view on potential cell-cell interactions compared between the conditions (Figure 12B; see Note 63).

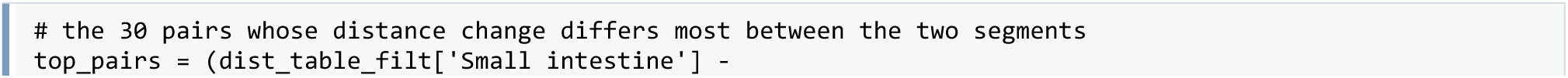

#### 3.8.5 Analyze the crypt niche around Paneth cells

1. Describe the local environment of Paneth cell patches in the small intestine using PPA. This analysis characterizes the local cellular context by outlining groups of specific cells as patches and mapping the distribution of neighboring cells within concentric rings of defined radii (Figure 12C). First, define and outline patches of Paneth cells (see Note 64). Second, perform proximity analysis using concentric rings (see Note 65). Both steps are combined into a single function.

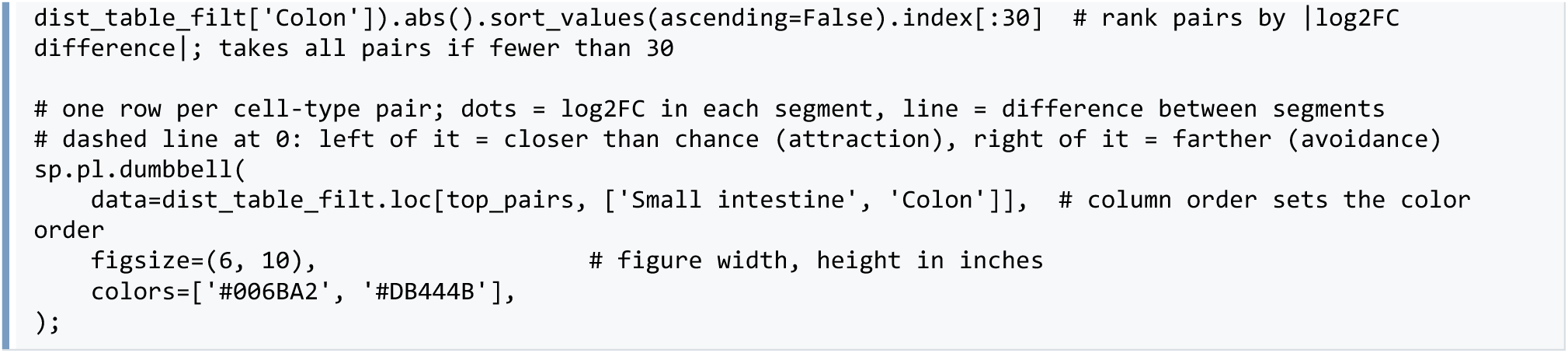

2. Generate a donut plot to visualize cellular composition surrounding Paneth patches (Figure 12D; see Note 66).

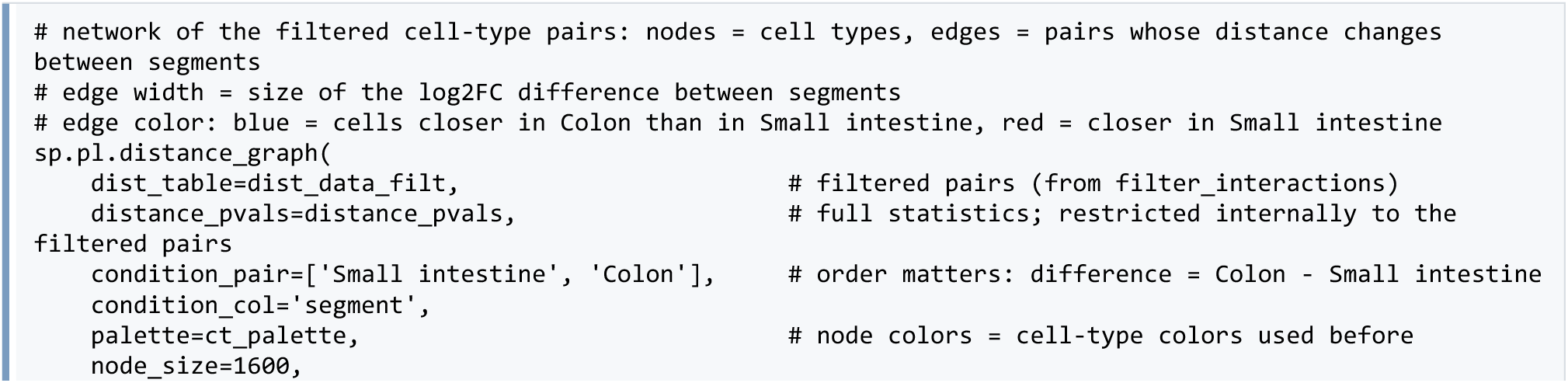
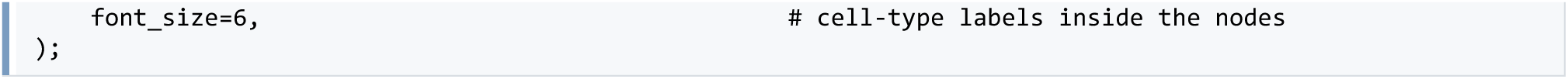

3. Assess background cell-type frequencies by selecting all cells assigned to the small-intestinal mucosa and calculate the overall frequency of each cell type.

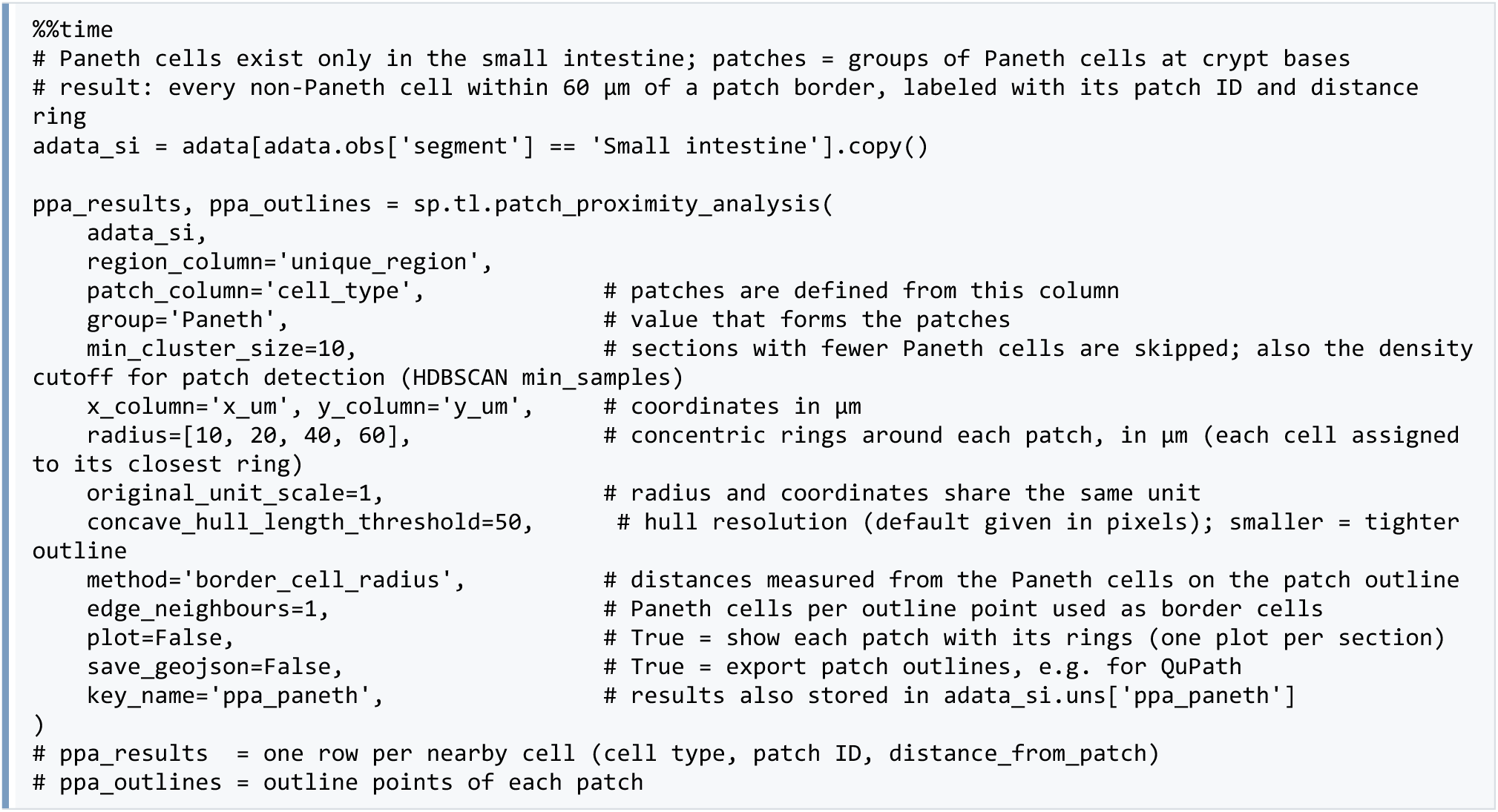
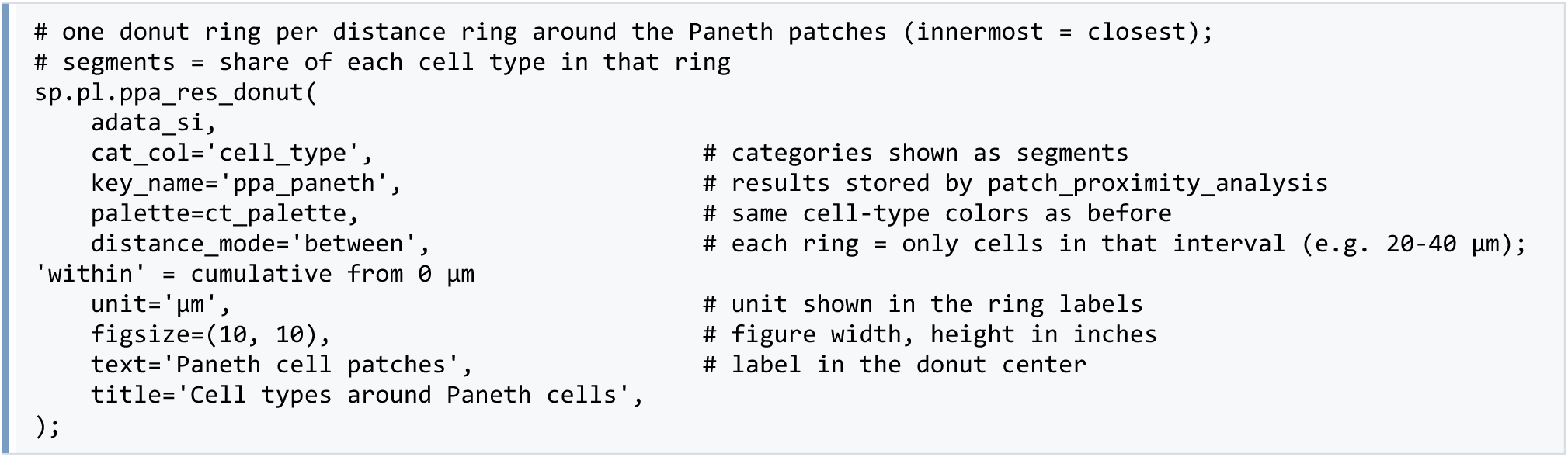

4. Calculate cell-type frequencies within distance rings and create a table containing the fraction of each cell type in every distance ring around the Paneth patches.

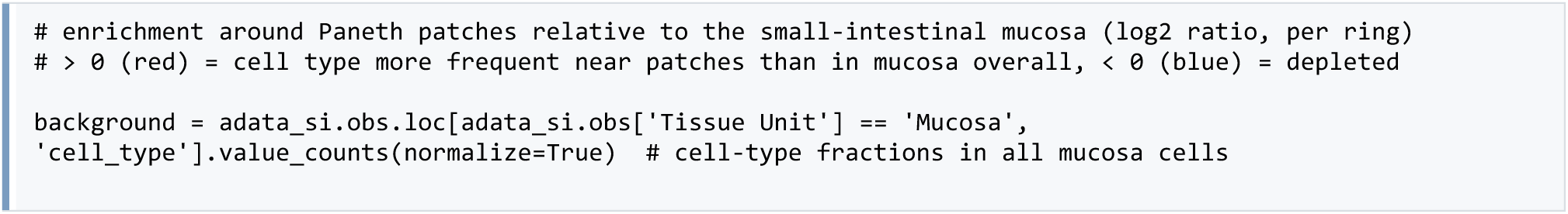

5. Calculate enrichment relative to the mucosa. For each cell type and distance ring, calculate the log-ratio (see Note 67).

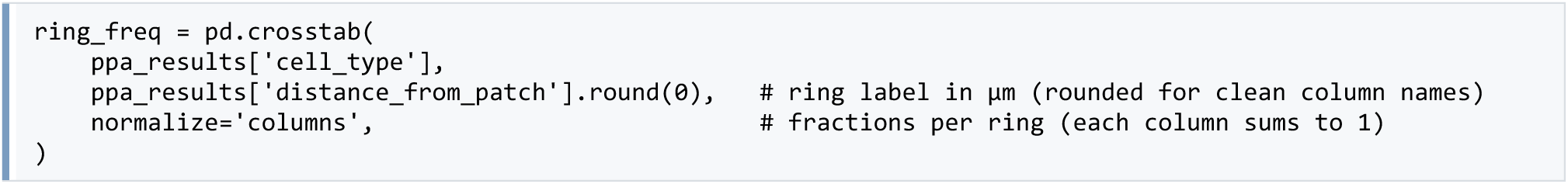

6. Select the fifteen strongest effects by ranking cell types by their largest absolute enrichment or depletion across all rings. Plot this as enrichment heatmap (Figure 12E).

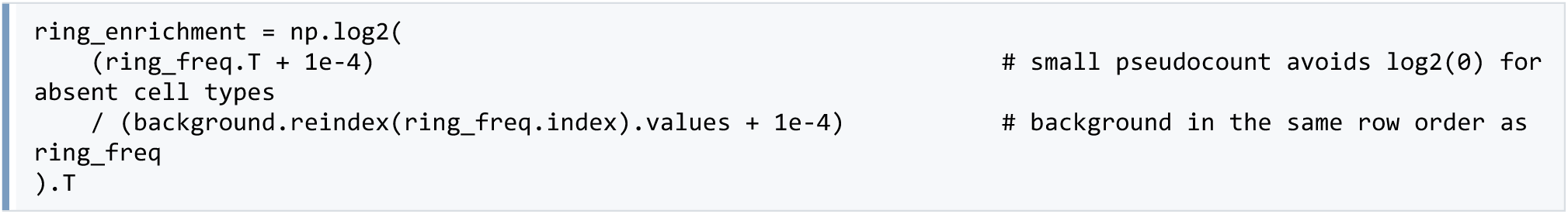

7. Analyze the neighborhood composition around Paneth cells for a broader picture by reproducing the donut plot with the “Neighborhood” key (Figure 12F; see Note 68).

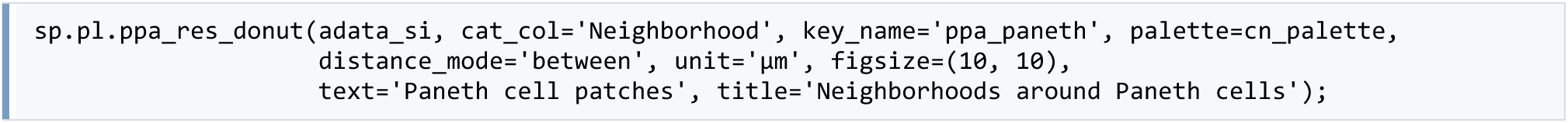

#### 3.8.6 Interactive visualizations

1. Generate an interactive visualization of cell labels and spatial position using TissUUmaps. The cell coordinates and annotations of the example sections are exported in a format that can be viewed in TissUUmaps [34]. The TissUUmaps viewer can be started directly from the notebook. Alternatively, load the files written by the viewer into TissUUmaps manually from the output directory (see Note 69).

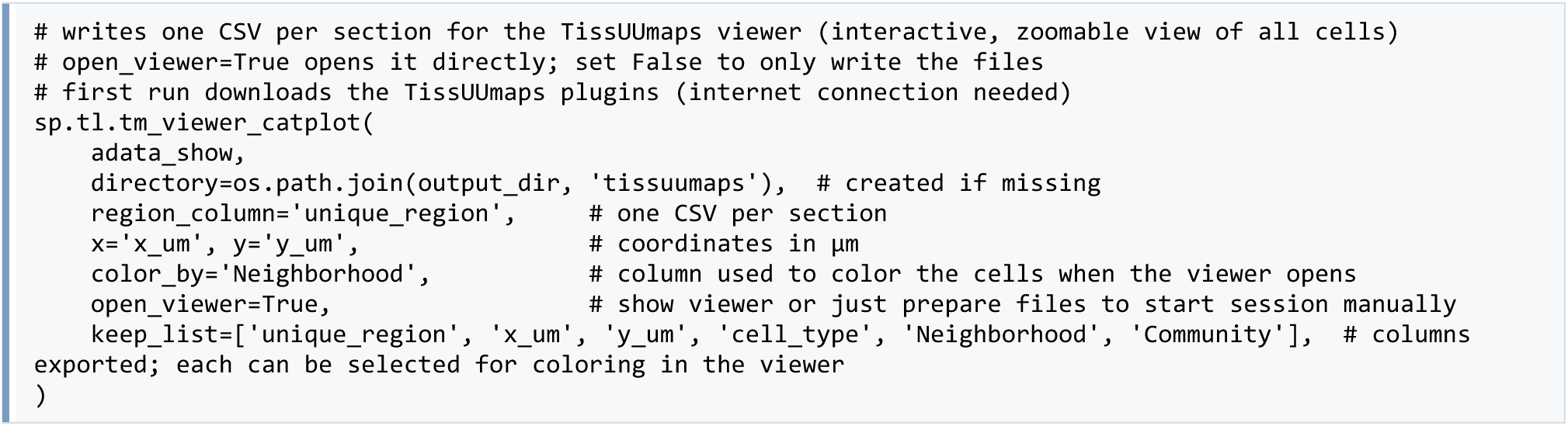

#### 3.8.7 Save results

1. Save the results as last step. The result tables and the fully annotated AnnData object are written to disk. The object can now be stored, shared with others or used with other tools such as Scanpy [17] or Squidpy [19].

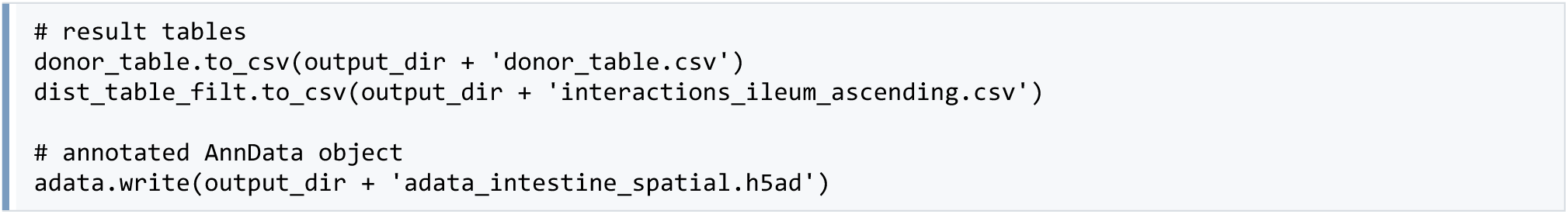

## 4. Notes

1. venv is preinstalled with Python. Conda requires separate installation. Use the Miniforge distribution of conda. Installation instructions might differ for your operating system (OS). Visit the SPACEc repository or web documentation to view the current instructions for each specific platform via [22].

2. A common issue during installation is that a C library cannot compile on Linux due to missing CMake install. A common error message is: error: failed-wheel-build-for-install. The solution is to install CMake and restart the SPACEc pip install:

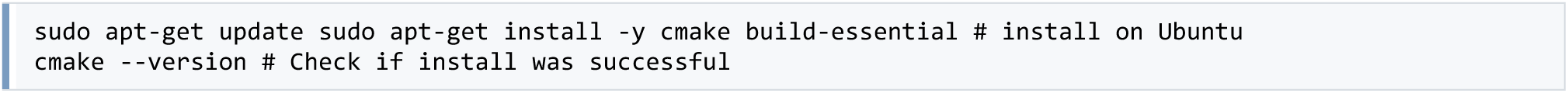

Similar problems on Windows usually require installation of C++ support via Visual Studio. Users using Windows are encouraged to run SPACEc via WSL.

3. RAPIDS is only usable in combination with recent NVIDIA GPUs, CUDA 12 or newer, and enough available VRAM to fit the dataset. Check your CUDA version before installing and use the pip install version. Further information can be found in the rapids-singlecell documentation via [35].

4. Button placement might be different in your IDE. SPACEc was tested in Jupyter, VS Code and PyCharm.

5. SPACEc handles heavy computational tasks (GPU acceleration, segmentation, feature extraction). Auxiliary packages manage file I/O, dataframes, statistics, and additional or intermediate visualization.

6. SPACEc supports four preset styles and custom style sheets.

- publication() - small fonts, narrow widths, 300 dots per inch (DPI), white background, no grid. Default fallback.
- presentation() - big fonts, wide figures, thick lines, legend box, 150 DPI.
- default() - legacy look (old hardcoded 14/16/18pt fonts).
- tissue() - dark background, bigger scatter dots, for spatial/tissue plots.

A custom style file can be generated using the interactive spacec_style_configurator notebook (available on GitHub, see [22]) or manually by adjusting the YAML style files in the repository.

7. SPACEc was tested against the NVIDIA CUDA and Apple Metal Performance Shaders (MPS) backends. AMD ROCm support was not tested.

8. Separating these segments ensures that downstream spatial analyses, particularly nearest-neighbor-graph-based methods, are performed within individual tissue regions. This prevents creating artificial spatial relationships between physically disconnected tissue segments.

9. Image formats: SPACEc accepts TIFF images with the extensions .tif, .tiff and .qptiff. The raw output from a PhenoCycler experiment is a QPTIFF file. Although the file format can be the same between imaging techniques, their channel organization and metadata structure might be different. SPACEc supports the following options to read images from TIFF files:

- CODEX (cycles, y, x, channel)
- Multichannel (channel, y, x)
- Channels (directory with single TIFF files per channel)

1. 10. Thresholds can be image- and tissue-specific and should be documented for reproducibility. Since these thresholds are only used for initial tissue detection, precise segmentation is not required. More permissive thresholds that include surrounding background are acceptable and do not impact subsequent processing steps significantly. Common issues at this step include:

2. Tissue pieces look cropped due to incomplete detection or are not detected at all. Solution: Adjust the threshold. Often setting the upper threshold lower than the calculated optimum can help to detect more tissue. A difference of 0.01 between both cutoffs often gives the best results. Detecting too much background is usually no issue but might slow down segmentation dependent on image size. Adjust the lower_cutoff and upper_cutoff parameters.

3. The extracted tissue is under-segmented. Solution: Adjust the thresholds (lower_cutoff, upper_cutoff) to detect the tissue correctly. If finding the correct threshold remains impossible, fall back to manual segmentation using QuPath or ImageJ.

11. A biologically coherent tissue section can be split into multiple segments after tissue extraction. To combine them, edit the tissueframe dataframe by assigning their labels to one label.

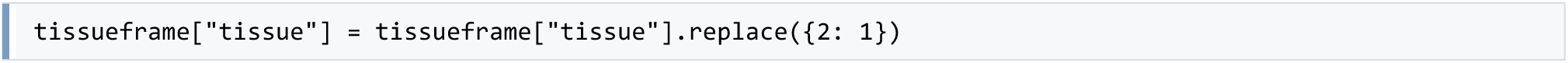

12. Alternatively, manually select and cut out tissue fragments from images using ImageJ or QuPath. This can be helpful if the automatic detection fails, produces unsatisfactory results, or tissue segmentation masks are already available.

13. Cell segmentation in SPACEc is performed on extracted TIFF files using either Cellpose 3 or 4 [30, 31]. For DeepCell Mesmer [36] support, see earlier SPACEc version v0.1.2. DeepCell Mesmer was depreciated in the current version of SPACEc and replaced by Cellpose 4 support.

14. By default, Cellpose 4 is only installed with cpsam / cpsam_v2 support. Cpdino requires additional dependencies. The segmentation models’ weights are downloaded the first time a new model is run and can exceed 1 GB. For further details on Cellpose models see the Cellpose-SAM publication [31].

15. Since segmentation can be computationally expensive, first tune parameters on a few representative images. Once these pass your visual inspection, commit to segmenting all images.

16. In this example, we combine CD45 and ß-Catenin to get a combined membrane stain that covers nearly all cell types in the tonsil. Note that cells with only DAPI or nuclear signal will still be detected in most cases. However, providing a reliable cell outline improves accuracy and becomes especially important for cells with irregular shapes. More modern models (Cellpose 4) are usually more forgiving and perform well on many combined markers. Generally, users should select as many markers as necessary to highlight all cell boundaries, while avoiding markers that also stain non-cellular tissue components or have a high background signal. Possible issues during segmentation include:

6. Segmentation runs too slow: For very large images, sp.tl.cell_segmentation() automatically switches to tiling once the image exceeds tiling_threshold (default 5000 px). Tune this with tile_size and tile_overlap, or downsample beforehand with resize_factor. Setting diameter explicitly (instead of None) also speeds up segmentation (Cellpose 3) by skipping auto-estimation.

7. GPU memory error: Lower batch_size, downsample using resize_factor.

8. Segmentation result is unsatisfactory: membrane boundaries differ in quality between cell types. Solution: sp.tl.cell_segmentation() takes the maximum of the membrane markers to determine membrane signal at that pixel. In case one of the markers in membrane_channel_list is much dimmer than the other(s), this can cause incorrect membrane boundaries. Check marker intensity distributions and normalize them:

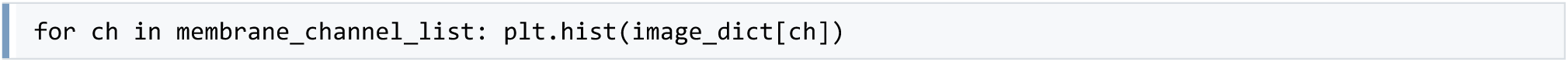

- Segmentation result is unsatisfactory: various issues. Solution: Repeat the prior segmentation step with different parameters. Possible modifications are a different segmentation algorithm, a different set of membrane markers, or simplifying to only nuclear segmentation.

17. Since accurate segmentation is crucial for all downstream analysis, carefully inspect the results of your segmentation using the sp.pl.show_masks() function. The following features are important to verify:

- Cell boundaries align with membrane markers.
- Cell boundaries contain a single, complete nucleus: nuclei are not split into multiple cells, and a single cell has a single nucleus. Make an exception to this if you expect multinucleated cells given your tissue.
- Cell boundaries should be precise both in densely and loosely packed areas of the tissue, for large and small cells, and for cells with different shapes.

18. In densely packed tissue, fluorescent signal can “bleed” from a cell into its direct neighbors, inflating their apparent marker intensities. Apply the sp.pp.compensate_cell_matrix() function. See Lee et al. [37] and Goltsev et al. [4] for details.

19. If large patches of the analyzed tissue appear necrotic, exclude them from analysis prior to segmentation.

20. It was previously shown that z-score normalization per image is most robust for subsequent cell type annotation [38]. List the columns to normalize using the markers argument: normalization will omit any non-marker columns (such as condition, x, y) for which normalization is meaningless.

21. Use the sp.pp.marker_score_thres() function to calculate two quantities per cell: Count (how many markers, given marker_list, a cell is positive for) and Score_sum (their summed score). A cell is positive for a marker if that marker’s score is at or above positive_thres, given their normalized expression. cut_off is used to indicate both the cells above the count threshold and above the score_sum threshold. In this way, both cells that express too many markers and cells that have extremely high expression for a few markers can be filtered out. flag_cut_off can be set to a more permissive threshold to mark cells that might be autofluorescent, and enable filtering after confirming downstream. sp.pp.marker_score_thres() returns thresholds, fig, with thresholds a {“count_cut_off”, “score_sum_cut_off”, “count_flag_cut_off”, “score_sum_flag_cut_off“} dictionary. The dashed lines on the plots are for comparing those quantiles against the actual distribution shape. If a region’s distribution looks bimodal or otherwise odd, re-run with a different cut_off/flag_cut_off.

22. AnnData (.h5ad) is the standard format for single-cell downstream analysis. It separates expression data (X), observation-level metadata (obs) and feature-level metadata (var), and provides compatibility with Scanpy, Squidpy, and a growing ecosystem of other single-cell analysis packages.

23. The following morphological properties are calculated per cell. circularity: how close the cell’s shape is to a perfect circle (4π·area/perimeter²). High values indicate round cells, low values indicate elongated or irregular shapes. axis_ratio: the ratio of the shorter to longer axis of the best-fit ellipse. Values close to 1 indicate round cells, low values elongated, but not irregular, cells. extent: the fraction of the cell’s bounding box filled by the cell (area / bounding-box area). High values indicate cells that fill out their bounding box, close to squares. Low values indicate shapes that sit diagonally or irregularly within its bounding box. solidity: the fraction of the convex hull actually filled by the cell (area / convex-hull area). Low values indicate a concave or fragmented shape. n_contacts: the number of neighboring cells this cell touches directly. Diagonal contact is excluded.

24. SPACEc provides Louvain and Leiden clustering through Scanpy [17, 39] or rapids-singlecell [35], as well as FlowSOM clustering [40]. All algorithms are wrapped in a single function, sp.tl.clustering(), so users can switch algorithms by changing one keyword (see also Notes 25 and 26). The clustering keyword selects the algorithm. The default is leiden, and the alternatives are louvain, flowSOM and leiden_gpu. leiden_gpu requires rapids-singlecell and an NVIDIA GPU. For very large datasets, use leiden_gpu, or flowSOM if no GPU is available. For second or later rounds of clustering, set reclustering=True to skip recomputing the neighborhood graph and save computation time. Set it to False in the following cases:

- The first time you call sp.tl.clustering.
- When you pass a different marker_list than in the original computation.
- When you inspect a sparse subset of clusters.

resolution controls cluster granularity for Leiden and Louvain (higher values give more, finer clusters). FlowSOM ignores both reclustering and resolution. Its granularity is set by fs_xdim and fs_ydim instead, and the maximum number of clusters is fs_xdim × fs_ydim (default 10 × 10, i.e., up to 100). fs_rlen sets the number of training epochs (default 10). It does not change the number of clusters but affects map quality and convergence: higher values fit better but run slower. Finally, key_added names the column in the AnnData object that stores the cluster labels. If it is not set, it defaults to <algorithm>_<resolution>. Set it yourself (e.g., Date_Algorithm_Resolution_Initials) so you can trace each column back to the run that created it.

25. If the resolution parameter does not work when Louvain is used for clustering, set function parameter flavor=“legacy” or use Leiden clustering instead (the recommended default).

26. If clustering results are not exactly reproducible, set a seed if not yet done, and repeat the analysis in the same virtual environment and on the same machine:

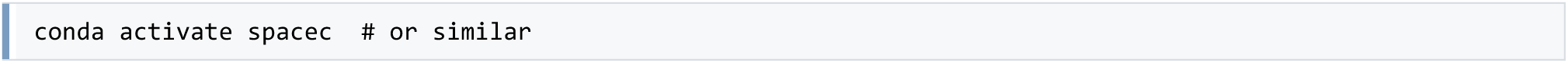

27. Unlike single-cell RNA sequencing (scRNA-seq) data, spatial-proteomics data generally do not form clearly separated clusters in UMAP space. Therefore, use the UMAP primarily to assess overlap among comparable regions and detect possible region-associated batch effects, rather than expect distinct cluster boundaries.

28. Depending on the input features, sp.pl.extended_dotplot() can create a very wide plot that is hard to read in a notebook. Save the plot and inspect in an external viewer, remove parts of the panel by passing empty lists (e.g. extra_markers=[]), or reshape the spatial scatterplot (spatial_width_inches):

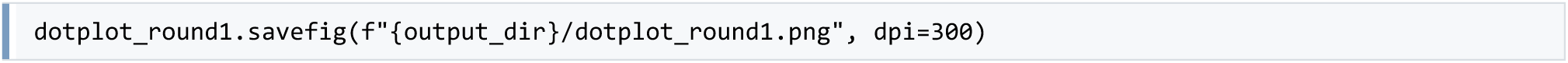

29. This inspection is especially useful to verify whether unusual marker expression in a cluster of interest is due to non-specific staining, spatial spillover, or real signal. We recommend plotting a maximum of five markers. The user can switch marker combinations freely, depending on their hypothesis of cluster identity.

30. Select images that help reveal signals or artifacts that may bias clustering. Preloading images once makes subsequent sp.pl.patch_QC() calls faster, but the number of images that can be loaded depends on the system’s available RAM. Estimate each uncompressed image’s memory requirement as

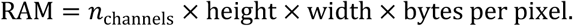

The on-disk file size may be much smaller if the image is compressed. For example, a 3000×3000-pixel, 60-channel, 8-bit TMA core requires about 0.5 GB, whereas a 9000×9000-pixel, 96-channel, 16-bit WSI tile requires about 16 GB. Keep the total estimated footprint comfortably below the available RAM to leave sufficient memory for the OS and other processes. When iterating sp.pl.patch_QC() over multiple clusters and files, we recommend saving the figures it produces to file and inspecting them using a file manager.

31. sp.tl.suggest_annotation() z-scores each marker across clusters and scores each candidate cell type using the mean z-score of its markers; it proposes “Unknown” when the best score is insufficient and “Mixed” when the two highest scores are too similar. Manual mode displays a marker z-score bar plot for each cluster and allows you to accept the proposal, enter a different label, assign “Unknown”, or inspect the cluster with sp.pl.patch_QC() when masks and images are provided. Run manual mode directly in a live notebook cell because it waits for text input; quit with q or quit and resume later by passing the saved partial result as resume_dict. For example: sp.tl.suggest_annotation(adata, “leiden_1_subcluster”, marker_dict, mode=“manual”, masks=masks, images=images). Clusters omitted from the annotation dictionary retain their current labels because sp.tl.annotate_clusters() uses missing=“keep” by default, so later annotation rounds need only include changed labels.

32. If annotations are passed through sp.tl.annotate_clusters(), SPACEc records all clustering steps for later reproducibility and illustrates the clustering history as a tree. The tree is directly saved into the AnnData object.

33. If the Jupyter notebook kernel crashes during a long analysis run, split the analysis into multiple notebooks. Especially on hardware constrained systems, a single notebook can pile up in RAM quickly and cause a kernel crash.

34. Parallelization is especially efficient if the pipeline is running over many small to medium sized regions. Note that a GPU is optional and SPACEc can run fully on CPU. However, access to a GPU accelerates deep-learning steps such as cell segmentation or STELLAR training, whereas CPU processing is slower.

35. SPACEc expects an input dataframe to have all marker columns with intensity measurements at the beginning of the dataframe and all metadata or additional columns at the end.

36. Unwanted columns can be removed at any time, but removing them early on frees system resources.

37. Dataframes are often manually annotated with abbreviations or lab specific sample labels. Usually, it is worth cleaning and harmonizing the metadata before starting the analysis to get cleaner and easier to understand code, plots and documentation.

38. Especially in large datasets acquired over an extended period, markers may be absent from some samples or included under different names for various reasons, including material and antibody availability, experimental error, slight changes in panel design, and communication between operators. We strongly advise users to check for this before starting any analysis. Markers that are not present or functional in each sample should not be used for cell type annotation, as they can alter annotations between donors and introduce batch effects that affect later results.

39. For a new dataset, these kinds of tests should always be combined with manual inspections of the actual images.

40. We recommend using this plot as a quality control. Since the plot shows cumulative expression profiles it is not a proof that every cell is correctly annotated per group. Additional visualization and quality control might be necessary and should be conducted during cell type assignment.

41. Interpret results as follows: High positive correlation suggests related subtypes (e.g., CD4+ and CD8+ T cells). High correlation between unrelated types may indicate clustering errors or poor marker separation. Negative correlation indicates distinct lineages.

42. Use mean expression profiles rather than medians to retain information from sparsely expressed markers, noting that this analysis captures average expression only and does not reflect within-type heterogeneity.

43. STELLAR annotates cell types in spatially resolved single-cell datasets, such as CODEX multiplexed fluorescence imaging or multiplexed RNA imaging (e.g., MERFISH), using a labeled reference dataset. It combines each cell’s molecular profile with its local spatial neighborhood. Cells are either assigned to cell types present in the reference or grouped into novel cell types or states, which the model detects by generating pseudo-labels for cells with distinct properties. This automates and greatly speeds up cell typing, which is often a bottleneck in spatial analysis [27]. Accurate results still depend on a high-quality labeled reference, and the predicted annotations need to be validated.

44. For runtime estimation and memory consumption, see the SPACEc publication supplementary information [22]. In this chapter, the number of epochs was reduced for faster runs at acceptable accuracy. More epochs can improve prediction quality but increase runtime. In case of OutOfMemoryErrors due to limited GPU VRAM, add device=“cpu” to sp.tl.adata_stellar(). This will increase runtime but prevent the error. In addition, the keyword parameters chunk_size and max_memory_usage can be lowered to constrain memory consumption even further.

45. Published labels are usually not available and annotation correctness should be assessed against a manually annotated sample. Although it is tempting to provide as many training regions as possible to STELLAR, users should hold back some regions for validation before committing to a larger run. Users might also want to subcluster predicted labels if mixing or incorrect labeling is detected. Note, all annotations should be validated as carefully as manual annotations.

46. Annotation confusion is especially problematic for rare cell types. Here, we observe that the pipeline had specifically issues with telling natural killer (NK) cells and CD57+ enterocytes apart. Both of these cell types are rare (below 1%) and have overlap in marker expression. Additionally, rare cells cannot benefit from a rich spatial context that distinguishes them from similar cells reliably.

47. Before committing to any analysis, users should precisely define their research question and assess which spatial analysis fits their needs. It is often helpful to analyze spatial context from different angles with different analysis. SPACEc’s analysis capabilities are extensive but not exhaustive. Users should consider combining SPACEc with further tools as needed.

48. The catplot function allows plotting both centroids or masks if available (see Figure 5B). Since the intestine example only contains centroids, cells are plotted as dots.

49. Cellular Neighborhoods (CNs) are spatial tissue regions defined by characteristic local composition and density of cell types, identified by clustering each cell with its nearest neighbors [32]. CNs represent functional tissue compartments whose identity can persist despite changes in individual constituent cells. Their organization, functional states, and communication coordinate antitumor immunity.

50. For every cell, the *k* nearest neighbors of a cell (including itself) are found by measuring centroid distance from the cell. The cell types of these neighbors define the local context of the cell. Set a larger *k* if more distant cells should be considered in defining the neighborhoods. *n* is set by the user. When choosing *n*, test clustering over a wide range and use the elbow plot for orientation (see Note 51).

51. In the elbow plot, the x-axis represents the number of neighborhoods (from 2 up to the maximum n_neighborhoods set) and the y-axis represents the distortion (the sum of squared distances), with values multiplied by 10^7. To determine the optimal *n*, identify the “elbow“: the point where the curve stops dropping steeply and starts to flatten. Do not simply pick the lowest point, as more neighborhoods always fit the data better regardless of biological significance.

52. It is often better to overcluster (pick more neighborhoods than the elbow suggests) and merge similar clusters later (e.g., using sp.pl.cn_exp_heatmap()). Each neighborhood should have an interpretable cell-type makeup and a distinct tissue location.

53. Since multiple dependency changes occurred since first introduction of the algorithm, SPACEc cannot reproduce the labels exactly, since the original paper used an older version of the algorithm. The older dependencies are incompatible with SPACEc.

54. Here we use the published names. For a new analysis, users have to decide on biologically plausible names based on the heatmap and using sp.pl.catplot() with the color argument set to your neighborhood column name.

55. Color palettes can be generated automatically or be provided as a dictionary.

56. Communities are the next bigger organization unit. Consider a research institute. Neighborhoods are the groups of people usually spending time together (e.g. one lab). If a neighborhood is like a lab, communities can be seen as the department where multiple labs (neighborhoods) work together on one topic (e.g. immunology).

57. A window is one cell plus its nearest neighbors, 75 cells in total (k=75). Windows never cross sections (unique_region=’unique_region’). Coordinates are in µm (X=’x_um’, Y=’y_um’). Each window is assigned one combination: the fewest neighborhoods that together hold >85% of its cells (threshold=0.85). per_keep_thres=0.85 affects only the plot. It draws a dashed line marking how many combinations cover 85% of windows. It does not filter combinations. The map combines the neighborhood labels in the ‘Neighborhood’ column. The palette includes only the neighborhoods present in each segment.

58. The neighborhood map highlights the combinatorial hierarchy between the different combinations of neighborhood interfaces [41]. Each window summarizes the local environment of a cell that can either be a single neighborhood or combination. These combinations become nodes in a graph, and relation is highlighted by edges. After drawing the map users can inspect frequencies highlighted by circle size.

59. Delaunay triangulation is used to identify direct neighbors (links ≤20 µm) and the mean distance from each cell of type A to its type-B neighbors is calculated. To create the null model (expected distances), keep cell positions fixed and shuffle cell-type labels within each region 1000 times, calculating the mean A→B distance for each shuffle.

60. Perform a Mann–Whitney *U* test to determine the *p*-value and calculate

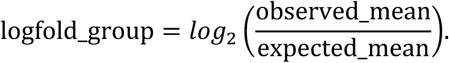

A negative logfold_group suggests attraction or interaction, whereas a positive value suggests avoidance. Evaluate both the *p*-value and the magnitude of the fold change when assessing significance.

61. Remove any cell types that comprise less than 1% of the total cell population to avoid unreliable distance estimates based on too few cells.

62. Exclude self-pairs (A→A) and retain only pairs that are measurable in both segments and meet both criteria in at least one segment:

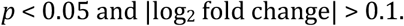

Use the resulting log2 ratios to identify shared or segment-specific interactions. Negative values indicate that cells are closer than expected by chance.

63. Inspect line thickness to determine the magnitude of the difference in log2 fold change between the small intestine and colon. Use line color to identify the segment in which a cell pair is relatively closer. Because color represents a relative comparison between segments, consult dist_table_filt to determine whether cells are closer than expected by chance overall.

64. Subset the data to the small intestine and skip any sections containing fewer than 10 Paneth cells. Cluster the Paneth cells into patches and use a concave hull to define the boundary of each patch.

65. Assign all non-Paneth cells to the smallest concentric ring (10, 20, 40, or 60 µm) based on their distance from the patch outline. Ensure that coordinates are specified in µm by setting original_unit_scale=1, and convert the hull threshold using px_length. Results are stored in adata_si.uns[’ppa_paneth’]; delete or rename this key before re-running the analysis to prevent duplicate results from being appended.

66. Create four distance rings representing the bands 0–10, 10–20, 20–40, and 40–60 µm. Set distance_mode=’between’ so that each ring includes only cells within its specific distance band and not cumulative distance from 0. Identify cell types concentrated near Paneth patches by looking for proportions that decrease across the outer rings. Note that this plot represents relative cell-type composition, not absolute enrichment.

67. The background frequencies are reordered to match the rows of ring_freq. The pseudocount prevents undefined values when a cell type is absent. Positive values indicate enrichment; negative values indicate depletion.

68. The analysis done here for cell types and neighborhoods can also be done for communities or tissue regions.

69. On first use, sp.tl.tm_viewer_catplot() downloads TissUUmaps plugins, which requires an internet connection. The viewer opens in a separate window. With open_viewer=False, only the CSV files are written and can be opened later. Every column listed in keep_list can be selected for coloring in the viewer.

